# Genetic Variability, Drought Tolerance and Yield Stability of Tef [*Eragrostis tef* (Zucc.) Trotter] Genotypes Under Contrasting Moisture Conditions

**DOI:** 10.64898/2026.12.09.772546

**Authors:** Beakal Tadesse Girma, Amsalu Gobena Roro, Kebebew Assefa Abebe, Tesfahun Alemu Setotaw, Goshime Muluneh Mekasha, Zerihun Tadele, Jill Margaret Farrant

## Abstract

**Context:** Terminal drought increasingly limits the productivity of tef [*Eragrostis tef* (Zucc.) Trotter] in the semi-arid Rift Valley of Ethiopia, yet the genetic variability, drought tolerance and stability of diverse tef germplasm under managed water deficit remain poorly characterised.

**Objective:** To quantify genetic variability for phenological and agronomic traits and to identify drought-tolerant, high-yielding and stable tef genotypes under contrasting moisture regimes.

**Methods:** Sixty tef genotypes (landraces, released varieties and improved lines) were evaluated in an alpha-lattice design with two replications under well-watered (WW) and water-deficit (WD; irrigation withheld from heading to maturity) conditions at Hawassa and Koka, Ethiopia. Variance components, broad-sense heritability (H²) and genetic advance were estimated. Genotypes were ranked with six drought tolerance indices, while stability across the four environments (two moisture regimes and two sites) was assessed with the AMMI stability value (ASV), the genotype selection index (GSI), WAASB/WAASBY and the multi-trait stability index (MTSI).

**Results:** Water deficit reduced grain yield (GY) by 47% at Hawassa and 52% at Koka and shortened maturity by 7.7 and 12.5 days, respectively. Genotypes differed significantly for most agronomic traits. Under WD, plant hight (PH), panicle length (PL), number of primary branch (PBP) and number of spikelet per main panicle (SP) combined high H² (60-96%) with high genetic advance as a percentage of the mean (14 to 88%), whereas number of tillers had low H²; PH and PL, however, was only correlated with GY under WD. Genotype × environment interaction accounted for 34% of the total GY variation, and genotype yields were uncorrelated between the two sites. Boni, Genete, DZ-01-146A and Mechare yielded above the trial mean under both moisture regimes at both sites. Genete, Mechare, DZ-01-146A and DZ-01-1825 combined high yield with stability (best GSI and WAASBY ranks), whereas Boni had the highest mean yield but low stability.

**Conclusions:** GY was highly heritable under water deficit and should be selected directly in water-deficit trials; PBP and SP, although highly heritable, are not surrogates for yield under drought. Because genotype × site interaction was strong, combining drought tolerance indices with BLUP-based and multi-trait stability indices discriminated genotypes better than any single criterion.

**Implications:** Genete, DZ-01-146A and Mechare, which combined drought tolerance, high yield and stability, are candidate parents for breeding tef for terminal-drought-prone environments, pending multi-year, multi-location validation.

**Highlights:**

- Water deficit after heading reduced tef grain yield by 47–52% at two sites.
- Plant height, panicle length, number of primary branch and number of spikelet per main panicle combined high heritability and genetic advance.
- Boni, Genete and DZ-01-146A were among the most drought-tolerant tef genotypes at both sites.
- Genete, Mechare, DZ-01-146A and DZ-01-1825 genotypes combined high grain yield with stability.
- Genotype yields were uncorrelated between sites, indicating site-specific adaptation

## 1. Introduction

Global warming has exacerbated the frequency and severity of droughts across much of Africa, and projections indicate that these conditions will continue to worsen (Dai, 2013). As such, developing crops with enhanced resilience to climate variability has become increasingly urgent. Tef (*Eragrostis tef*), a staple crop in the Horn of Africa, particularly in Ethiopia, is relatively tolerant to water deficit stress (Kamies et al., 2017; Pardo et al., 2020). Its tolerance to water deficit is considered greater than that of widely cultivated cereals such as wheat, rice and maize, and, together with its gluten-free and nutritious grain, makes tef a promising alternative crop (Girija et al., 2022; Spaenij-Dekking et al., 2005).

Tef is vital to Ethiopia’s economy and food security (Ferede et al., 2020). Beyond its nutritional value, tef straw is an important livestock feed, and the crop is a major source of income for smallholder farmers (Chanyalew et al., 2021; Saylor and Bradford, 2015). It also provides environmental benefits by controlling soil erosion (Russell et al., 1990). However, tef’s productivity is severely affected by moisture stress, with drought-induced yield losses ranging from 40% to 85% (Ferede et al., 2018; Shiferaw et al., 2012a). The effect of drought on grain yield is more pronounced during the flowering period than any other growth stages (Ferede et al., 2020). Water deficit at this stage disturbs the source-sink relationship by reducing photosynthetic assimilation and the translocation of assimilates to the developing grains (Mengistu, 2009). Drought during this period, commonly referred to as terminal drought, can therefore play a major role in determining the final grain yield of tef (Girma et al., 2026).

The low, variable, and unpredictable rainfall in the Rift Valley and northern semiarid regions of Ethiopia is a major contributor to the low productivity of tef (Chanyalew et al., 2021; Jones et al., 2025; Tadele et al., 2021). The predominance of rainfed production further exacerbates this challenge. Increasing water scarcity and temperature are intensifying drought conditions and reducing the land suitable for tef production (Yumbya et al., 2014), resulting in reductions in grain yield and biomass (Kebede et al., 2025). Given these circumstances, the development of drought-resilient tef varieties that retain high yield and stability is important. Such varieties reduce the cost of production, stabilize yield in drought-prone areas, and increase profit margins for farmers (Maazou et al., 2016). Considerable efforts have been made in tef improvement in past five to six decades, where 62 improved varieties have been released by the National Tef Improvement Program of Ethiopia (EAA, 2022; Kebede et al., 2025) , of which 15 were specifically released for drought-prone areas (Gemechu et al., 2021). However, the released varieties may not be sufficient to address the persistent challenges of low tef productivity under increasing drought stress.

Developing drought-tolerant varieties is inherently complex due to the polygenic nature of drought tolerance, which results in strong genotype × environment interaction and low heritability (Khan et al., 2013). To enhance the productivity and adaptability of a given crop in diverse environments, genetic diversity and knowledge of the magnitude of genetic variability are prerequisites (Alambo et al., 2022; Mofokeng et al., 2019). Genetic variability studies partition phenotypic variance into its genetic and environmental components, providing insights into the heritable portion of the traits (Rasheed et al., 2023). Such information helps breeders to estimate the expected genetic gain, infer the nature of gene action and design effective breeding strategies (Abraha, 2016; Mofokeng et al., 2019).

Identifying genotypes that yield well under both water-deficit (WD) and well-watered (WW) conditions is a central aim of breeding for drought-prone environments. Over the years, several stress indices have been developed to identify stress-tolerant genotypes, including stress susceptibility index (SSI) (Fischer and Maurer, 1978), mean productivity (MP) (Rosielle and Hamblin, 1981), yield stability index (YSI) (Bouslama and Schapaugh, 1984), geometric mean (GM) (Fernandez, 1992), and drought resistance index (DRI) (Lan, 1998). The combined use of multiple stress-tolerance indices has been shown to be more effective for identifying genotypes with both high yielding potential and drought tolerance (Fernandez, 1992; Schneider et al., 1997), as reliance on a single index may not adequately capture the complex responses of genotypes to drought stress.

In addition to drought tolerance, crop varieties need to be adapted to a range of environments, which makes the assessment of yield stability in multi-environment trials essential. Since the inception of stability analysis by Yates and Cochran (1938), many parametric and non-parametric stability statistics have been developed. Among these methods, the Additive Main Effects and Multiplicative Interaction (AMMI) model has become popular because it combines analysis of variance of the additive main effects with principal component analysis (singular value decomposition) of the genotype × environment interaction (GEI), treating both genotypes and environments as fixed factors (Zobel et al., 1988). This technique provides more information than earlier regression methods in multi-environment trials because it combines additive main effects and non-additive or multiplicative effects of GEI (Sa’diyah and Hadi, 2016)

Alternatively, genotypes and/or environments can be treated as random effects in linear mixed models (LMM), in which best linear unbiased prediction (BLUP) increases the accuracy of predicting genotype performance. In 2019, Olivoto et al. introduced the Weighted Average of Absolute Scores (WAASB), which considers all interaction principal component axes (IPCAs), with smaller WAASB values indicating greater stability. In contrast, AMMI typically uses only a few IPCAs, which may bias the interpretation because part of the GEI pattern is captured by the remaining IPCAs (Olivoto et al., 2019a). The WAASB method decomposes the matrix of BLUPs of the GEI effects obtained from an LMM, and the WAASBY index is then used to identify genotypes that combine high yield and stability.

In addition, the GGE biplot approach analyses the genotype main effect and GEI together (G + GE), rather than separating them as in the AMMI model, thereby simultaneously accounting for genotype performance and GEI (Yan and Tinker, 2006). It facilitates the visualization of GEI through the “which-won-where” pattern and helps illustrate the relationships among genotypes and environments (Yan, 2002). Although yield is an important criterion for genotype selection, consideration of additional agronomic and adaptive traits is necessary to identify genotypes with desirable complementary characteristics and traits associated with yield (Yan and Frégeau-Reid, 2018). More robust biplot approaches that incorporate multiple traits, including yield and other desirable characteristics, have therefore been developed to evaluate the overall performance of genotypes and facilitate more effective selection. Accordingly, the current study employs the multi-trait stability index (MTSI) to identify stable, high-yielding genotypes with desirable additional traits. In addition, drought tolerance indices are used to identify genotypes that perform well under both moisture regimes. Both fixed-effect (AMMI) and mixed-effect (WAASB) models are employed to assess genotype stability across environments.

A wide range of variability in yield and agronomic traits has been observed in tef (Assefa et al., 2011; Ayalneh et al., 2012; Bogale, 2019; Tadesse, 1993). In addition to phenotypic variation, substantial molecular diversity has also been reported (Assefa et al., 2024; Ereful et al., 2022; Fikre et al., 2018). Genetic variability has also been reported under moisture stress and soil acidity (Abraha, 2016; Alemu et al., 2024b; Merga et al., 2019). However, studies specifically investigating genetic variability for drought tolerance in tef remain limited. Moreover, the available studies have often been constrained by challenges in controlling water availability under rainfed field conditions, while some have relied on controlled irrigation treatments (Abraha et al., 2017; Ferede et al., 2020) or have been conducted exclusively under controlled conditions (Admas and Belay, 2011; Ferede et al., 2018). These limitations highlight the need for systematic evaluation of diverse tef genotypes under well-managed water-deficit conditions across representative drought-prone environments.

Several studies have sought to identify drought-tolerant and high-yielding tef lines as well as those with other desirable agronomic traits under moisture scarcity (Admas and Belay, 2011; Degu et al., 2008; Ferede et al., 2020, 2018). However, most of these studies have not comprehensively integrated key drought-tolerance indices, estimates of genetic variability, and multi-trait selection, and have largely focused on agronomic performance. Furthermore, regular assessment of genetic variability and yield stability using genotypes sourced from breeding programs and germplasm collections is important for monitoring breeding progress, evaluating the effectiveness of newly introduced genetic materials, and identifying drought-tolerant and widely adapted varieties.

Hence, the present study evaluated a diverse panel of tef genotypes representing landraces, older and recently released varieties, and improved genotypes developed through different breeding approaches. The genotypes were sourced from the National Tef Improvement Program at the Ethiopian Institute of Agricultural Research (EIAR) and the University of Bern. Specifically, the objectives were to (i) quantify the genetic variability, heritability and expected genetic advance of phenological and agronomic traits under WW and WD conditions; (ii) identify drought-tolerant genotypes using drought tolerance indices; and (iii) identify high-yielding and stable genotypes across the four across two sites under two moisture conditions using AMMI-based, BLUP-based (WAASB/WAASBY) and multi-trait (MTSI) stability indices.

## 2. Materials and methods

The study was conducted at two sites in Ethiopia, selected according to the classification of drought-screening areas in Ethiopia (Yizengaw and Verheye, 1994).

### 2.1. Description of the study areas

Both sites, Hawassa and Koka, are characterized by relatively low rainfall. Sowing was carried out in early September (September 9, 2022, at Hawassa and September 7, 2022, at Koka) so that the flowering period coincides with the end of the rainy season, thereby minimizing the confounding effects of rainfall on the water-deficit treatment. Supplemental irrigation was applied using furrow irrigation during periods of little or no rainfall, allowing the controlled moisture management required for drought screening (Ribaut et al., 2009).

This classification, proposed by Yizengaw and Verheye (1994), considers the length of the growing period, moisture regime, temperature, altitude, and other climatic and edaphic properties (Takele et al., 2001).

According to this classification, Koka is considered suitable for evaluating terminal moisture stress. Koka is located at 8° 26’ N latitude and 39° 1’ E longitude (Figure 1), at an elevation of 1604 m above sea level, and has clay soil. Weather data for the experimental period were obtained from the nearest weather station in Zeway. The mean daily maximum and minimum temperature during the study were 27.6°C and 13.8°C, respectively while the total rainfall during the same period was 130.4 mm (Figure S1A). Although weather data were obtained from the nearest weather station, the plants were supplemented with irrigation when necessary, and no rainfall occurred after drought stress was imposed. These observations were complemented by satellite-derived meteorological data obtained from NASA POWER, which has a spatial resolution of 0.5° latitude × 0.625° longitude (Figure S2).

Hawassa was chosen as the second site because its moisture regime and temperature fall within the range suitable for tef (Yumbya et al., 2014). Hawassa is located at 7° 03’ N latitude and 38° 30’ E longitude (Figure 1), at an elevation of 1650 m above sea level, and is characterized by well-drained sandy loam soil (Asfaw and Blair, 2014). The mean daily maximum and minimum temperatures during the experimental period were 27.6°C and 13.7°C, respectively. Total rainfall at Hawassa during the experimental period was 143.6 mm (Figure S1B).

**Figure 1.**
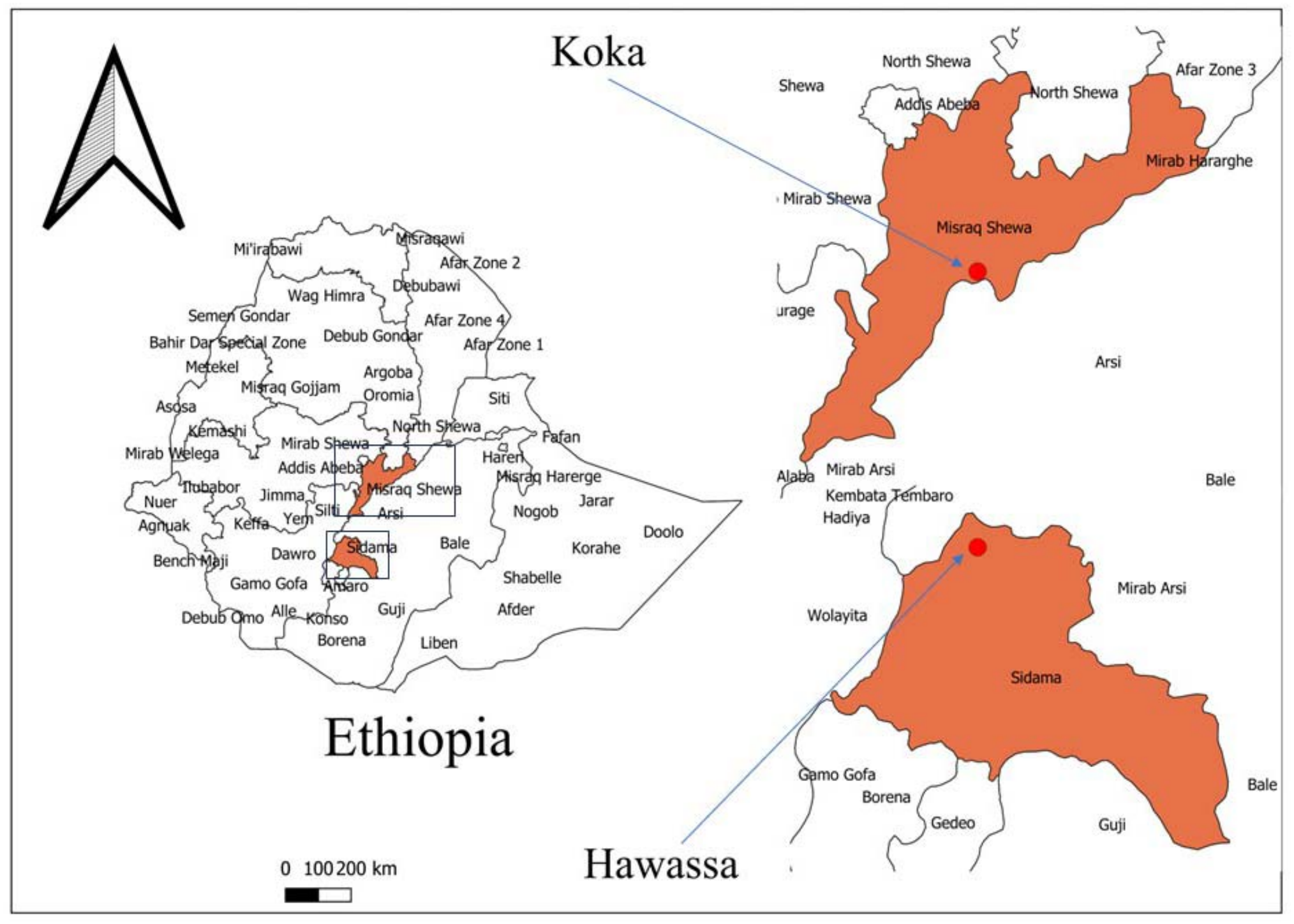
Map of Ethiopia (left) and the two regions as well as specific locations (right) where field experiments were conducted.

To determine the chemical properties of the soils at the experimental sites before the experiment, nine soil samples were collected from the edges and center of each field at a depth of 0–30 cm. The samples were then composited to obtain three samples per site. Soil analysis was conducted following the procedures described by Tegegn (2019), and the results are presented in Table S1.

### 2.2. Plant materials

A total of 60 genotypes obtained from the National Tef Improvement Program of the Ethiopian Institute of Agricultural Research and the University of Bern in Switzerland were used for this study (Table S2).

### 2.3. Experimental design and management

Sixty tef genotypes were evaluated in an alpha-lattice design with two replications, each comprising six incomplete blocks of ten plots, under both well-watered (WW) and water-deficit (WD) conditions. The WW and WD trials were established as separate, adjacent experiments at each site, with a distance of 2 m between them to avoid the spillover effect. Both trials received supplemental irrigation until heading, with irrigation applied to saturate the soil. Thereafter, irrigation was withheld from the WD trial until maturity, whereas the WW trial continued to receive regular irrigation.

Seeds of each tef genotype were continuously drilled in three rows, each 1 m long and spaced 20 cm apart, giving a plot area of 0.6 m². This relatively small plot size was used to accommodate the large number of genotypes and minimize plot variability associated with longer blocks. The seeding rate was 15 kg ha⁻¹ (0.9 g plot⁻¹). Land preparation, fertilizer application and all other cultural practices followed the recommendations for tef production (Fikre et al., 2020).

### 2.4. Data collection

Nine quantitative traits were recorded, comprising two phenological traits and seven agronomic traits. All traits were measured following the procedures described in Chanyalew et al. (2021).

#### Phenological data

Days to heading (DH) and days to maturity (DM) were recorded on plot bases when 80% of the plants have reached the desired level as described in Table S3.

#### Agronomic data

##### Traits measured in individual plants

For each trait, data were recorded at crop maturity from six randomly selected plants and averaged per plot. The traits, namely the number of total tillers (TT), number of effective tillers (ET), plant height (PH), panicle length (PL), number of spikelets per main panicle (SP) and number of primary branches per main panicle (PBP), were measured as described in Table S4.

##### Traits measured on a plot basis

Grain yield per plot was determined by measuring the total grain weight (g) from each plot after harvesting and threshing. The values were adjusted to 12.5% moisture content and then converted to grain yield in t ha ¹ (GY).

### 2.5. Data analysis

#### Analysis of variance (ANOVA)

To determine the presence of variability in the traits measured, mixed ANOVA was performed using R version

4.3.3 using lme4 and lmerTest using maximum restricted likehoood method (R Core Team, 2024). Model parameters were estimated using the restricted maximum likelihood (REML) method. Prior to ANOVA the homogeneity of variance was tested using Levene’s test (Levene, 1960). Before combining data across locations and moisture regimes, genetic correlations between environments were estimated with META-R (Alvarado et al., 2016). The correlations among the four environments (i.e. two sites and two moisture regimes) were generally weak and statistically non-significant. For example, the correlation coefficients for GY ranged from −0.11 to 0.40 (Table S5), indicating strong genotype × environment interaction (Alvarado et al., 2020). Variance components were therefore estimated separately for each of the four environments, whereas genotype × environment interaction was analyzed with a combined AMMI analysis and the stability models described below.

The linear mixed model for the combined ANOVA of an alpha-lattice design (Regazzi et al., 1990) :

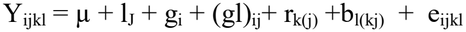

Where: Y_ijkl_= the value of the observed trait for i^h^ genotype in j^th^ environment, k^th^ replication, and l^th^ block within k^th^ replication; e_i_= fixed effect of the j^th^ environment, g_i_ = fixed effect of the i^th^ genotype (treated as random to estimate variance components and as fixed to obtain genotype means), (gl)_ij_ = fixed effect of i^th^ genotype by j^th^ environment, r_j_= random effect of k^th^ replication within i^th^ environment; b_jk_= random effect of l^th^ incomplete block within k^th^ replication; e^ijk^= experimental error in j^th^ environment, in i^th^ genotype in l^th^ incomplete block within the k^th^ complete replication.

The linear model for an alpha-lattice design in a single environment (Silva et al., 1999) :

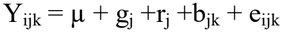

Where: Y_ijk_= the value of the observed trait for the i^th^ genotype in k^th^ block within j^th^ replication; g_i_ = fixed effect of the i^th^ genotype (treated as random to estimate variance components and as fixed to obtain genotype means); r_j_= fixed effect of j^th^ replication; b_jk_= random effect of k^th^ incomplete block within j^th^ replication; e^ijk^= experimental error in i^th^ genotype in k^th^ incomplete block within the j^th^ complete replication.

The analysis of variance (ANOVA) for alpha lattice design (Patterson and Williams, 1976) and expected mean squares were calculated according to Table S5 using R4.3.3 (Regazzi et al., 1990; Silva et al., 1999).

#### Estimation of variance components

Variance components were estimated according to Burton and DeVane (1953) and Johnson et al. (1955). Genotypic coefficients of variation (GCV), phenotypic coefficients of variation (PCV), broad-sense heritability (H²), genetic advance (GA) and genetic advance as a percentage of the mean (GAM) were calculated as shown in Table 1 and 2 based on Table S6 and S7. GCV and PCV were classified as low (<10%), moderate (10–20%) or high (>20%) (Sivasubramanian and Madhavamenon, 1973) , H² as low (<0.30), moderate (0.30–0.60) or high (>0.60), and GAM as low (<10%), moderate (10–20%) or high (>20%) (Johnson et al., 1955)

**Table 1.** Combined variance component estimates.

| Parameter | Symbol | Formula* |
|---|---|---|
| Genotypic variance | σ<sup>2</sup>G | $\frac{\mathrm{MSG}-\mathrm{MSe}}{\mathrm{R}*\mathrm{E}}$ |
| Phenotypic variance | σ<sup>2</sup>P | σ<sup>2</sup>G + $\frac{σ^2GE}{E}$ + $\frac{σ^2E}{R*E}$ |
| Genotype by Environment Variance | σ<sup>2</sup>GE | $\frac{\mathrm{MSGE}-\mathrm{MSe}}{\mathrm{R}}$ |
| Genotypic coefficient of variation | GCV | $\frac{\sqrt{\mathrm{σ2G}}}{\overline{X}}$ *100 |
| Phenotypic coefficient of variance | PCV | $\frac{\sqrt{\mathrm{σ2P}}}{\overline{X}}$ *100 |
| Heritability (Broad sense) | H<sup>2</sup> | $\frac{\mathrm{σ2G}}{\mathrm{σ2G}+\frac{\mathrm{σ2GE}}{E}+\frac{\mathrm{σ2E}}{R*E}}*100$ |
| Genetic Advance | GA | *K* \*√σ<sup>2</sup>P\* H2/100 |
| Genetic Advance as a percentage of Mean | GAM | $\frac{GA}{\overline{X}}*100$ |

\*MSG = Mean square of genotype, MSe = Mean square of error, MSGE = Mean square of genotype by environment interaction, R = number of replications, E= number of environments $\bar{X}$= mean of a treat, σ<sup>2</sup>e = MSe, i = Intensity of selection at 5% (2.06)

**Table 2.** Single environment variance component estimates.

| Parameter | Symbol | Formula* |
|---|---|---|
| Genotypic variance | σ<sup>2</sup>G | $\frac{\mathrm{MSG}-\mathrm{MSe}}{\mathrm{R}}$ |
| Phenotypic variance | σ<sup>2</sup>P | σ<sup>2</sup>G + $\frac{\sigma^{2}e}{R}$ |
| Incomplete Block Variance | σ<sup>2</sup>B | $\frac{\mathrm{MSB}-\mathrm{MSe}}{K}$ |
| Genotypic coefficient of variance | GCV | $\frac{\sqrt{\sigma 2\mathrm{G}}}{\overline{X}}$ *100 |
| Phenotypic coefficient of variance | PCV | $\frac{\sqrt{\sigma 2\mathrm{P}}}{\overline{X}}$ *100 |
| Heritability (Broad sense) | H<sup>2</sup> | $\frac{\sigma 2\mathrm{G}}{\sigma 2\mathrm{P}} * 100$ |
| Genetic Advance | GA | *i* \*√σ<sup>2</sup>P\* H2/100 |
| Genetic Advance as a percentage of Mean | GAM | $\frac{GA}{\overline{X}} * 100$ |

\*MSG = Mean square of genotype, MSe = Mean square of error, R = number of replications, $\bar{X}$= mean of a treat, σ<sup>2</sup>e = MSe, i = Intensity of selection at 5% (2.06), K: number of incomplete blocks

#### Principal component and cluster analyses

Principal component analysis (PCA) was used to assess the contribution of individual traits to the total variation, and cluster analysis to group genotypes by similarity. For both the cluster and PCA, the genotype means of the traits were standardised to zero mean and unit variance to avoid bias due to differences in measurement units. For cluster analysis, genotypes were grouped separately at each location on the basis of GY under WW and WD conditions and the six drought tolerance indices, using hierarchical clustering with Euclidean distance and complete linkage; the number of clusters was determined from the total within-cluster sum of squares (elbow method). In addition, variable correlation plots based on the first two PCs were used to identify the traits contributing most to the variation.

#### Estimation of stress tolerance indices

Six drought tolerance indices were calculated from the genotype mean yields under WW and WD conditions (Table 3). Genotypes were then ranked for each index to assess their relative tolerance to drought. The 60 genotypes were ordered based on each index, either in ascending or descending order, with the most tolerant genotype ranked first and the least tolerant ranked last. The ranks were then summed across indices, and genotypes were re-ranked in ascending order of this rank sum (lower rank sum = greater tolerance). In addition, genotypes were classified into groups A–D according to whether their grain yield was above or below the trial mean under WW and WD conditions (Fernandez, 1992), and Spearman rank correlations among the indices were computed to identify redundant indices.

**Table 3.** Stress tolerance indices and their formulas.

| Parameter | Acronym | Formula* | Reference | Description |
|---|---|---|---|---|
| Stress susceptibility index | SSI | $[\frac{1-\left(\frac{\text{YWD}}{\text{YWW}}\right)}{\text{SI}}]$ | Fischer and Maurer (1978) | Genotypes with low SSI values are less affected by drought, whereas those with high SSI are more susceptible. |
| Drought resistance index | DRI | $\frac{\text{YWD}\left(\frac{\text{YWD}}{\text{YWW}}\right)}{\text{x}_{\text{WD}}}$ | Lan (1998) | Genotypes with high DRI values are considered relatively tolerant than genotypes with low DRI |
| Geometric mean | GM | $\sqrt{\text{YWDxYWW}}$ | Fernandez (1992) | GM identifies high-yielding genotypes under both water-deficit (WD) and well-watered (WW) conditions. Genotypes with high GM values are considered to have good average performance across these two moisture conditions |
| Mean Productivity | MP | $\frac{\text{YWD}+\text{YWW}}{2}$ | Rosielle and Hamblin (1981) | MP index identifies high-yielding genotypes under both water-deficit and well-watered conditions. Like GM, genotypes with high MP values are regarded as having good average performance across the two moisture conditions. |
| Yield reduction percent | YRP | $\left(\frac{\text{YWW}-\text{YWD}}{\text{YWW}}\right)*100$ |  | YRP is used to compare the yield reduction between WW and WD conditions. Lower YRP values indicate the stability in the performance of specific genotypes across the two moisture conditions |
| Yield stability index | YSI | $\frac{\text{YWD}}{\text{YWW}}$ | Bouslama and Schapaugh (1984) | YSI is an indicator of the relative stability of a particular genotype between the two conditions. Genotypes with higher YSI values are considered relatively stable |

\* *X<sub>WD</sub>*and *X<sub>WW</sub>* are the mean grain yields of all genotypes under water-deficit and well-watered conditions; YWD and YWW are the grain yields of a given genotype under water-deficit and well-watered conditions, respectively; SI (stress intensity) = 1 − (X̄WD/X̄WW).
.

#### Estimation of Stability Indices

The AMMI stability value (ASV) of the 60 genotypes across the four moisture environments (Hawassa WW and WD, Koka WW and WD) was calculated as:

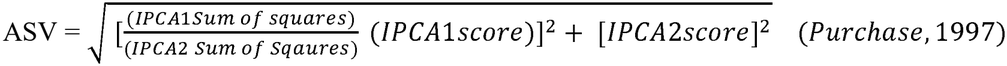

Where: IPCA1 and IPCA2 represent the interaction principal component axes 1 and 2, respectively, and their corresponding scores represent the genotype scores for the first and second interaction principal component axes.

The Genotype Selection Index (GSI) was calculated as the sum of the rank of the ASV and the rank of the average grain yield across the four environments, following Farshadfar (2008); lower GSI values indicate genotypes that combine high yield with stability. The resulting GSI values were visualized in a biplot.

In the AMMI model, when the proportion of the genotype × environment interaction (GEI) explained by IPCA1 is relatively low, interpretation of the ASV, which is based only on the first two interaction PCs, may be biased. The Weighted Average of Absolute Scores (WAASB) addresses this limitation by incorporating information from all significant interaction PCs derived through singular value decomposition (SVD) of the matrix of GEI effects predicted using best linear unbiased predictions (BLUPs). WAASB was calculated using the following formula, as described by Olivoto et al. (2019a):

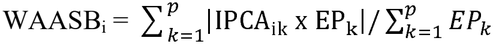

Where: IPCA_ik_: the score of the i^th^ genotype (or environment) in the k^th^ IPCA, and EP_k_: the amount of the variance explained by the k^th^ IPCA.

To identify genotypes combining high yield and stability, the WAASBY index was calculated as described by Olivoto et al. (2019a).

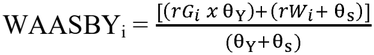

Where: WAASBY : the superiority index for the *i*^th^ genotype, which combines mean performance and stability; *rG* and *rW* are the rescaled values of GY and WAASB, respectively, for the *i*^th^ genotype; *G* and *W* : the GY and WAASB values, respectively, for the *i*^th^ genotype; and θ_Y_ and θ_S_ are the weights assigned to mean performance and stability, respectively. In this study, θ_Y_ and θ_S_ were set at 65% and 35%, respectively.

Moreover, the Multi-Trait Stability Index (MTSI) was used to identify genotypes with desirable performance and stability across multiple traits, using the following formula as described by Olivoto et al. (2019b)

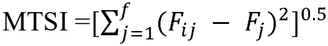

Where: F_ij_: score of the *i*th genotype for the *j*th factor; F_j_: score of the ideotype for the *j*th factor.

A combined AMMI analysis of variance of GY across the four environments was used to test the significance of the genotype, environment and GEI effects of the IPCAs (Gollob’s F-test; Gollob (1968)), and Pearson correlations between environments were computed from genotype means. The AMMI, WAASB/WAASBY and MTSI analyses were performed with the R package metan (Olivoto and Lúcio, 2020), with genotype and GEI effects treated as random and environments as fixed in the WAASB mixed model.

The GGE biplot was generated using GEA-R software to identify the “which-won-where” patterns among genotypes and to assess the relationships between genotypes and environments, defined by combinations of testing sites and moisture conditions (Frutos et al., 2014).

## 3. Results

### 3.1. The effect of drought on phenological and agronomic traits

The combined ANOVA revealed highly significant differences (P < 0.001) among genotypes, environments (comprising two moisture conditions and two testing sites), and their interactions for all traits, except for DM in the genotype × environment interaction (GEI) and SP among environments (Table S8). Furthermore, the combined AMMI ANOVA showed that the proportion of variation explained by the environments ranged from 22.30% to 97.09%, while that explained by genotypes ranged from 1.29% to 38.21%, and the GEI accounted for 1.61% to 39.48% of the total variation (Table S9). Overall, environmental effects accounted for the largest proportion of variation for most traits, whereas GEI contributed a greater proportion of variation for PBP and SP.

The GEI was further partitioned into interaction principal component axes (IPCAs) and residual components. IPCA1, IPCA2, and IPCA3 were highly significant (P < 0.001) for PL, PBP, SP, and GY, with the three IPCAs cumulatively explaining 100% of variation for these traits. In contrast, only IPCA1 and IPCA2 were significant (P < 0.001) for TT, ET, and PH, cumulatively explaining 82.66%, 87.97%, and 95.06% of the GEI variation, respectively.

The individual ANOVA revealed significant (P<0.01) differences among tef genotypes under both moisture conditions at both testing sites, except for ET under WD conditions at Hawassa (Table S10). Similarly at Koka, DM under WW conditions at Koka; and DH, DM, TT, and ET under WD conditions resulted in significant (P<0.01) difference among tef genotypes. However, the shift from WW to WD conditions resulted in reductions in most phenological and agronomic traits. On average, crop maturity was shortened by 8 days at Hawassa and 12 days at Koka, indicating that tef plants matured earlier under terminal drought stress than under WW conditions (Table S11-14). Such accelerated maturity under water deficit is consistent with a drought-escape response. Nevertheless, DH and DM were not correlated with YSI at Koka (r ≤ 0.21, P > 0.05) and were only weakly correlated with YSI at Hawassa (r = −0.05 to 0.10), indicating that differences in phenology among genotypes contributed little to their ranking for drought tolerance (Figure S3).

Water deficit also reduced most agronomic traits, although the magnitude of reduction varied between the two testing sites. At Hawassa, TT, ET, PH, and GY decreased by 18.6%, 16.6%, 9.9%, and 47.0%, respectively, whereas PBP and SP increased by 8.2% and 2.6% (Figure S4). At Koka, all seven agronomic traits decreased under WD conditions: TT by 22.7%, ET by 27.4%, PH by 28.1%, PL by 1.0%, PBP by 10.8%, SP by 15.2% and GY by 51.8%. This shows generally the reducing effect of drought which might be related to adaptation response of tef genotypes to change in moisture conditions.

### 3.2. Estimation of genetic parameters, heritability and genetic advance

The genotypic coefficient of variation (GCV) and phenotypic coefficient of variation (PCV) represent measures of variability expressed as a percentage of the overall population mean. These coefficients indicate the magnitude of genotypic and phenotypic variation present in the population (Shukla et al., 2006). Although genotype performance was weakly correlated among the four environments, the overall PCV and GCV values indicated that GY and SP exhibited the highest variability (Table S15). Also, DH showed a relatively high PCV but a low GCV, suggesting a greater influence of environmental factors on this trait.

Under WD conditions, the highest PCV at Hawassa was observed for GY, followed by ET, TT, PBP, and SP (Table 4). On the other hand, under the same moisture condition at Koka, GY also exhibited the highest PCV, followed by SP, PL, PBP, PH, ET, and TT. Similarly, at Hawassa, the highest GCV under WD conditions was recorded for GY, followed by PBP and SP. At Koka, GY also showed the highest GCV, followed by SP, PL, and PBP.

Broad sense heritability (H^2^) measures the effectiveness of genotypic selection based on phenotypic performance (Johnson et al., 1955) and H^2^ showed considerable variations among the traits and environments. Overall, H² ranged from 3.34% for DH to 75.65% for PL (Table S15). Under WD conditions at Hawassa, H² ranged from 12.73% for ET to 94.29% for GY (Table 3). At Koka, under WD conditions, the lowest H² values were recorded for TT and ET, whereas the highest values were observed for GY (93.43%) and SP (96.33%). In general, higher H² values were observed under WW conditions, except for PBP, PH, and SP at Hawassa.

Genetic advance is a measure of expected improvement after selection (Alambo et al., 2022; Johnson et al., 1955). In the present study, its values under WD conditions at Hawassa ranged from 1 for GY to 300 for SP while at Koka it ranged from 0.78 for GY to 202 for SP (Table 4). Genetic advance as percentage of mean (GAM) is a measure of expected improvement to the ratio of the mean of the population in a particular trait (Alambo et al., 2022; Hanson et al., 1956). In this study, GAM ranged from 1.93% to 81%, with the smallest value observed for DM and the highest for GY under WD conditions in Hawassa. On the other hand, GAM at Koka, ranged from 1 to 95% under WD conditions for the same traits. In general, higher GAM was observed under WW conditions for most traits.

**Table 4.**
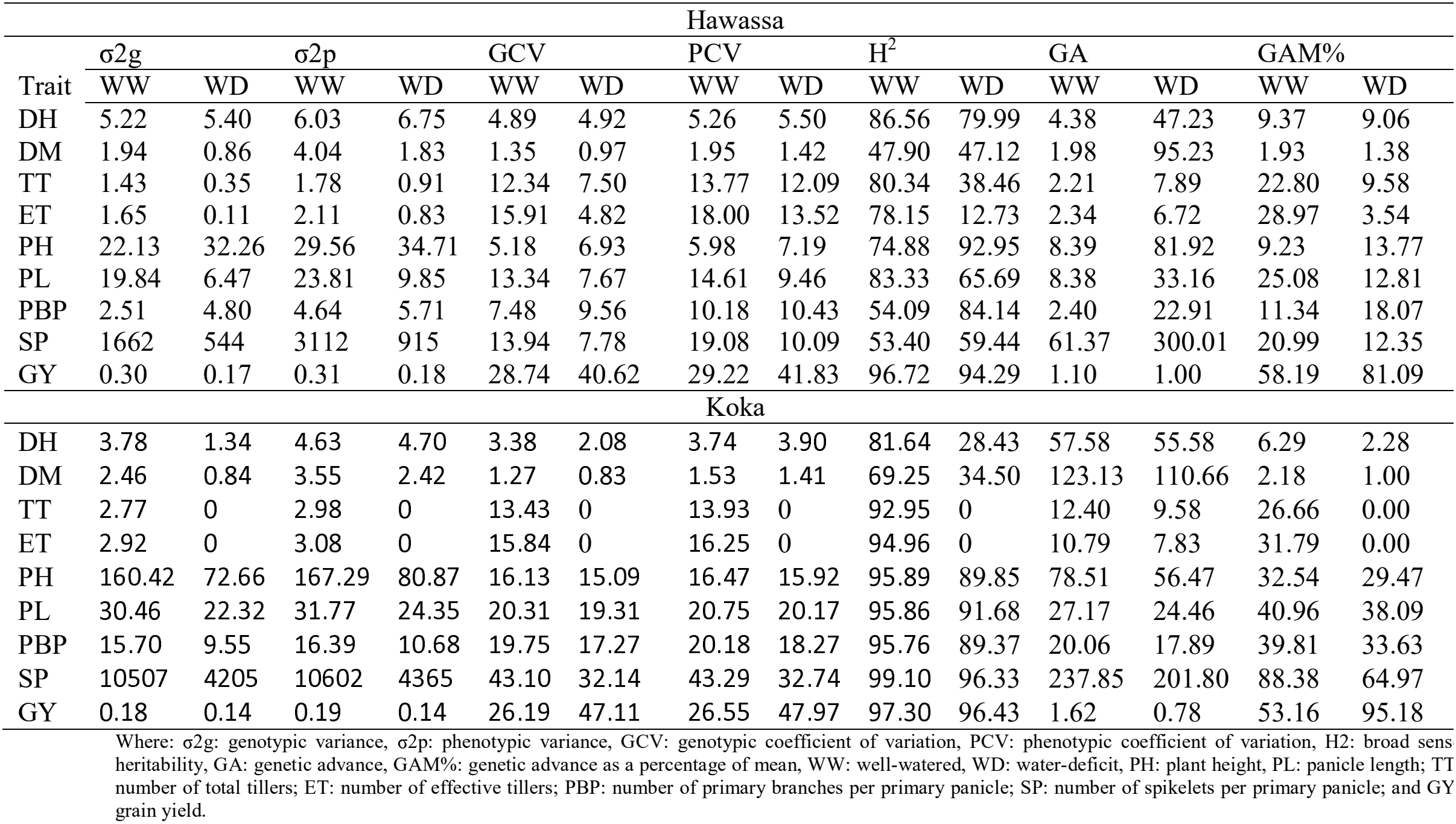
Variance components, heritability, genetic advance of 60 tef genotypes for nine phenological and agronomic traits under well-watered (WW) and water-deficit (WD) conditions at Hawassa and Koka.

| Hawassa |  |  |  |  |  |  |  |  |  |  |  |  |  |  |
|  | σ2g |  | σ2p |  | GCV |  | PCV |  | H<sup>2</sup> |  | GA |  | GAM% |  |
| Trait | WW | WD | WW | WD | WW | WD | WW | WD | WW | WD | WW | WD | WW | WD |
|---|---|---|---|---|---|---|---|---|---|---|---|---|---|---|
| DH | 5.22 | 5.40 | 6.03 | 6.75 | 4.89 | 4.92 | 5.26 | 5.50 | 86.56 | 79.99 | 4.38 | 47.23 | 9.37 | 9.06 |
| DM | 1.94 | 0.86 | 4.04 | 1.83 | 1.35 | 0.97 | 1.95 | 1.42 | 47.90 | 47.12 | 1.98 | 95.23 | 1.93 | 1.38 |
| TT | 1.43 | 0.35 | 1.78 | 0.91 | 12.34 | 7.50 | 13.77 | 12.09 | 80.34 | 38.46 | 2.21 | 7.89 | 22.80 | 9.58 |
| ET | 1.65 | 0.11 | 2.11 | 0.83 | 15.91 | 4.82 | 18.00 | 13.52 | 78.15 | 12.73 | 2.34 | 6.72 | 28.97 | 3.54 |
| PH | 22.13 | 32.26 | 29.56 | 34.71 | 5.18 | 6.93 | 5.98 | 7.19 | 74.88 | 92.95 | 8.39 | 81.92 | 9.23 | 13.77 |
| PL | 19.84 | 6.47 | 23.81 | 9.85 | 13.34 | 7.67 | 14.61 | 9.46 | 83.33 | 65.69 | 8.38 | 33.16 | 25.08 | 12.81 |
| PBP | 2.51 | 4.80 | 4.64 | 5.71 | 7.48 | 9.56 | 10.18 | 10.43 | 54.09 | 84.14 | 2.40 | 22.91 | 11.34 | 18.07 |
| SP | 1662 | 544 | 3112 | 915 | 13.94 | 7.78 | 19.08 | 10.09 | 53.40 | 59.44 | 61.37 | 300.01 | 20.99 | 12.35 |
| GY | 0.30 | 0.17 | 0.31 | 0.18 | 28.74 | 40.62 | 29.22 | 41.83 | 96.72 | 94.29 | 1.10 | 1.00 | 58.19 | 81.09 |
| Koka |  |  |  |  |  |  |  |  |  |  |  |  |  |  |
| DH | 3.78 | 1.34 | 4.63 | 4.70 | 3.38 | 2.08 | 3.74 | 3.90 | 81.64 | 28.43 | 57.58 | 55.58 | 6.29 | 2.28 |
| DM | 2.46 | 0.84 | 3.55 | 2.42 | 1.27 | 0.83 | 1.53 | 1.41 | 69.25 | 34.50 | 123.13 | 110.66 | 2.18 | 1.00 |
| TT | 2.77 | 0 | 2.98 | 0 | 13.43 | 0 | 13.93 | 0 | 92.95 | 0 | 12.40 | 9.58 | 26.66 | 0.00 |
| ET | 2.92 | 0 | 3.08 | 0 | 15.84 | 0 | 16.25 | 0 | 94.96 | 0 | 10.79 | 7.83 | 31.79 | 0.00 |
| PH | 160.42 | 72.66 | 167.29 | 80.87 | 16.13 | 15.09 | 16.47 | 15.92 | 95.89 | 89.85 | 78.51 | 56.47 | 32.54 | 29.47 |
| PL | 30.46 | 22.32 | 31.77 | 24.35 | 20.31 | 19.31 | 20.75 | 20.17 | 95.86 | 91.68 | 27.17 | 24.46 | 40.96 | 38.09 |
| PBP | 15.70 | 9.55 | 16.39 | 10.68 | 19.75 | 17.27 | 20.18 | 18.27 | 95.76 | 89.37 | 20.06 | 17.89 | 39.81 | 33.63 |
| SP | 10507 | 4205 | 10602 | 4365 | 43.10 | 32.14 | 43.29 | 32.74 | 99.10 | 96.33 | 237.85 | 201.80 | 88.38 | 64.97 |
| GY | 0.18 | 0.14 | 0.19 | 0.14 | 26.19 | 47.11 | 26.55 | 47.97 | 97.30 | 96.43 | 1.62 | 0.78 | 53.16 | 95.18 |

Where: σ2g: genotypic variance, σ2p: phenotypic variance, GCV: genotypic coefficient of variation, PCV: phenotypic coefficient of variation, H2: broad sense heritability, GA: genetic advance, GAM%: genetic advance as a percentage of mean, WW: well-watered, WD: water-deficit, PH: plant height, PL: panicle length; TT[illegible] number of total tillers; ET: number of effective tillers; PBP: number of primary branches per primary panicle; SP: number of spikelets per primary panicle; and GY[illegible] grain yield.

### 3.3. Principal component analysis (PCA)

Nine principal components (PCs) were extracted from the nine traits in each environment. Following the Kaiser–Guttman criterion, PCs with eigenvalues greater than one were retained (Kumar et al., 2011). This criterion was met for the first three PCs in all environments and for PC4 only at Hawassa under WD conditions (eigenvalue 1.10) (Table 5).

Under WD conditions, PC1 explained 27% and 36% of the total variation at Hawassa and Koka, respectively, and the respective values for PC2 were 19% and 20%. On the other hand, PC1 explained more of the variation under WW conditions (32% in Hawassa and 41% at Koka).

**Table 5.** Eigenvalues of the first four principal components (PCs) of nine traits under well-watered and water-deficit conditions for 60 tef genotypes at Hawassa and Koka.

|  | Hawassa |  |  |  |  |  |  |  |
|  | Well-watered (WW) |  |  |  | Water-deficit (WD) |  |  |  |
| Variable | PC1 | PC2 | PC3 | PC4 | PC1 | PC2 | PC3 | PC4 |
|---|---|---|---|---|---|---|---|---|
| Eigenvalue | 2.86 | 1.69 | 1.51 | 0.88 | 2.50 | 1.74 | 1.39 | 1.10 |
| Variation (%) | 32 | 18 | 16 | 9 | 27 | 19 | 15 | 12 |
| Cumulative Variance (%) | 32 | 50 | 67 | 77 | 27 | 47 | 62 | 75 |
|  | Koka |  |  |  |  |  |  |  |
| Eigen Value | 3.69 | 1.61 | 1.32 | 0.83 | 3.28 | 1.82 | 1.42 | 0.90 |
| Variation (%) | 41 | 18 | 14 | 9 | 36 | 2 | 15 | 9 |
| Cumulative Variance (%) | 41 | 59 | 73 | 83 | 36 | 57 | 73 | 83 |

Traits with loadings close to zero contribute little to a PC, whereas those with large absolute loadings contribute most (Chahal and Gosal, 2002). For PC1, traits such as DM, TT, and ET contributed the most to the total variation at Hawassa under WD conditions, while traits such as PH, PL, PBP, and SP were the largest contributors at Koka (Figure 2). For PC2, PH, PL and GY had the largest contributions in Hawassa under WW conditions. However, at Koka, TT and ET were the primary contributors under both WW and WD conditions. Phenological traits also contributed to the variation under WD conditions.

**Figure 2.**
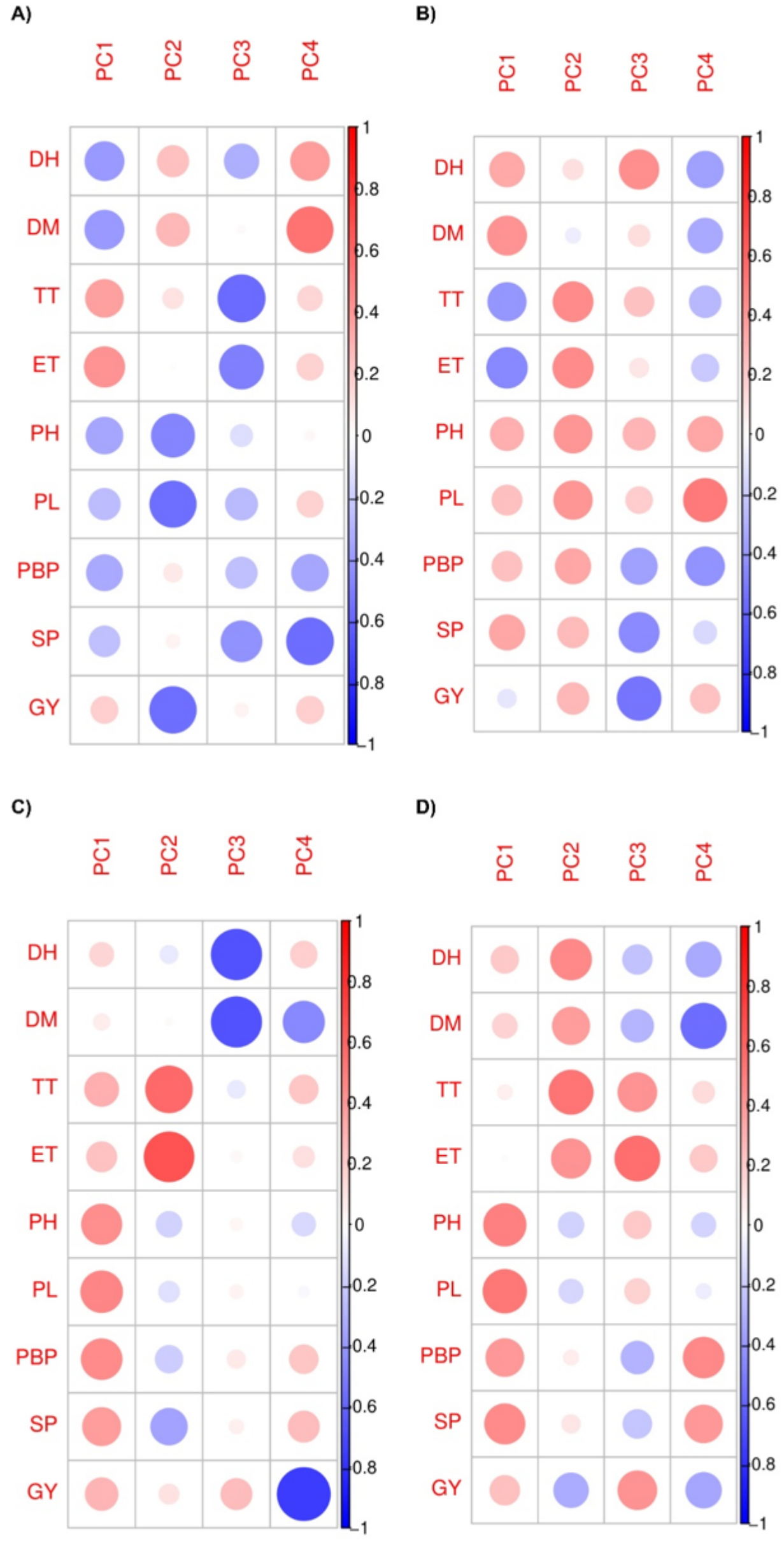
Loadings (eigenvectors) of the first four principal components (PCs) using 60 genotypes and nine agronomic traits. (A) At Hawassa under WW conditions; (B) At Hawassa under WD conditions; (C) At Koka under WW conditions; and (D) At Koka under WD conditions. Where: WW: well-watered, WD: water-deficit, DH: days to heading, DM: days to maturity, PH: plant height, PL: panicle length, TT: number of total tillers, ET: number of effective tillers, PBP: number of primary branches per main panicle, SP: number of spikelets per main panicle, and GY: grain yield. Note: The size of each circle represents the magnitude of the corresponding value. Blue circles indicate negative values, whereas red circles indicate positive values.

Variable correlation plots illustrate the contribution of individual traits to total variation by mapping them within the first two PCs. Traits represented by lines closer to the perimeter of the circle indicate higher contributions, whereas shorter lines near the origin signify minimal contributions (Abdi and Williams, 2010). Accordingly, PH and PL exhibited the highest contributions under WD conditions at Koka and under WW conditions at Hawassa. Gain yield also showed a relatively high contribution under WW conditions at Hawassa. Similarly TT and ET also contributed substantially to observed variation under WD conditions at Hawassa and WW conditions at Koka (Figure 3).

**Figure 3.**
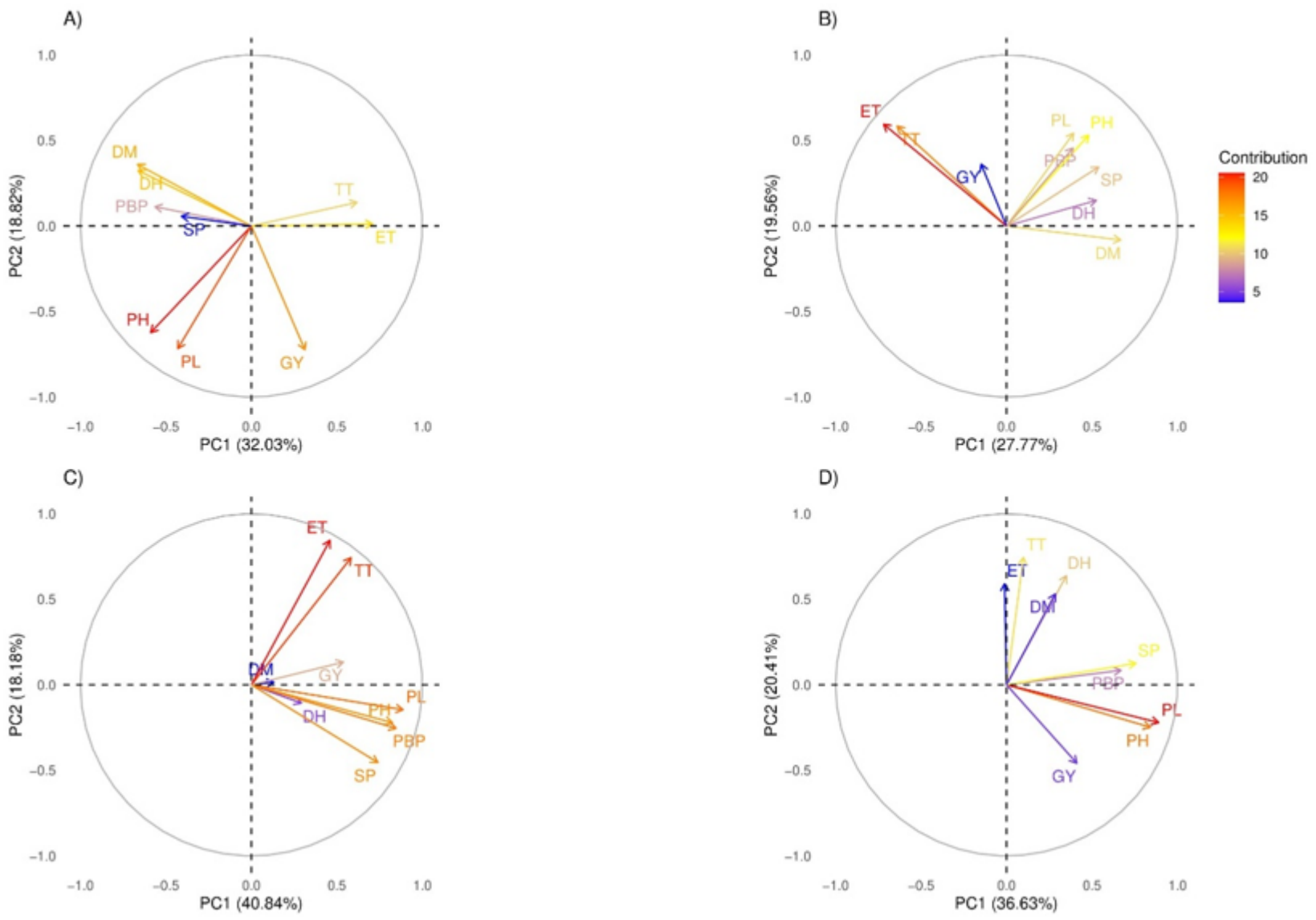
Principal component analysis (PCA) for agronomic traits. (A) At Hawassa WW conditions; (B) At Hawassa WD conditions; (C) At Koka WW conditions; and (D) At Koka WD conditions. Where: WW: well-watered and WD: water-deficit. **Note**: PCA included days to heading (DH), days to maturity (DM), no. of total tillers (TT), no. of effective tillers (ET), plant height (PH), panicle length (PL), number of primary branches per main panicle (PBP), no. of spikelets per main panicle (SP) and grain yield (GY).

### 3.4. Stress tolerance Indices

Genotypes were ranked separately at each site with the rank-sum procedure described in the material and methods. The ten highest- and lowest-ranked genotypes are shown in Table 5, and the full rankings in Table S16 (for Hawassa) and Table S17 (Koka).

At Hawassa, the most tolerant genotypes identified were Koye, Boset, Lakech, Mechare, and DZ-01-1132, while in Koka, Boni, Genete, Purpurea, DZ-01-1556, and Bora were the most tolerant genotypes (Table 6). Hence Boni, Genete and DZ-01-146A ranked among the top ten at both sites. Among the ten most tolerant genotypes at Hawassa, Koye, Boset and Boni had the highest yields under both WD and WW conditions (Figure 4), whereas DZ-01-1132 ranked fifth mainly because of its small yield reduction. Thus, the rank sum rewarded both high yield and small yield reduction; high yield under a single moisture regime did not necessarily translate into superior drought tolerance.

Because SSI, YSI and YRP are monotonic functions of the same ratio (YWD/YWW), they produced identical genotype rankings (Table 5), and DRI was closely correlated with YWD (r_s_ = 0.92 at Hawassa and 0.96 at Koka). Mean productivity index was more closely associated with YWW (r_s_ = 0.87 and 0.85) than with YWD, whereas GM was associated with GY under both water regimes (Figure 5). According to the classification of Fernandez (1992), 15 genotypes at Hawassa and 12 at Koka yielded above the trial mean under both moisture regimes (group A) (Figure 4). Interestingly, only Boni, Genete, DZ-01-146A and Mechare genotypes belonged to group A at both sites.

**Figure 4.**
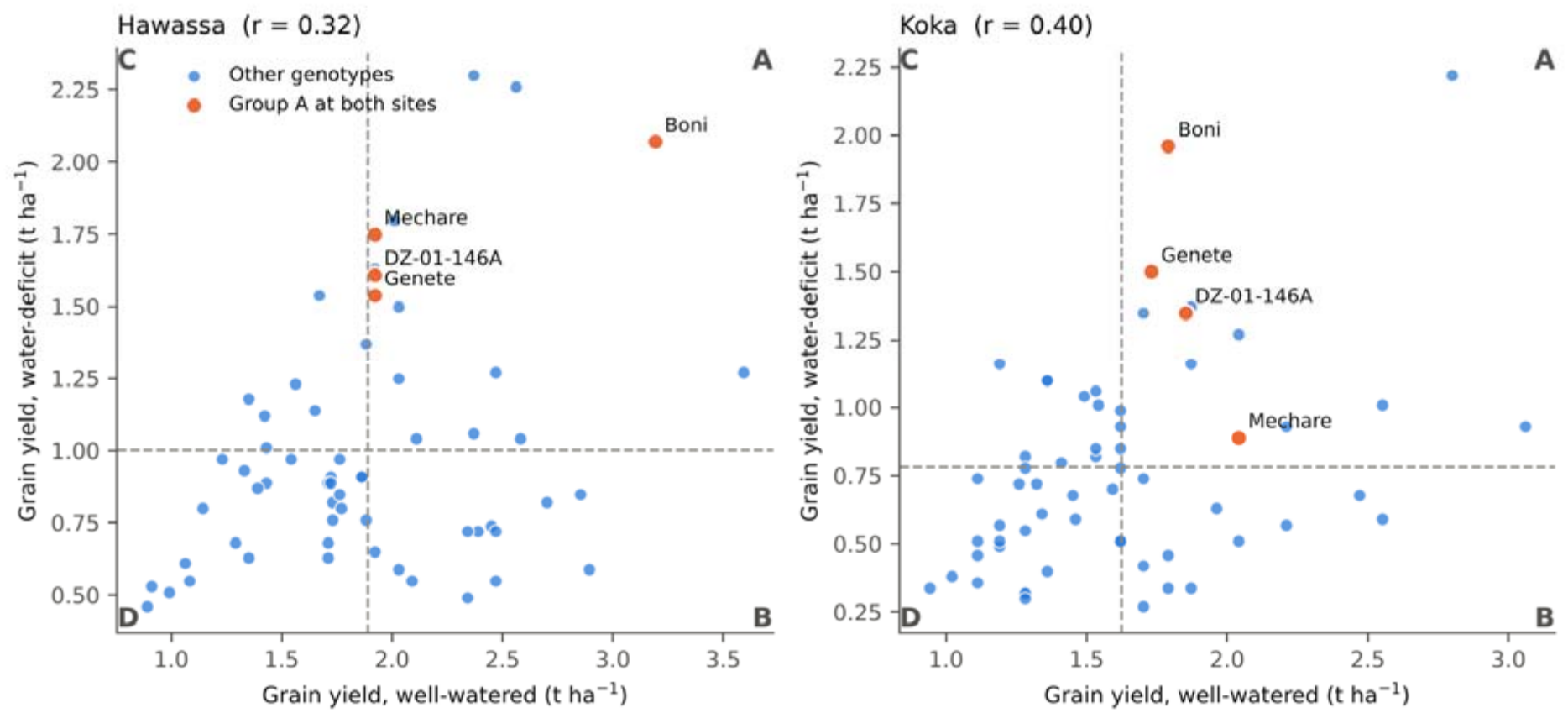
Grain yield under WD vs WW conditions (Fernandez quadrants A–D; dashed lines = trial means).

**Figure 5.**
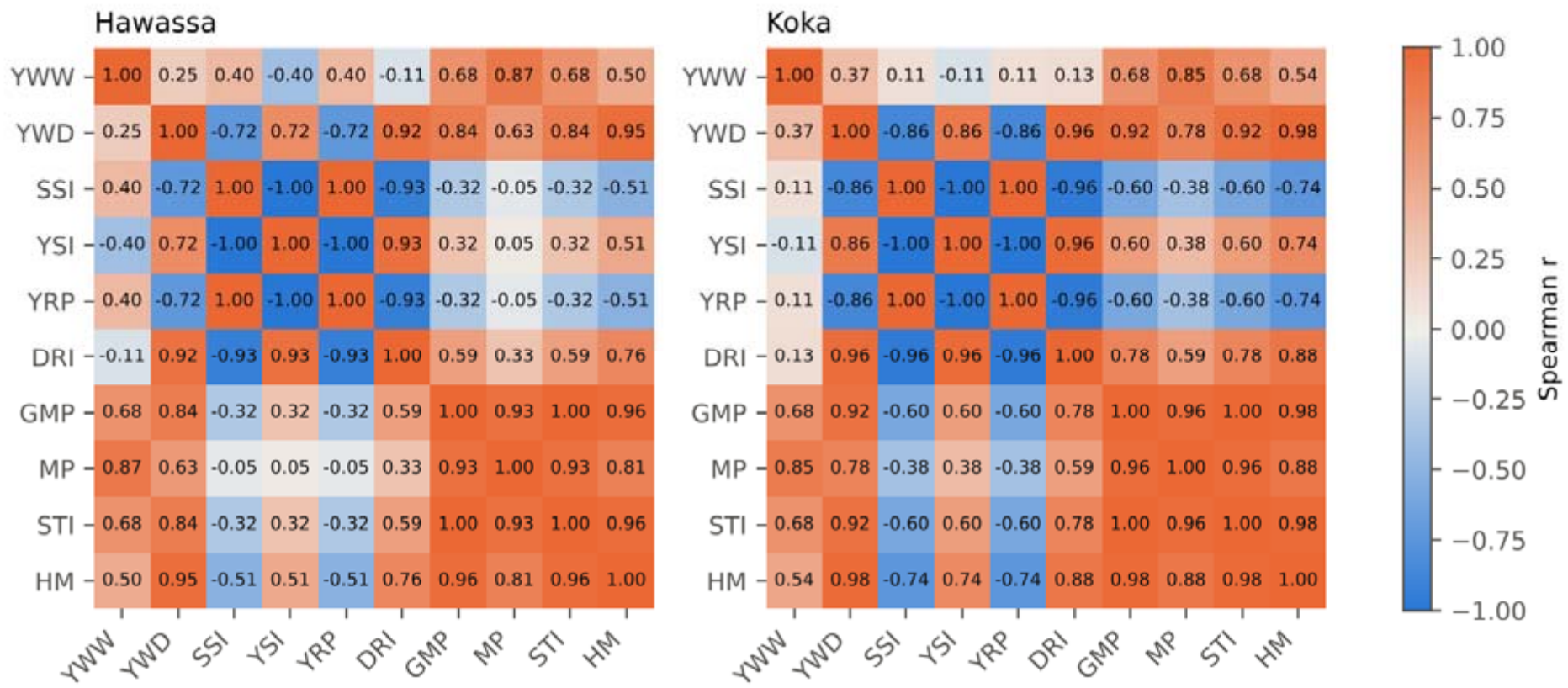
Spearman correlations among grain yield and drought tolerance indices at Hawassa and Koka (genotype means, n = 60). Where: YWW: grain yield under well-watered condition, YWD: grain yield under water-deficit condition, SSI: stress susceptibility index, YSI: yield stability index, YRP: yield reduction percent, DRI: drought resistance index, GMP: geometric mean percent, MP: mean productivity index, STI: stress tolerance index, and HM: harmonic mean index.

**Table 6.**
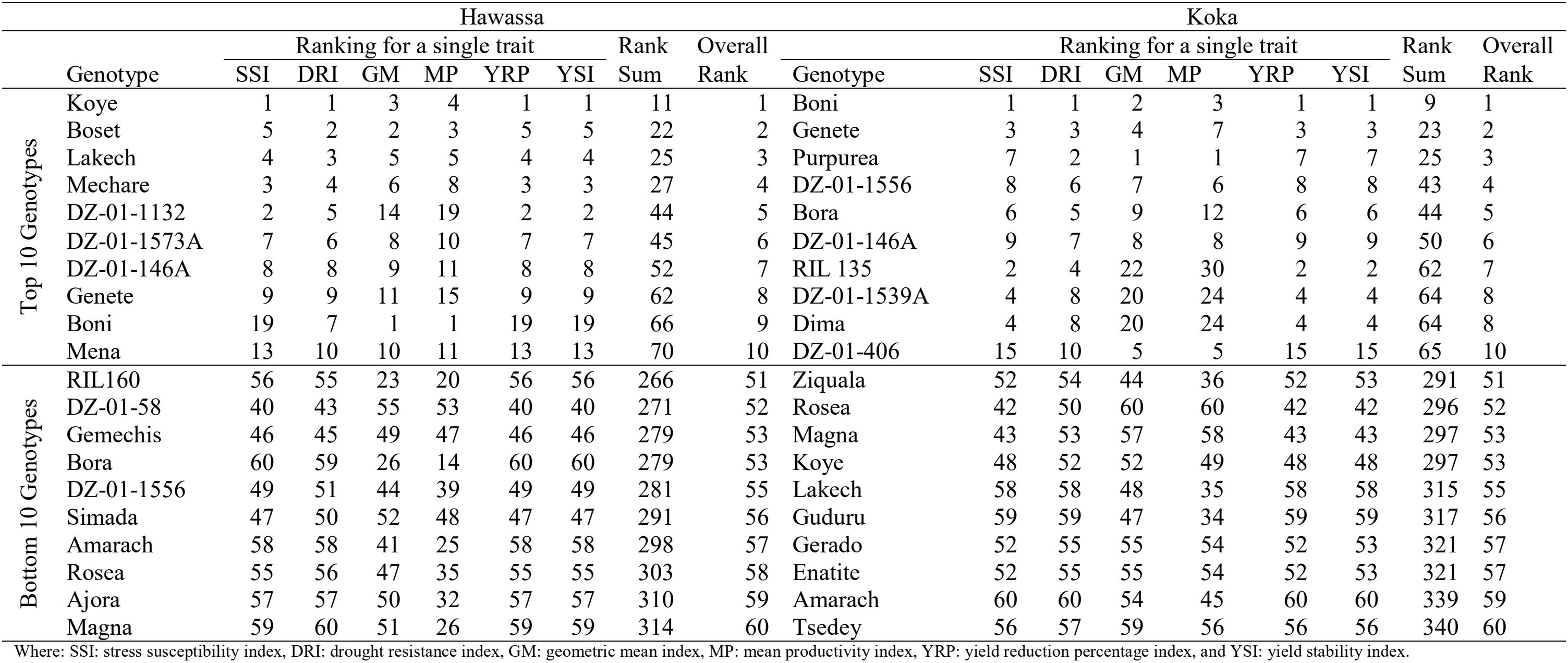
Individual and overall ranks based on drought tolerance indices, for the top and bottom ten genotypes among 60 tef genotypes evaluated at Hawassa and Koka.

|  |  | Hawassa |  |  |  |  |  |  |  | Koka |  |  |  |  |  |  |  |  |
|  |  | Ranking for a single trait |  |  |  |  |  | Rank Sum | Overall Rank |  | Ranking for a single trait |  |  |  |  |  | Rank Sum | Overall Rank |
|  | Genotype | SSI | DRI | GM | MP | YRP | YSI |  |  | Genotype | SSI | DRI | GM | MP | YRP | YSI |  |  |
|---|---|---|---|---|---|---|---|---|---|---|---|---|---|---|---|---|---|---|
| Top 10 Genotypes | Koye | 1 | 1 | 3 | 4 | 1 | 1 | 11 | 1 | Boni | 1 | 1 | 2 | 3 | 1 | 1 | 9 | 1 |
|  | Boset | 5 | 2 | 2 | 3 | 5 | 5 | 22 | 2 | Genete | 3 | 3 | 4 | 7 | 3 | 3 | 23 | 2 |
|  | Lakech | 4 | 3 | 5 | 5 | 4 | 4 | 25 | 3 | Purpurea | 7 | 2 | 1 | 1 | 7 | 7 | 25 | 3 |
|  | Mechare | 3 | 4 | 6 | 8 | 3 | 3 | 27 | 4 | DZ-01-1556 | 8 | 6 | 7 | 6 | 8 | 8 | 43 | 4 |
|  | DZ-01-1132 | 2 | 5 | 14 | 19 | 2 | 2 | 44 | 5 | Bora | 6 | 5 | 9 | 12 | 6 | 6 | 44 | 5 |
|  | DZ-01-1573A | 7 | 6 | 8 | 10 | 7 | 7 | 45 | 6 | DZ-01-146A | 9 | 7 | 8 | 8 | 9 | 9 | 50 | 6 |
|  | DZ-01-146A | 8 | 8 | 9 | 11 | 8 | 8 | 52 | 7 | RIL 135 | 2 | 4 | 22 | 30 | 2 | 2 | 62 | 7 |
|  | Genete | 9 | 9 | 11 | 15 | 9 | 9 | 62 | 8 | DZ-01-1539A | 4 | 8 | 20 | 24 | 4 | 4 | 64 | 8 |
|  | Boni | 19 | 7 | 1 | 1 | 19 | 19 | 66 | 9 | Dima | 4 | 8 | 20 | 24 | 4 | 4 | 64 | 8 |
|  | Mena | 13 | 10 | 10 | 11 | 13 | 13 | 70 | 10 | DZ-01-406 | 15 | 10 | 5 | 5 | 15 | 15 | 65 | 10 |
| Bottom 10 Genotypes | RIL160 | 56 | 55 | 23 | 20 | 56 | 56 | 266 | 51 | Ziquala | 52 | 54 | 44 | 36 | 52 | 53 | 291 | 51 |
|  | DZ-01-58 | 40 | 43 | 55 | 53 | 40 | 40 | 271 | 52 | Rosea | 42 | 50 | 60 | 60 | 42 | 42 | 296 | 52 |
|  | Gemechis | 46 | 45 | 49 | 47 | 46 | 46 | 279 | 53 | Magna | 43 | 53 | 57 | 58 | 43 | 43 | 297 | 53 |
|  | Bora | 60 | 59 | 26 | 14 | 60 | 60 | 279 | 53 | Koye | 48 | 52 | 52 | 49 | 48 | 48 | 297 | 53 |
|  | DZ-01-1556 | 49 | 51 | 44 | 39 | 49 | 49 | 281 | 55 | Lakech | 58 | 58 | 48 | 35 | 58 | 58 | 315 | 55 |
|  | Simada | 47 | 50 | 52 | 48 | 47 | 47 | 291 | 56 | Guduru | 59 | 59 | 47 | 34 | 59 | 59 | 317 | 56 |
|  | Amarach | 58 | 58 | 41 | 25 | 58 | 58 | 298 | 57 | Gerado | 52 | 55 | 55 | 54 | 52 | 53 | 321 | 57 |
|  | Rosea | 55 | 56 | 47 | 35 | 55 | 55 | 303 | 58 | Enatite | 52 | 55 | 55 | 54 | 52 | 53 | 321 | 57 |
|  | Ajora | 57 | 57 | 50 | 32 | 57 | 57 | 310 | 59 | Amarach | 60 | 60 | 54 | 45 | 60 | 60 | 339 | 59 |
|  | Magna | 59 | 60 | 51 | 26 | 59 | 59 | 314 | 60 | Tsedey | 56 | 57 | 59 | 56 | 56 | 56 | 340 | 60 |

Where: SSI: stress susceptibility index, DRI: drought resistance index, GM: geometric mean index, MP: mean productivity index, YRP: yield reduction percentage index, and YSI: yield stability index.

### 3.5. Cluster analysis

Genotypes were clustered on the basis of GY under WW and WD conditions and the six drought tolerance indices. The number of clusters was determined from the total within-cluster sum of squares (elbow method; Figure S5) (Macqueen, 1967).

At Hawassa, the 60 tef genotypes were grouped into four clusters, with a relatively balanced distribution of genotypes (11, 15 and 12) among three of them. Cluster I was characterized by higher GY under both WW and WD conditions, along with low SSI and YRP and high values for DRI, GM, MP, and YSI. These values suggest that the genotypes in Cluster I are high yielding and resilient to moisture scarcity, with minimal reduction in GY relative to WW conditions. Notably, most of the top 10 genotypes based on GY and stress tolerance indices were included in this cluster (Table 7 and Figure 6A).

Cluster IV had high GY under WW conditions but low GY under WD conditions, with high SSI, YRP and average GM and MP, as well as low YSI. This pattern highlights the sensitivity of these genotypes to moisture stress and their relative suitability for environments with optimal moisture. On the other hand, genotypes in Cluster III showed intermediate performance under both WW and WD conditions, reflecting moderate GY and stress tolerance indices. These genotypes are therefore more tolerant to WD than those in Clusters II and IV, but less tolerant to WD to those in Cluster I.

At Koka, the 60 tef genotypes were grouped into four clusters, comprising 28, 7, 23, and 2 genotypes in Clusters I, II, III, and IV, respectively (Table 6). Clusters II and IV were characterized by high GY under WW conditions (Table 6 and Figure 6B). However, only Cluster IV demonstrated high GY under WD conditions. Cluster IV, which consists of only two genotypes, was further distinguished by low SSI and YRP and high values of GM, MP and YSI. These values suggest that the genotypes in Cluster IV had enhanced tolerance to moisture scarcity and maintained high yield potential under optimal moisture conditions.

At Koka, Cluster I comprised nearly half of the genotypes and had intermediate GY under both moisture regimes. The genotypes in this cluster also displayed moderate tolerance indices, along with intermediate YRP, indicating their intermediate suitability for both conditions. On contrary, Cluster III, which contains 38% of the total tef genotypes, was characterized by low GY under both moisture conditions. These 23 genotypes had a higher susceptibility index and lower tolerance indices, with reduced values for GM, MP, and YSI, indicating that they are poorly suited to either condition.

**Table 7.** Mean grain yield (GY) and six stress tolerance indices of four clusters and number of genotypes in each cluster at Hawassa and Koka.

|  |  | Hawassa |  |  |  |  |  |  |  |
| Cluster | No. of Genotypes | YWW (ton ha<sup>-1</sup>) | YWD (ton ha<sup>-1</sup>) | SSI | DRI | GM | MP | YRP | YSI |
|---|---|---|---|---|---|---|---|---|---|
| I | 11 | 2.13 | 1.75 | 0.35 | 1.48 | 45.71 | 46.00 | 16.45 | 0.84 |
| II | 22 | 1.74 | 0.99 | 0.87 | 0.59 | 30.91 | 32.31 | 44.23 | 0.59 |
| III | 15 | 1.44 | 0.67 | 1.08 | 0.34 | 23.12 | 25.08 | 50.36 | 0.49 |
| IV | 12 | 2.52 | 0.73 | 1.51 | 0.22 | 32.01 | 38.44 | 65.35 | 0.29 |
|  |  | Koka |  |  |  |  |  |  |  |
| I | 28 | 1.57 | 0.96 | 0.72 | 0.81 | 28.98 | 30.00 | 37.53 | 0.62 |
| II | 7 | 2.39 | 0.71 | 1.36 | 0.27 | 30.66 | 36.78 | 70.89 | 0.29 |
| III | 23 | 1.38 | 0.45 | 1.27 | 0.22 | 18.70 | 21.94 | 65.92 | 0.34 |
| IV | 2 | 2.29 | 2.09 | 0.10 | 2.51 | 51.64 | 51.87 | 5.34 | 0.95 |

Where: YWW: grain yield under WW conditions, YWD: grain yield under WD conditions, SSI: stress susceptibility index, DRI: drought resistance index, GM: geometric mean index, MP: mean productivity index, YRP: yield reduction percentage index, and YSI: yield stability index.

**Figure 6.**
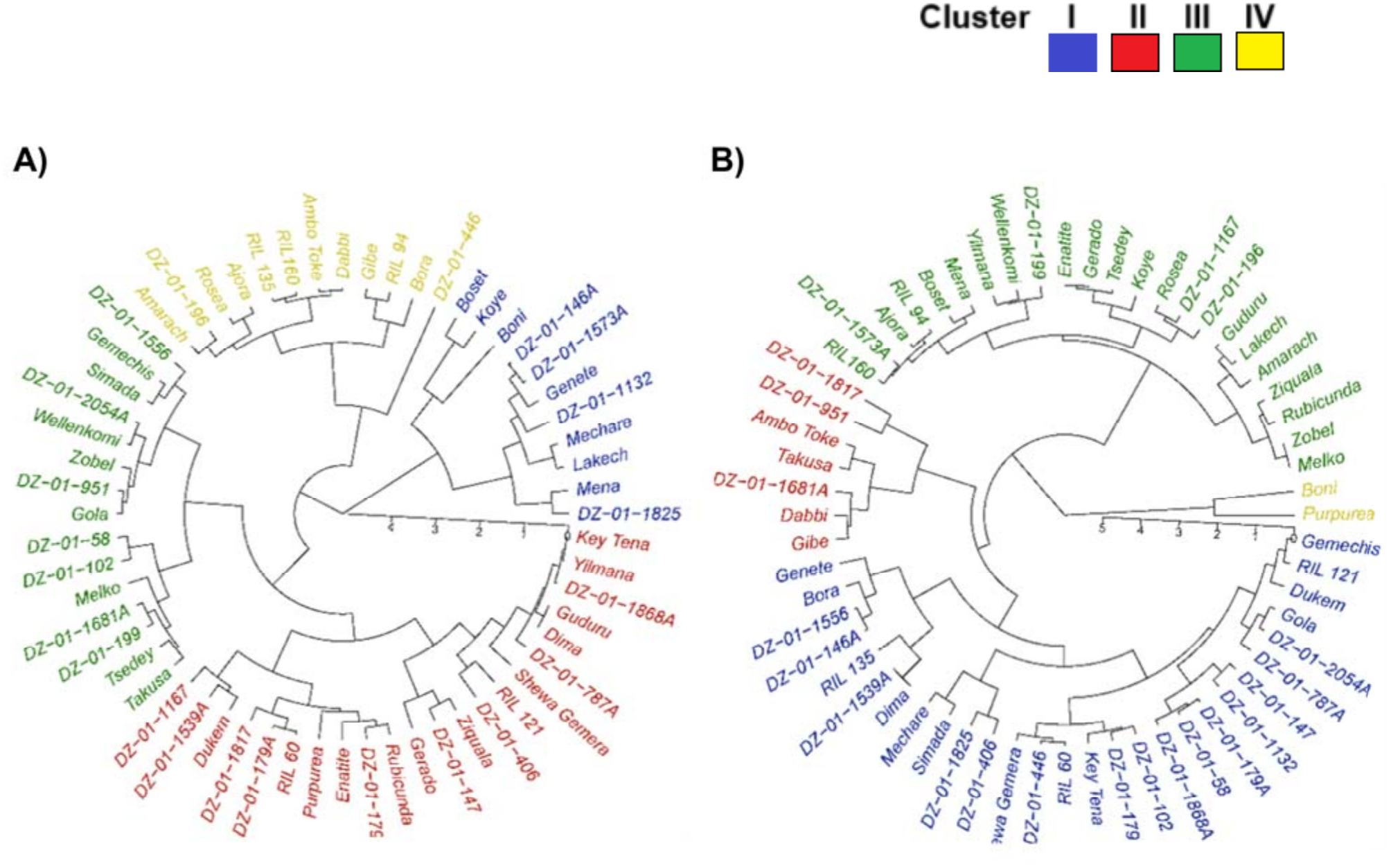
Clustering pattern of 60 tef genotypes based on GY and stress tolerance indices. (A) At Hawassa; and (B) At Koka.

### 3.6. Estimation of stability using AMMI stability value (ASV), Weighted Average of Absolute Scores (WAASB), and Multi Trait Stability Index (MTSI)

The ASV values ranged from 0.02 (Gemechis, the most stable genotype) to 1.70 (Purpurea, the least stable) (Figure 7A and Table S18). Combining the ASV and mean-yield ranks into the genotype selection index (GSI) (Table S18) separated genotypes into different combinations of yield and stability: (i) stable but low-yielding genotypes such as Gemechis and Gola; (ii) high-yielding but less stable genotypes such as Boni (highest mean GY; ASV rank 47), Purpurea and DZ-01-446A; and (iii) genotypes combining high yield with good stability. Mechare, Genete, DZ-01-146A and DZ-01-1825 (GY ranks 6, 5, 4 and 12; ASV ranks 15, 17, 19 and 13) had the lowest, i.e. best, GSI values (21–25). In the which-won-where view of the GGE biplot, the Hawassa and Koka environments fell into different sectors, with Boni the vertex (winning) genotype for the Hawassa environment and Purpurea for Koka environment (Figure 7B).

**Figure 7.**
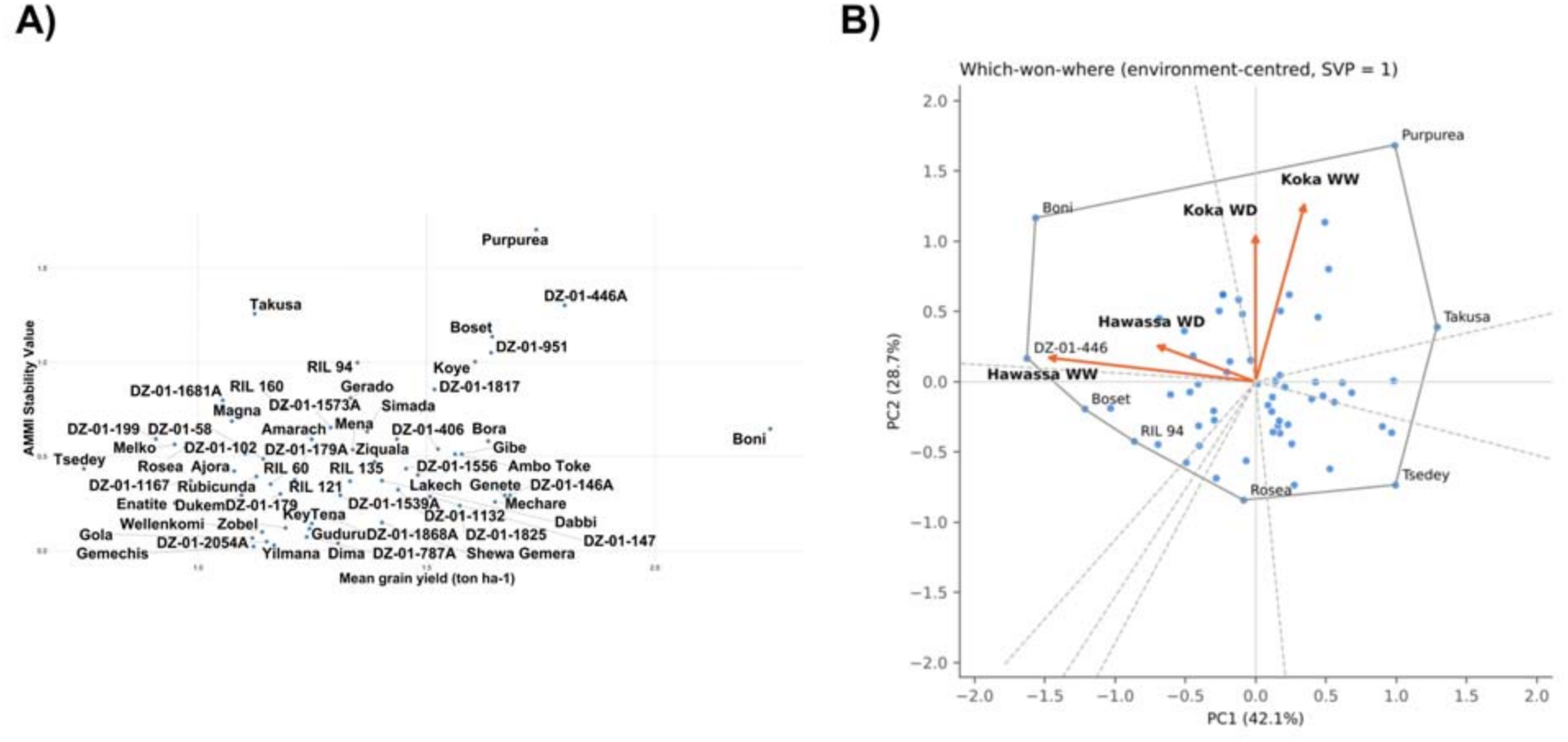
Biplots of 60 tef genotypes evaluated across four environments to assess genotype stability using (A) AMMI stability value (ASV) plotted against grain yield (GY) for genotype × environment interaction; (B) “which-won-where” polygon view of the GGE biplot (PC1 vs. PC2)

The Y × WAASB analysis classified the 60 genotypes and the four environments into four quadrants (Figure 8A). The genotypes and environments were distributed according to their mean yield and WAASB values, with higher WAASB values indicating lower stability. The WW environments were positioned in the high-yielding quadrant, whereas the WD environments were located in the low-yielding quadrant.

Similarly, the genotypes were distributed across the four quadrants according to their mean GY and stability. Most genotypes were grouped in the quadrant characterized by lower WAASB values and lower yield, indicating that they were relatively stable but had lower productivity. However, some genotypes were characterized by both low yield and low stability. For example, Takusa was positioned in Quadrant I, indicating relatively low yield and low stability. In contrast, productive genotypes such as Boni and Purpurea showed higher yield but relatively lower stability; however, their overall performance resulted in higher WAASBY values (Table S18). Genotypes such as Genete and DZ-01-1825 were positioned in Quadrant IV, indicating a combination of high GY and relatively greater stability, making them the genotypes of choice.

The multi-trait stability index (MTSI) was calculated to identify genotypes on the basis of overall trait performance and stability across environments. At a selection intensity of 15%, the MTSI selected Genete, Shewa Gemera, DZ-01-1132, Dabbi, Boni, Lakech, DZ-01-1825, DZ-01-146A, and DZ-01-147 which had the lowest MTSI values (Figure 8B). For the MTSI, the eight traits were grouped into three factors (FAs) by factor analysis of their WAASBY values (Table S19). Traits such as PH, PL, PBP and SP were grouped under FA1, TT and ET under FA2, while DM and GY were grouped under FA3. The nine genotypes selected based on their mean performance across traits were further evaluated using genotype–ideotype distance (Euclidean distance), calculated from the factor scores derived from FA. For the WAASBY values, all traits except DM showed positive selection differentials (SD), ranging from 12.1% to 28.5% (Table S19).

**Figure 8.**
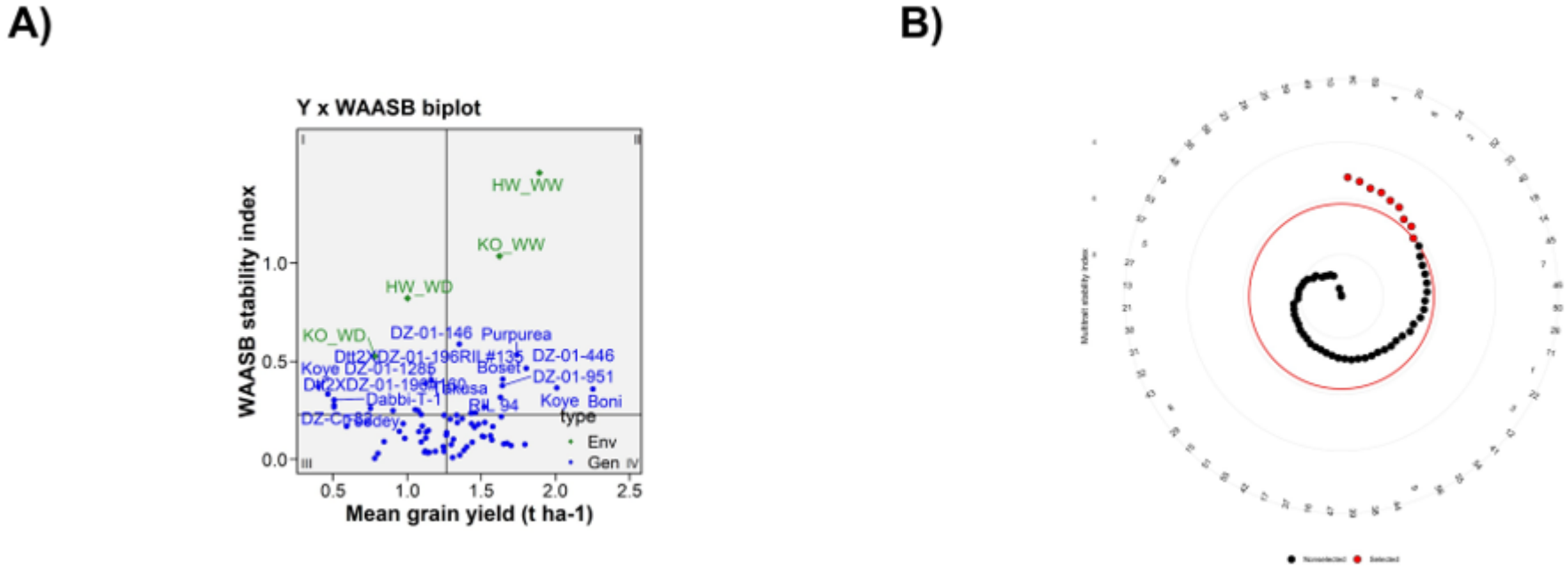
Biplots of 60 tef genotypes evaluated across four moisture environments to assess genotype stability based on (A) Weighted average of absolute scores (WAASB) plotted against grain yield (GY) based on the best linear unbiased predictions (BLUPs) of genotype × environment interaction; (B) Genotype ranking and selected genotypes based on the multi-trait stability index (MTSI), using a selection intensity of 15%. Where number in panel B represents genotypes 1=DZ-01-1817, 2=DZ-01-1132, 3=DZ-01-2054, 4=DZ-01-1825, 5=DZ-01-1573A, 6=DZ-01-147, 7=DZ-01-446A, 8=DZ-01-179, 9=DZ-01-1556, 10=DZ-01-196, 11=DZ-01-58, 12=DZ-01-1868, 13=Purpurea, 14=DZ-01-951, 15=DZ-01-1539A, 16=DZ-01-179A, 17=DZ-01-1681A, 18=DZ-01-406, 19=DZ-01-116, 20=Dabbi, 21=Rubicunda, 22=DZ-01-787A, 23=DZ-01-199, 24=DZ-01-146A, 25=DZ-01-102, 26=RIL121, 27= RIL94, 28=RIL160, 29=RIL60, 30=RIL135, 31=Melko, 32=Gemechis, 33=Lakech, 34=Genete, 35=Gerado, 36=Dukem, 37=Mena, 38=Gola, 39=Amarach, 40=Dima, 41=Ziquala, 42=Gibe, 43=Koye, 44= Ambo Toke, 45=Mechare, 46=Wellenkomi, 47=Yilmana, 48=Ajora, 49=Tsedey, 50=Bora, 51=Boset, 52=Boni, 53=Simada, 54=Key Tena, 55=Zobel, 56=Guduru, 57=Takusa, 58=Enatite, 59=Rosea and 60=Shewa Gemera

## 4. Discussion

Studies on genetic variability in contrasting moisture conditions, together with drought tolerance and stability indices, are essential for identifying key traits for crop improvement, breeding strategies, and tolerant genotypes (Abraha et al., 2017; Rasheed et al., 2023; Shiferaw et al., 2012b). This study assessed the genetic variability and stability of tef genotypes under contrasting moisture conditions.

### 4.1. Effect on phenology and agronomic traits

Tef genotypes differed significantly in several agronomic and phenological traits under both moisture regimes, suggesting substantial diversity among genotypes in their response to soil moisture variation. Genotypic variation in phenology was, however, limited: DM did not differ significantly among genotypes at Koka. In contrast, DM decreased under WD conditions at both sites. Such accelerated maturity under WD is a drought-escape response that allows plants to complete grain filling before stress becomes severe. Hence, in similar moisture-limited environments, early maturing genotypes could exploit drought escape (Shavrukov et al., 2017). Nevertheless, phenology was at most weakly associated with drought tolerance in this panel, so the genotype rankings for tolerance were not driven mainly by escape.

Studies by Abraha (2016) and Ferede et al. (2018) reported in tef significant genotypic variability in agronomic traits across moisture stress levels, consistent with the current study. The reduction in most traits under moisture stress is also consistent with previous studies (Admas and Belay, 2011; Alemu et al., 2024a; Shiferaw et al., 2012b).

Although drought stress reduced most agronomic traits, some traits such as PBP and SP showed a slight increase under WD conditions at Hawassa. This response may be attributed to the occurrence of little rainfall after the onset of moisture stress (Figure S1B), particularly around the heading stage (52 days after sowing which coincided to the late-heading stage) (Table S11 and S12). Such post-stress rainfall could have triggered regrowth or compensatory growth, resulting in higher PBP and SP under moisture scares conditions compared with WW conditions. Plants that have already experienced drought stress may have taken advantage of moisture availability by exhibiting accelerated growth relative to plants under normal conditions. Similar findings were reported by Liu et al. (2016), who observed enhanced growth rates and overcompensation of agronomic traits in wheat genotypes following mild drought stress and subsequent rehydration. Additionally, Yang et al. (2000) demonstrated that soil drying under varying nitrogen levels during the post-anthesis period (from nine days after anthesis to harvest) increased senescence, carbon partitioning to grains, harvest index, and grain yield, while shortening the grain-filling period, except under severe moisture stress.

### 4.2. Estimation of genetic parameters, heritability and genetic advance

For any breeding programme, knowledge of the magnitude and direction of genetic variability is important for establishing effective breeding strategies (Alambo et al., 2022; Mofokeng et al., 2019). Genotypic variance represents the heritable portion, partitioned from phenotypic variance after accounting for environmental variance (Weber and Moorthy, 1952). Genotypic coefficient of variance and PCV express the genotypic and phenotypic standard deviations, respectively, relative to the population mean, where GCV is the better indicator of the genetic variation available in a population (Shukla et al., 2006). In general, higher PCV and GCV values indicate greater opportunity for crop improvement, and a small difference between them indicates limited environmental influence on a trait (Alambo et al., 2022).

Under WD conditions, GY at both sites and SP at Koka exhibited high GCV, indicating ample genetic variability and scope for improvement through selection (Ngidi et al., 2024). High GCV indicates greater genetic variability, providing opportunities for selecting traits to enhance yield (Sumanth et al., 2017). Under WD conditions, moderate GCV was observed for PL, PBP and PH at Koka. This variability indicates scope for improving these traits through selection and hybridization (Abd-El-Aty et al., 2023; Mofokeng et al., 2019). Genotypic coefficient of variance estimates also changed with moisture regime and site, indicating that the environment influenced the expression of genetic variation. Prior studies by Admas and Belay (2011) and Shiferaw et al. (2012b), reported similar patterns of variation in GCV between WW and WD conditions for several agronomic traits. However, higher GCV in GY in the current study contrasts with intermediate values reported by Shiferaw et al. (2012b), aligning more closely with findings by Abraha (2016). Phenotypic coefficient of variance exceeded GCV for all traits in the current study, which indicates some environmental influence, although PH showed relatively little environmental effect, as also noted by Tuhina-Khatun et al. (2015) and Aditya and Bhartiya (2013).

Heritability in the broad sense measures the proportion of total phenotypic variance (which is the sum of genotypic and environmental variance) attributed to genetic factors (Johnson et al., 1955; Weber and Moorthy, 1952). High H^2^ indicates greater reliability of direct phenotypic selection. In the current study, H^2^ exceeded 60% for most traits under WD conditions, except for DH, DM, TT, and ET. Under WW conditions, H^2^ was high for all traits except for DM, PBP and SP at Hawassa, which showed intermediate H^2^. Similarly, high to intermediate H^2^ was reported in previous studies in contrasting moisture conditions (Abraha, 2016; Admas and Belay, 2011; Assefa et al., 2001, 1999; Chanyalew, 2010; Shiferaw et al., 2012b). However, lower H^2^ values have been reported for DM, PH and GY (Assefa et al., 2001, 1999; Ayalneh et al., 2012). In general, lower H^2^ values were reported for several traits under WD conditions (Abraha, 2016; Shiferaw et al., 2012b). Conversely, higher heritability for grain quality traits was reported in drought stress conditions compared to irrigated conditions (Taneva et al., 2019). However, inconsistency in H^2^ values was observed between the two moisture regimes in the current study. The H^2^ estimate for a particular trait may vary depending on the population, environment and the method of estimation (Taneva et al., 2019). Moreover, because H² was estimated within single environments, it includes genotype × environment interaction variance and is therefore likely to overestimate the heritability expected across environments. However, the low correlation of the environments limited the use of overall H^2^. The lower H^2^ of TT and ET under WD conditions in the present study agrees with the findings of Admas and Belay (2011) and Abraha (2016) who reported lower H^2^ in WD and WW conditions, respectively. This indicates limited genetic variability for TT, and introducing new variability for this trait, particularly for WD conditions, is therefore suggested.

Since H^2^ indicates only the heritable proportion of variance, combining it with GA gives a better indication of the expected response to selection (Alambo et al., 2022; Mohammed et al., 2023; Rao and Patil, 1996). Genetic advance as percent of means, the ratio of GA to the population mean, is a good indicator of the potential percentage improvement in a trait. In the current study, GAM ranged from 1% for DM under WD conditions at Koka to 95% for GY under WD conditions at Koka. Genetic advance as percent of means is commonly classified as low (<10%), moderate (10–20%) or high (>20%) (Abebe et al., 2017; Hanson et al., 1956). According to this under WD conditions, most traits were grouped under intermediate to high GAM. But DM, TT and ET showed low GAM. In WW conditions, all the traits except DH and DM showed high GAM.

Under WD conditions, high H² combined with high GAM was observed for PH, PL, PBP, SP and GY at Koka and intermediate to high GAM at Hawassa; GY also had high GCV at both locations, and SP at Koka. Such a combination is commonly interpreted as indicating a predominance of additive gene action (Johnson et al., 1955), which favours direct selection. However, broad-sense H² estimated within single environments cannot separate additive from non-additive genetic variance, so this interpretation should be confirmed with appropriate mating designs or multi-environment estimates. Similar findings for SP were reported by Assefa et al. (1999) under WW conditions, highlighting the potential of this trait in genetic improvement. But high heritability with low GA in most of the traits studied under WD conditions was also reported in from crosses of tef and *E.Pilosa* (Admas and Belay, 2011).

Under WW conditions, both most traits showed high H^2^ and GAM at both locations, except DH, DM, PH, and PBP at Hawassa. Similarly, Ayalneh et al. (2012) found higher H^2^ and GA for GY.

### 4.3. Principal component analysis (PCA)

PCA summarizes multiple correlated traits into a few PCs and helps to identify the contribution of individual variables to the total variability (Abdi and Williams, 2010; Jollife and Cadima, 2016). Of the nine traits investigated, PH and PL were the main contributors to the variability under WW conditions at Hawassa and WD conditions at Koka. Similarly, TT and ET were the main contributors to the variability under WD conditions at Hawassa and under WW conditions at Koka. In addition, under WD conditions, SP and PBP loaded strongly on PC1. Similar results were reported by Abraha (2016), who reported a high contribution of these traits to the first two PCs. This suggests that SP and PBP contribute strongly to discriminating genotypes under WD conditions.

### 4.4. Stress tolerance indices

Stress tolerance indices are valuable tools for identifying high-yielding and relatively tolerant genotypes under various stress conditions. The indices have related but distinct objectives: identifying genotypes, (i) tolerant to stress, (ii) with good average performance across conditions, (iii) with minimal yield reduction relative to optimal conditions, and (iv) stable across stress environments (Bennani et al., 2017). Combining indices therefore helps to identify genotypes that perform consistently across these criteria.

In this study, drought tolerance indices were combined through their ranks to identify high-yielding and tolerant genotypes. On this basis, Boni, Genete and DZ-01-146A were relatively tolerant at both Hawassa and Koka, whereas Rosea, Magna and Amarach were among the most susceptible at both sites. In contrast, Koye and Lakech were among the most tolerant at Hawassa but among the most susceptible at Koka, while Bora and DZ-01-1556 showed the opposite pattern, underlining the strong site dependence of drought tolerance rankings. The rank-sum approach should nevertheless be interpreted with caution: because SSI, YSI and YRP rank genotypes identically, relative yield reduction effectively received three times the weight of the productivity-based indices (GM and MP). Indices that integrate GY under both regimes, such as GM (which ranks genotypes identically to the stress tolerance index, STI; Fernandez (1992)), together with the Fernandez classification, are preferable for identifying genotypes that are both productive and tolerant. On this basis, Boni, Genete, DZ-01-146A and Mechare, which belonged to group A at both sites, are the most robust candidates.

The effective application of stress tolerance indices in identifying drought-tolerant genotypes has been reported in tef by Shiferaw et al. (2012b), Abraha et al. (2017), and Ferede et al. (2020). Their findings also highlighted the variability in stress tolerance indices, as well as the bias and inconsistency that may arise from relying on only a few indices.

### 4.5. Cluster analysis

Cluster analysis is a useful method for grouping genotypes based on their similarities by considering all the traits evaluated (Lübberstedt et al., 2023). In this study, clustering on GY and the drought tolerance indices produced four clusters at each site.

At both locations, the clusters fell into two contrasting groups. The first group consisted of genotypes that performed well under both WW and WD conditions. These included Boni, Genete, DZ-01-146A, DZ-01-1825, Lakech, and Boset at Hawassa, and Boni and Purpurea at Koka. Most of these genotypes were among the top performers across most traits, characterized by a low susceptibility index, low percent yield reduction, and high values of DRI, GM, MP and YSI.

The second group included genotypes that were high yielding in WW conditions but showed low yield in WD conditions. These genotypes included Takusa, Tsedey, Magna, Simada, Gola, and Melko at Hawassa, while at Koka, they included Takusa, Ambo Toke, Gibe, Dabbi, DZ-01-1681A, DZ-01-951, and DZ-01-1817. The suitability of clustering genotypes using drought tolerance indices has also been demonstrated in tef (Abraha, 2016; Ferede et al., 2020).

### 4.6. Stability indices for grain yield and other Traits

Drought tolerance indices compare the GY of each genotype in a single pair of environments. Consequently, they do not capture the temporal and spatial dimensions of stability, can misrepresent performance under WW conditions and cannot identify widely adapted genotypes (Arif et al., 2021; Mehraban et al., 2018). In contrast, stability indices are useful for identifying high-yielding and stable genotypes across diverse environments and for discriminating genotypes based on both performance and stability (Mengistu and Abu, 2023).

The GSI identified Mechare, Genete, DZ-01-146A and DZ-01-1825 as high-yielding and stable genotypes. In contrast, when ASV was considered alone, genotypes with relatively low mean GY, such as Gemechis (48th in mean GY), Wollenkomi (45th), and Gola (49th), ranked among the most stable. This indicates that ASV alone may favor genotypes with low yield, highlighting the importance of considering both stability and mean performance when identifying superior genotypes. Similar observations were reported in previous studies (Farshadfar, 2008; Kuru et al., 2025). Although GSI is useful for identifying genotypes with both high performance and stability, it does not fully account for the information contained in the later PCs. In the AMMI analysis, the first two IPCAs explained 84% of the GEI sum of squares (Table S9), whereas the later components may contain a proportion of random error (Olivoto et al., 2019a).

The use of BLUP-based approaches provides an alternative framework because LMMs can treat environmental effects as random and provide predictions of genotype performance across environments (Sa’diyah and Hadi, 2016). This framework can be complemented by WAASB and WAASBY, which incorporate the BLUPs of GEI effects and decompose the GEI structure to quantify stability while simultaneously considering genotype performance. These approaches facilitate the identification of high-performing and stable genotypes and allow genotypes to be distinguished according to combinations of yield and stability. In the present study, Mechare, Genete, DZ-01-146A and DZ-01-1825 were identified as stable and high-yielding genotypes by these approaches (GSI ranks 1–4 and WAASBY ranks 2–5), whereas Boni ranked first for WAASBY mainly because of its superior GY (WAASB rank 57). The results were generally consistent with those obtained using GSI, although WAASB/WAASBY provided additional discrimination among high-yielding genotypes. The WAASB and WAASBY were proposed by Olivoto et al. (2019a) and have subsequently been applied in multi-environment trials, including recent studies in crop improvement (Kuru et al., 2025). However, previous research has shown that AMMI can outperform BLUP-based approaches under some circumstances (Sa’diyah and Hadi, 2016), suggesting that the complementary use of AMMI- and BLUP-based measures may provide a more comprehensive assessment of genotype stability. Although the combined use of classical stability indices with GY did not consistently identify the same genotypes (Table S20), their integration with recently developed stability indices may provide additional advantages.

The multi-trait stability index provided an additional advantage by simultaneously incorporating multiple traits, allowing the identification of genotypes that combine yield performance with other desirable characteristics and traits associated with the primary breeding objective (Olivoto and Lúcio, 2020). In addition, GGE biplot analysis can be used to identify specifically and widely adapted genotypes and to characterize mega-environments, consistent with its original application in genotype-by-environment studies (Yan et al., 2000).

The low correlations of genotype yields between Hawassa and Koka, and the separation of the two sites in the GGE biplot, suggest that the two sites represent different target environments for tef breeding. Selection for broad adaptation across them may therefore be less efficient than selection for specific adaptation, and stability estimated from a single season should be confirmed over years before the two sites are treated as one mega-environment.

### 4.7. Implications for breeding and limitations of the study

Within sites, genotype yields under WW and WD conditions were only moderately correlated (r = 0.32–0.39), although GY was highly heritable in each regime. Using entry-mean heritabilities, the expected response in WD yield to selection under WW conditions is only about 32–39% of the response to direct selection under WD conditions (Falconer and Mackay, 1996), which supports screening under managed WD rather than under optimal conditions. Boni, Genete, DZ-01-146A and Mechare, which yielded above average under both moisture regimes at both sites, are therefore suitable parents for breeding tef for terminal-drought-prone areas. Moreover, at some drier sites, the germplasm accessions outyielded the improved genotypes and had higher YSI (Table S21). This suggests that the accessions have potential of terminal-drought tolerance.

Although the current study was conducted for a single season, it was conducted at two locations to increase its reliability. Hence, multi-year trials with soil-moisture monitoring are needed to confirm the genotype rankings and GEI reported here.

## 5. Conclusions

This study highlights the importance of assessing genetic variability for establishing effective breeding strategies, particularly for moisture-limited environments. The application of stress-tolerance and stability indices was also useful for discriminating among high-yielding and drought-tolerant genotypes. Boni, Genete and DZ-01-146A combined high yield with drought tolerance at both sites, and Genete, Mechare, DZ-01-146A and DZ-01-1825 combined high yield with stability across the four moisture environments, whereas Boni was the highest-yielding but a less stable genotype. The multi-trait stability index additionally selected Shewa Gemera, DZ-01-1132, Dabbi, Boni and Lakech as genotypes with desirable and stable performance across multiple traits. Traits combined high H^2^ with high GA under WD and should be selected directly under managed stress; SP and PBP were highly heritable but were not associated with GY under WD, whereas PH and PL were positively associated with GY at the drier site. The weak correlation of genotype yields between Hawassa and Koka indicates that the two sites should be treated as distinct target environments until multi-year data are available. Regular assessment of genetic variability, drought tolerance, and yield stability is important for monitoring genetic improvement, identifying promising traits and genotypes, and facilitating the utilization of drought-tolerant materials in breeding programs. Because this study covered one season at two sites, multi-year and multi-location trials with a broader range of genetic materials are needed to confirm these results; such studies would also provide greater insight into genotype × environment interactions and the relationships among environments, traits, and genotypes, thereby supporting more targeted drought-tolerance breeding.

### CRediT authorship contribution statement

BTG: Conceptualization, Data curation, Formal analysis, Investigation, Methodology, Software, Visualization, Writing – the first draft. KAA, ZT, AGR and JMF: Conceptualization, Methodology, Resources, Supervision, Writing – review and editing. TAS: Formal analysis, Writing – review and editing. GMM: Writing – review and editing. JMF: Funding acquisition.

## Acknowledgements

We gratefully acknowledge EIAR and UB for providing genetic materials. We sincerely thank Mr. Nigusu Hussein, Mr. Tilahun Shelmo and Mr. Mulualem Getachew for their support in data collection. We also acknowledge Hawassa University and the Hawassa National Maize Research Sub-Center for providing experimental land and the resources needed to conduct this research. EIAR is further acknowledged for granting long-term study leave to the first author.

## Data availability

The datasets generated for this study and the Supplementary Material can be found in https://figshare.com/s/480057a0e6de6c0b0d52

