## Supplementary Documents for "Genetic Variability, Drought Tolerance and Yield Stability of Tef [*Eragrostis tef* (Zucc.) Trotter] Genotypes Under Contrasting Moisture Conditions"

**Supplementary Material**

**Table S1.** Soil chemical properties of experimental sites

| site | Total Nitrogen  (%) | Phosphorus  (ppm) | Organic Carbon  (%) | Electrical Conductivity  (ms/m) | P^H^ |
| --- | --- | --- | --- | --- | --- |
| Hawassa | 0.19 | 15.65 | 2.24 | 2.70 | 7.06 |
| Koka | 0.22 | 18.19 | 2.55 | 2.17 | 7.06 |

**Table S2**. List of tef genotypes evaluated

| Entry | Genotype name | Common name | Type | Entry | Genotype name |  | Common name | Type |
| --- | --- | --- | --- | --- | --- | --- | --- | --- |
| 1 | DZ-01-1817 | DZ-01-1817 | Cultivar | 32 | DZ-Cr-387 RIL127 |  | Gemechis | Improved/Released |
| 2 | DZ-01-1132 | DZ-01-1132 | Cultivar | 33 | DZ-Cr-387 RIL273 |  | Lakech | Improved/Released |
| 3 | DZ-01-2054A | DZ-01-2054A | Cultivar | 34 | DZ-01-146 |  | Genete | Improved/Released |
| 4 | DZ-01-1825 | DZ-01-1825 | Cultivar | 35 | DZ-01-1281 |  | Gerado | Improved/Released |
| 5 | DZ-01-1573A | DZ-01-1573A | Cultivar | 36 | DZ-01-974 |  | Dukem | Improved/Released |
| 6 | DZ-01-147 | DZ-01-147 | Cultivar | 37 | DZ-Cr-428 |  | Mena | Improved/Released |
| 7 | DZ-01-446A | DZ-01-446A | Cultivar | 38 | DZ-01-2054 |  | Gola | Improved/Released |
| 8 | DZ-01-179 | DZ-01-179 | Cultivar | 39 | HO-Cr-136 |  | Amarach | Improved/Released |
| 9 | DZ-01-1556 | DZ-01-1556 | Cultivar | 40 | DZ-01-2423 |  | Dima | Improved/Released |
| 10 | DZ-01-196 | Magna | Improved/Released | 41 | DZ-Cr-358 |  | Ziquala | Improved/Released |
| 11 | DZ-01-58 | DZ-01-58 | Cultivar | 42 | DZ-Cr-255 |  | Gibe | Improved/Released |
| 12 | DZ-01-1868A | DZ-01-1868A | Cultivar | 43 | DZ-01-1285 |  | Koye | Improved/Released |
| 13 | Purpurea | Purpurea | Cultivar | 44 | DZ-01-1278 |  | Ambo Toke | Improved/Released |
| 14 | DZ-01-951 | DZ-01-951 | Cultivar | 45 | Mechare (Acc. 205953) |  | Mechare | Improved/Released |
| 15 | DZ-01-1539A | DZ-01-1539A | Cultivar | 46 | DZ-01-787 |  | Wellenkomi | Improved/Released |
| 16 | DZ-01-179A | DZ-01-179A | Cultivar | 47 | DZ-01-1868 |  | Yilmana | Improved/Released |
| 17 | DZ-01-1681A | DZ-01-1681A | Cultivar | 48 | PGRC/E 205396 |  | Ajora | Improved/Released |
| 18 | DZ-01-406 | DZ-01-406 | Cultivar | 49 | DZ-Cr-37 |  | Tsedey | Improved/Released |
| 19 | DZ-01-1167 | DZ-01-1167 | Cultivar | 50 | DZ-Cr-453-RIL120B |  | Bora | Improved/Released |
| 20 | Dabbi-T-1 | Dabbi | Cultivar | 51 | DZ-Cr-409 Sel 50D |  | Boset | Improved/Released |
| 21 | Rubicunda | Rubicunda | Cultivar | 52 | DZ-Cr-498 RIL 37 |  | Boni | Improved/Released |
| 22 | DZ-01-787A | DZ-01-787A | Cultivar | 53 | DZ-Cr-385 RIL295 |  | Simada | Improved/Released |
| 23 | DZ-01-199 | DZ-01-199 | Cultivar | 54 | DZ-01-1681 |  | Key Tena | Improved/Released |
| 24 | DZ-01-146A | DZ-01-146A | Cultivar | 55 | DZ-01-1821 |  | Zobel | Improved/Released |
| 25 | DZ-01-102 | DZ-01-102 | Cultivar | 56 | DZ-01-1880 |  | Guduru | Improved/Released |
| 26 | GA-10-3XDZ-01-99 RIL#121 | RIL 121 | Improved | 57 | Dz-Cr-459 RIL-104 |  | Takusa | Improved/Released |
| 27 | DZ-Cr-37X Kayemurri RIL#94 | RIL 94 | Improved | 58 | DZ-01-354 |  | Enatite | Improved/Released |
| 28 | Dtt2XDZ-01-196#160 | RIL 160 | Improved | 59 | Rosea |  | Rosea | Cultivar |
| 29 | DZ-Cr-37XKaymurri RIL#60 | RIL 60 | Improved | 60 | Shewa Gemera |  | Shewa Gemera | Cultivar |
| 30 | Dtt2XDZ-01-196RIL#135 | RIL 135 | Improved |  |  |  |  |  |
| 31 | DZ-Cr-82 | Melko | Improved/Released |  |  |  |  |  |

**Table S3.** Phenological data taken

| Parameter | Unit | Description |
| --- | --- | --- |
| Days to Heading (DH) | No. of Days | The number of days from emergence until the emergence of 50% of the tip of panicle from the flag leaf. |
| Days to Maturity (DM) | No. of Days | The number of days from emergence to physiological maturity where the plants changed from green to light yellow color. |

**Table S4**. Morphological data taken on individual plant basis

| Parameter | Unit | Description |
| --- | --- | --- |
| Number of Total Tillers (TT) | No. | The number tillers growing from single plants |
| Number of Effective Tillers (ET) | No. | The number of panicle-bearing tillers from single plants |
| Plant Height (PH) | cm | The height (length) measured from the base of the stem of the main tiller to the tip of the panicle |
| Panicle Length (PL) | cm | The length of panicle from the base to the tip of the primary panicle |
| Number of Spikelets per Main Panicle (SP) | No. | The number of spikelets on the panicle on the main shoot |
| Number of Primary Branch per Main Panicle (PBP) | No. | The number of primary branches that emerged from the rachis of the main panicle |

**Table S5**. Correlation among environments

| DH |  |  |  |  | DM |  |  |  | TT |  |  |  |
| --- | --- | --- | --- | --- | --- | --- | --- | --- | --- | --- | --- | --- |
| Environments | HH_WW | HW_WD | KO_WW | KO_WD | HH_WW | HW_WD | KO_WW | KO_WD | HH_WW | HW_WD | KO_WW | KO_WD |
| HH_WW | 1 | 0.99*** | 0.71ns | 0.94ns | 1 | 0.99*** | NA | 0.66ns | 1 | 0.67ns | 0.21ns | NA |
| HW_WD |  | 1 | 0.67ns | 0.85ns |  | 1 | NA | 0.67ns |  | 1 | 0.33ns | NA |
| KO_WW |  |  | 1 | 0.99*** |  |  | 1 | NA |  |  | 1 | NA |
| KO_WD |  |  |  | 1 |  |  |  | 1 |  |  |  | 1 |
| ET |  |  |  |  | PH |  |  |  | PL |  |  |  |
| Environments | HH_WW | HW_WD | KO_WW | KO_WD | HH_WW | HW_WD | KO_WW | KO_WD | HH_WW | HW_WD | KO_WW | KO_WD |
| HH_WW | 1 | 0.99*** | 0.23ns | NA | 1 | 0.88ns | 0.39ns | 0.42ns | 1 | 0.66ns | 0.61ns | 0.33ns |
| HW_WD |  | 1 | 0.75ns | NA |  | 1 | 0.41ns | 0.39ns |  | 1 | 0.61ns | 0.36ns |
| KO_WW |  |  | 1 | NA |  |  | 1 | 0.46ns |  |  | 1 | 0.51ns |
| KO_WD |  |  |  | 1 |  |  |  | 1 |  |  |  | 1 |
| PBP |  |  |  |  | SP |  |  |  | GY |  |  |  |
| Environments | HH_WW | HW_WD | KO_WW | KO_WD | HH_WW | HW_WD | KO_WW | KO_WD | HH_WW | HW_WD | KO_WW | KO_WD |
| HH_WW | 1 | 0.44ns | 0.48ns | 0.43ns | 1 | 0.28ns | 0.59ns | 0.54ns | 1 | 0.34ns | -0.10ns | 0.03ns |
| HW_WD |  | 1 | 0.32ns | 0.18ns |  | 1 | 0.36ns | 0.28ns |  | 1 | -0.11ns | 0.15ns |
| KO_WW |  |  | 1 | 0.44ns |  |  | 1 | 0.46ns |  |  | 1 | 0.40ns |
| KO_WD |  |  |  | 1 |  |  |  | 1 |  |  |  | 1 |

Where: DH: days to heading, DM: days to maturity, TT: total number of tillers, ET: effective number of tillers, PH: plant height, PL: panicle length, PBP: number of primary branch per main panicle, SP: number of spikelets per main panicle, GY: grain yield, HW_WW: Hawassa well-watered conditions, HW_WD: Hawassa water-deficit conditions, KO_WW: Koka well-watered conditions, and KO_WD: Koka water-deficit conditions. Note: Astrix (*) indicates significant difference, ns: non-significant difference and NA: not available.

**Table S6**. ANOVA table for combined environment alpha lattice design

| Source of Variation (SoV) | Degree of Freedom(df) | Sum Square (SS) | Mean Square (MS) | Expected Mean Square (ES) |
| --- | --- | --- | --- | --- |
| Genotype (G adj) | G-1 | SSG | SSG/dfG | σ^2^_E_ + $\left( \frac{K}{K+1} \right)$Rσ^2^_GE_ + $\left( \frac{K}{K+1} \right)$REσ^2^_G_ |
| Environment (E) | E-1 | SSE | SSE/dfE | σ^2^_E_ + Rσ^2^_GE_ +Gσ^2^_R_ +Kσ^2^_B_+ RGσ^2^_E_ |
| GXE | (G-1)(E-1) | SS_GE_ | SS_GE_/df_GE_ | σ^2^_E_ + $\left( \frac{K}{K+1} \right)$Rσ^2^_GE_ |
| Replication (Env) | E(R-1) | SSR | SSR/dfR | σ^2^_E_ + Kσ^2^_B_ + Gσ^2^_R_ |
| Block (Rep) | ER(K-1) | SSB | SSB/dfB | σ^2^_E_ + σ^2^_GE_ + σ^2^_G_ + Kσ^2^_B_ |
| Error | E(K-1)(RK-K-1) |  |  | σ^2^_E_ |

Where: SSG: sum square of genotype, SSE: sum square of environments, SS_GE_: sum square of genotype by environment interaction, SSR: sum square of replications. SSB: sum square of incomplete blocks, K: number of incomplete blocks, df: degree of freedom, σ^2^_E_: environmental variance, σ^2^_GE_: genotype by environment interaction variance, and σ^2^_G_: genotypic variance, σ^2^_B_: incomplete block variance

**Table S7**. ANOVA table for single environment alpha lattice design

| Source of Variation (SoV) | Degree of Freedom(df) | Sum Square (SS) | Mean Square (MS) | Expected Mean Square (ES) |
| --- | --- | --- | --- | --- |
| Genotype (G adj) | G-1 | SSG | SSG/dfG | σ^2^_E_ +$\left( \frac{K}{K+1} \right)$Rσ^2^_G_ |
| Replication (R) | R-1 | SSR | SSR/dfR | σ^2^_E_ + kσ^2^_B_ + Gσ^2^_R_ |
| Block (Rep) | R(K-1) | SSB | SSB/dfB | σ^2^_E_ + σ^2^_G_+kσ^2^_B_ |
| Error | (K-1)(RK-K-1) |  |  | σ^2^_E_ |

Where: SSG: sum square of genotype, SSR: sum square of replications. SSB: sum square of incomplete blocks, K: number of incomplete blocks, df: degree of freedom, σ^2^_E_: environmental variance, and σ^2^_G_: genotypic variance, σ^2^_B_: incomplete block variance

**Table S8** Combined mixed ANOVA conducted on 60 tef genotypes for phenological and agronomic traits in four environments

| Traits | Fixed Effects | Genotype | Environment | Genotype*Environment (GE) | Random Effects | Replication (Environment) | Block (Replication) | Error |
| --- | --- | --- | --- | --- | --- | --- | --- | --- |
| df |  | 59 | 3 | 177 |  | 8 | 48 |  |
| DH |  | 30.34*** | 325.95*** | 786.36* |  | 0.35 | 0.31 | 3.2 |
| DM |  | 11.20* | 3826.9*** | 4.50ns |  | 0.41 | 0.25 | 7.97 |
| TT |  | 5.18*** | 118.77*** | 2.75*** |  | 0.04 | 0.05 | 1.22 |
| ET |  | 5.88*** | 130.46*** | 2.78*** |  | 0.04 | 0.01 | 1.38 |
| PH |  | 339.20*** | 4070.80*** | 107.90*** |  | 1.11 | 0.01 | 12.55 |
| PL |  | 79.99*** | 310.54*** | 24.02*** |  | 0.55 | 0.25 | 5.38 |
| PBP |  | 35.90** | 49.88*** | 12.76*** |  | 0.29 | 0.57 | 2.44 |
| SP |  | 21379.50*** | 2562.70ns | 6946.50*** |  | 1769 | 133.4 | 1068.1 |
| GY |  | 0.54*** | 4.21*** | 0.37*** |  | 0.01 | 0.01 | 0.02 |

Where: DH: days to heading, DM: days to maturity, TT: number of total tillers, ET: number of effective tillers, PH: plant height, PL: panicle length, PBP: number of primary branches per main panicle, SP: number of spikelets per main panicle, and GY: grain yield. Note: Astrix (*) indicate significant difference.

**Table S9** Combined AMMI ANOVA conducted on 60 tef genotypes for phenological and agronomic traits in four environments

| GY |  |  |  |  |  | DH |  |  |  | DM | |  | | |
| --- | --- | --- | --- | --- | --- | --- | --- | --- | --- | --- | --- | --- | --- | --- |
|  | df | SS | MS | %VE | %GEI | SS | MS | %VE | %GEI | SS | MS | | %VE | %GEI |
| Environment | 3 | 97.05 | 32.35*** | 49.02 |  | 11358.49 | 3786.16*** | 80.34 |  | 51032.9 | 17010.96*** | | 97.09 |  |
| Genotype | 59 | 32.86 | 0.55*** | 16.63 |  | 1913.307 | 32.43*** | 13.53 |  | 680.811 | 11.54ns | | 1.29 |  |
| GEI | 177 | 68.1 | 0.38*** | 34.35 |  | 865.7437 | 4.89ns | 6.12 |  | 844.43 | 4.77ns | | 1.61 |  |
| PC1 | 61 | 38.31 | 0.63*** |  | 56.25 | 538.645 | 8.83*** |  | 64.21 | 475.94 | 7.8ns | |  | 55.52 |
| PC2 | 59 | 18.8 | 0.32*** |  | 27.58 | 189.1249 | 3.2ns |  | 22.54 | 211.57 | 3.58ns | |  | 24.68 |
| PC3 | 57 | 10.98 | 0.19*** |  | 16.16 | 111.1142 | 1.95ns |  | 13.24 | 169.66 | 2.97ns | |  | 19.79 |
| PC4 | 55 | 0 | 0 |  | 0 | 0 | 0 |  | 0 | 0 | 0 | |  | 0 |
| Residual | 240 | 4.62 | 0.01926 |  |  | 974.0796 | 4.05 |  |  | 2075.34 | 8.65 | |  |  |
| TT |  |  |  |  |  | ET |  |  |  | PH |  | |  |  |
|  | df | SS | MS | %VE | %GEI | SS | MS | %VE | %GEI | SS | MS | | %VE | %GEI |
| Environment | 3 | 1251.71 | 417.24*** | 59.99 |  | 1074.36 | 358.13*** | 55.66 |  | 76889.96 | 25629.98*** | | 65.95 |  |
| Genotype | 59 | 317.078 | 5.37*** | 15.19 |  | 353.42 | 5.99*** | 18.31 |  | 20344.67 | 344.82*** | | 17.45 |  |
| GEI | 177 | 517.51 | 2.92*** | 24.8 |  | 502.31 | 2.84*** | 26.02 |  | 19345.65 | 109.29*** | | 16.59 |  |
| PC1 | 61 | 261.73 | 4.29*** |  | 51.47 | 271.57 | 4.45*** |  | 54.22 | 12336.81 | 202.24*** | |  | 63.69 |
| PC2 | 59 | 158.57 | 2.68*** |  | 31.18 | 169.05 | 2.86*** |  | 33.75 | 6075 | 102.96*** | |  | 31.36 |
| PC3 | 57 | 88.12 | 1.55ns |  | 17.33 | 60.22 | 1.05ns |  | 12.02 | 956.42 | 16.77ns | |  | 4.94 |
| PC4 | 55 | 0 | 0 |  | 0 | 0 | 0 |  | 0 | 0 | 0 | |  | 0 |
| Residual | 240 | 315.21 | 1.31 |  |  | 341.07 | 1.42 |  |  | 3277.78 | 13.65 | |  |  |
| PL |  |  |  |  |  | PBP |  |  |  | SP |  | |  |  |
|  | df | SS | MS | %VE | %GEI | SS | MS | %VE | %GEI | SS | MS | | %VE | %GEI |
| Environment | 3 | 7128.67 | 2376.22*** | 43.28 |  | 1589.97 | 529.99*** | 24.76 |  | 781259 | 260419.67*** | | 22.3 |  |
| Genotype | 59 | 4949.19 | 83.88*** | 30.05 |  | 2211.39 | 37.48*** | 34.45 |  | 1338757 | 22690.79*** | | 38.21 |  |
| GEI | 177 | 4390.64 | 24.80*** | 26.66 |  | 2617.73 | 14.78*** | 40.78 |  | 1383288 | 7815.18*** | | 39.48 |  |
| PC1 | 61 | 1958.5 | 32.11*** |  | 44.58 | 1139.87 | 18.68*** |  | 45.02 | 669823 | 10980.70*** | |  | 50.85 |
| PC2 | 59 | 1756.91 | 29.77*** |  | 39.99 | 954.47 | 16.17*** |  | 37.69 | 336775 | 5708.05*** | |  | 25.57 |
| PC3 | 57 | 676.92 | 11.87*** |  | 15.41 | 437.76 | 7.68*** |  | 17.28 | 310415.1 | 5445.87*** | |  | 23.56 |
| PC4 | 55 | 0 | 0 |  | 0 | 0 | 0 |  | 0 | 0 | 0 | |  | 0 |
| Residual | 240 | 1486.31 | 6.19 |  |  | 802.08 | 3.34 |  |  | 711764 | 2965.68 | |  |  |

Where: DH: days to heading, DM: days to maturity, TT: number of total tillers, ET: number of effective tillers, PH: plant height, PL: panicle length, PBP: number of primary branches per main panicle, SP: number of spikelets per main panicle, GY: grain yield, SS: sums of square, MS: mean square, %VE: variation explained as sums of squares, %GEI: percent of genotype by environment sums of squares, and PC: principal component. Note: Astrix (*) indicate significant difference.

**Table S10** Individual ANOVA conducted on 60 tef genotypes for phenological and agronomic traits in four environments

| Hawassa Well-Watered | | | | | | | Hawassa Weter-Deficit | | | | | | | | |
| --- | --- | --- | --- | --- | --- | --- | --- | --- | --- | --- | --- | --- | --- | --- | --- |
| Traits | Fixed Effects | Genotype | Replication | Random Effects | Block (Replication) | Error | Traits | Fixed Effects | | Genotype | Replication | | Random Effects | Block (Replication) | Error |
| Df |  | 59 | 1 |  | 12 |  |  |  |  | 59 | 1 | |  | 12 |  |
| DH |  | 12.05*** | 0.59ns |  | 1.31*10-20 | 1.62 | DH |  |  | 13.49*** | 0.07ns | |  | 0.01 | 2.7 |
| DM |  | 8.08* | 8.58ns |  | 0.94 | 4.21 | DM |  |  | 3.65* | 0.67ns | |  | 0.21 | 1.93 |
| TT |  | 3.56*** | 4.74ns |  | 0.01 | 0.7 | TT |  |  | 1.82* | 0.94ns | |  | 0.13 | 1.12 |
| ET |  | 4.21*** | 2.31ns |  | 0.01 | 0.92 | ET |  |  | 1.64ns | 2.62ns | |  | 0.05 | 1.44 |
| PH |  | 59.11*** | 221.12* |  | 0.01 | 14.85 | PH |  |  | 69.41*** | 21.33ns | |  | 0.34 | 4.89 |
| PL |  | 17.86*** | 19.54ns |  | 1.15 | 7.94 | PL |  |  | 19.70** | 10.39ns | |  | 7.28*10^-21^ | 6.76 |
| PBP |  | 9.28*** | 5.90ns |  | 2.16 | 4.26 | PBP |  |  | 11.41*** | 2.94ns | |  | 0.08 | 1.81 |
| SP |  | 6225.00**** | 124498.00ns |  | 698 | 2901 | SP |  |  | 1831.70*** | 980.20ns | |  | 0.01 | 743 |
| GY |  | 0.61*** | 0.11ns |  | 0.01 | 0.02 | GY |  |  | 0.35*** | 0.04ns | |  | 0.01 | 0.02 |
| Koka Well-Watered | | | | | | | Koka Water-Deficit | | | | | | | | |
| Traits | Fixed Effects | Genotype | Replication | Random Effects | Block (Replication) | Error | Traits | Fixed Effects | Genotype | | | Replication | Random Effects | Block (Replication) | Error |
| DH |  | 9.26*** | 9.83* |  | 0.59 | 1.7 | DH |  | 9.38ns | | | 46.52ns |  | 0.83 | 6.72 |
| DM |  | 7.09ns | 54.21ns |  | 0.01 | 2.18 | DM |  | 4.84ns | | | 17.04ns |  | 0.77 | 3.17 |
| TT |  | 5.96*** | 9.64* |  | 0.01 | 0.42 | TT |  | 1.97ns | | | 0.49ns |  | 0.1 | 2.59 |
| ET |  | 6.15*** | 6.08* |  | 0.01 | 0.31 | ET |  | 1.66ns | | | 0.40ns |  | 0.01 | 2.79 |
| PH |  | 334.58*** | 29.97ns |  | 0.01 | 13.75 | PH |  | 161.73*** | | | 28.74ns |  | 0.01 | 16.42 |
| PL |  | 63.54*** | 90.15* |  | 0.03 | 2.63 | PL |  | 48.69*** | | | 4.16ns |  | 2.15*10^-15^ | 4.05 |
| PBP |  | 32.78*** | 61.55* |  | 0.01 | 1.39 | PBP |  | 21.36*** | | | 2.17ns |  | 0.01 | 2.27 |
| SP |  | 21205.20*** | 5238.60** |  | 13.99 | 191.07 | SP |  | 8731.20*** | | | 47.00ns |  | 0.01 | 320.2 |
| GY |  | 0.37*** | 0.38* |  | 0.01 | 0.01 | GY |  | 0.28*** | | | 0.01ns |  | 0.01 | 0.01 |

Where: DH: days to heading, DM: days to maturity, TT: number of total tillers, ET: number of effective tillers, PH: plant height, PL: panicle length, PBP: number of primary branches per main panicle, SP: number of spikelets per main panicle, and GY: grain yield. Note: Astrix (*) indicate significant difference and ns: non-significant.

**Table S11** Estimated marginal means (EMMs ± SE) of genotypes for phenological and agronomic traits of 60 tef genotypes in well-watered (WW) conditions in Hawassa

| SN | Genotype | DH | DM | TT | ET | PH | PL | PBP | SP | GY |
| --- | --- | --- | --- | --- | --- | --- | --- | --- | --- | --- |
| 1 | DZ-01-1817 | 47.5±0.93 | 104.04±1.57 | 8.20±0.61 | 6.32±0.70 | 93.67±2.82 | 32.77±2.13 | 32.77±2.13 | 258.85+41.26 | 1.72±0.12 |
| 2 | DZ-01-1132 | 48.5±0.93 | 104.89±1.57 | 8.57±0.61 | 8.07±0.69 | 97.60±2.81 | 36.6±2.13 | 36.60±2.13 | 299.24+41.45 | 1.92±0.12 |
| 3 | DZ-01-2054 | 46.5±0.93 | 102.32±1.57 | 11.90±0.61 | 11.30±0.70 | 94.30±2.82 | 36.64±2.13 | 36.64±2.13 | 316.71+41.26 | 1.35±0.12 |
| 4 | DZ-01-1825 | 45.00±0.93 | 100.61±1.57 | 7.50±0.61 | 6.25±0.70 | 98.00±2.82 | 34.25±2.13 | 34.25±2.13 | 262.88+41.26 | 2.34±0.12 |
| 5 | DZ-01-1573A | 49.50±0.93 | 106.08±1.56 | 7.925±0.61 | 6.17±0.70 | 100.05±2.82 | 32.87±2.13 | 32.87±2.13 | 468.2+41.25 | 1.42±0.12 |
| 6 | DZ-01-147 | 40.00+0.92 | 99.73±1.58 | 10.05±0.61 | 9.10±0.69 | 88.50±2.79 | 29.71±2.14 | 29.70±2.14 | 166.75+41.61 | 1.92±0.12 |
| 7 | DZ-01-446 | 46.50+0.93 | 100.95±1.56 | 12.80±0.61 | 11.65±0.70 | 89.15±2.82 | 32.36±2.13 | 32.36±2.13 | 362.45+41.25 | 1.77±0.12 |
| 8 | DZ-01-179 | 48.00±0.93 | 103.64±1.57 | 9.55±0.61 | 8.50±0.69 | 79.40±2.81 | 26.78±2.13 | 26.78±213 | 332.99+41.45 | 1.54±0.12 |
| 9 | DZ-01-1556 | 44.00±0.93 | 101.34±1.57 | 9.35±0.61 | 8.05±0.69 | 89.35±2.81 | 31.83±2.13 | 31.83±2.13 | 288.43+41.41 | 1.07±0.12 |
| 10 | DZ-01-196 | 42.00±0.93 | 99.35±1.56 | 10.20±0.62 | 9.05±0.70 | 85.70±2.82 | 28.14±212 | 28.14±2.12 | 240.01+41.06 | 1.64±0.12 |
| 11 | DZ-01-58 | 48.00±0.93 | 104.14±1.57 | 8.70±0.61 | 7.00±0.69 | 93.15±2.81 | 36.38±2.13 | 36.38±2.13 | 347.79+41.45 | 1.22±0.12 |
| 12 | DZ-01-1868A | 48.50±0.93 | 103.85±1.56 | 11.30±0.62 | 9.20±0.70 | 92.85±2.83 | 33.23±2.12 | 33.23±2.12 | 182.33+41.13 | 0.99±0.12 |
| 13 | Purpurea | 47.00±0.93 | 102.56±1.57 | 10.15±0.61 | 8.95±0.70 | 93.70±2.82 | 32.55±2.13 | 32.55±2.13 | 278.09+41.27 | 2.03±0.12 |
| 14 | DZ-01-951 | 48.50±0.93 | 104.82±1.56 | 8.57±0.61 | 8.07±0.70 | 97.60±2.81 | 36.72±2.13 | 36.72±2.13 | 286.06+41.25 | 1.92±0.12 |
| 15 | DZ-01-1539A | 45.00±0.92 | 101.73±1.58 | 10.25±0.61 | 8.75±0.69 | 75.70±2.79 | 25.45±2.14 | 25.45±2.14 | 189.25+41.61 | 1.92±0.12 |
| 16 | DZ-01-179A | 48.50±0.93 | 103.25±1.56 | 9.80±0.61 | 6.60±0.70 | 94.10±2.82 | 33.46±2.13 | 33.46±2.13 | 310.93+41.23 | 1.88±0.12 |
| 17 | DZ-01-1681A | 49.50±0.92 | 106.16±1.58 | 7.92±0.61 | 6.17±0.69 | 100.05±2.79 | 33.71±2.14 | 33.71±2.14 | 463.06+41.59 | 1.42±0.12 |
| 18 | DZ-01-406 | 48.75±0.93 | 103.11±1.57 | 9.53±0.61 | 7.82±0.70 | 95.42±2.82 | 36.45±2.13 | 36.45±2.13 | 323.54+41.26 | 1.76±0.12 |
| 19 | DZ-01-1167 | 44.50±0.93 | 99.35±1.56 | 8.85±0.61 | 6.35±0.70 | 97.85±2.81 | 36.33±2.13 | 36.33±2.13 | 284.87+41.25 | 2.36±0.12 |
| 20 | Dabbi | 48.00±0.93 | 98.45±1.56 | 13.50±0.62 | 11.95±0.70 | 88.00±2.83 | 33.93±2.12 | 33.93±2.12 | 251.03+41.03 | 2.34±0.12 |
|  | Mean | 46.69 | 102.89 | 9.69 | 8.06 | 90.89 | 33.40 | 21.17 | 292.37 | 1.89 |
|  | Max | 50.00 | 108.51 | 13.50 | 11.95 | 105.40 | 42.73 | 26.43 | 468.20 | 3.59 |
|  | Min | 40.00 | 98.45 | 6.75 | 4.40 | 75.70 | 25.45 | 16.13 | 165.85 | 0.88 |
|  | CV (%) | 2.73 | 1.99 | 8.57 | 11.78 | 4.21 | 8.44 | 9.73 | 18.42 | 8.48 |
|  | Tukey’s CD Max | 5.73 | 9.63 | 3.77 | 4.31 | 17.29 | 13.08 | 9.90 | 252.61 | 0.72 |
|  | Tukey’s CD Min | 5.62 | 9.23 | 3.70 | 4.23 | 16.78 | 12.63 | 8.99 | 234.75 | 0.71 |
| Where: Max: maximum, Min: minimum, CV: coefficient of variance, and CD: critical difference | | | | | | |  |  |  |  |
| **Table S11 continued** | | |  |  |  |  |  |  |  |  |
| 21 | Rubicunda | 50.00±0.93 | 100.06±1.57 | 11.90±0.61 | 10.15±0.70 | 92.00±2.82 | 34.45±2.13 | 34.45±2.13 | 283.99+41.27 | 2.11±0.12 |
| 22 | DZ-01-787A | 49.00±0.93 | 103.89±1.57 | 7.25±0.61 | 6.35±0.70 | 102.45±2.81 | 40.13±2.13 | 40.13±2.13 | 306.09+41.26 | 1.71±0.12 |
| 23 | DZ-01-199 | 44.50±0.93 | 99.59±1.56 | 8.30±0.61 | 7.10±0.70 | 97.00±2.82 | 36.36±2.13 | 36.36±2.13 | 288.62+41.23 | 3.59±0.12 |
| 24 | DZ-01-146A | 40.50±0.92 | 99.23±1.58 | 8.05±0.61 | 7.15±0.69 | 88.00±2.79 | 27.25±2.14 | 27.25±2.14 | 165.85+41.61 | 1.56±0.12 |
| 25 | DZ-01-102 | 46.50±0.93 | 102.28±1.57 | 9.80±0.61 | 8.30±0.70 | 84.50±2.82 | 31.35±2.13 | 31.35±2.13 | 208.42+41.26 | 1.35±0.12 |
| 26 | RIL 121 | 48.00±0.92 | 104.05±1.58 | 9.25±0.61 | 7.65±0.69 | 92.40±2.79 | 36.16±2.14 | 36.16±2.14 | 362.57+41.59 | 1.71±0.12 |
| 27 | RIL 94 | 45.00±0.93 | 100.54±1.57 | 10.25±0.61 | 8.35±0.70 | 90.60±2.82 | 37.00±2.13 | 37.00±2.13 | 212.15+41.26 | 2.47±0.12 |
| 28 | RIL160 | 50.00±0.93 | 103.55±1.56 | 7.55±0.62 | 6.20±0.70 | 93.50±2.83 | 26.88±2.12 | 26.88±2.12 | 320.18+41.12 | 1.41±0.12 |
| 29 | RIL 60 | 43.50±0.93 | 102.32±1.56 | 10.26±0.61 | 8.93±0.70 | 91.80±2.82 | 35.78±2.13 | 35.78±2.13 | 246.78+41.25 | 2.70±0.12 |
| 30 | RIL 135 | 49.50±0.93 | 106.42±1.57 | 6.75±0.61 | 4.40±0.70 | 91.50±2.82 | 34.95±2.13 | 34.95±2.13 | 324.72+41.28 | 1.21±0.12 |
| 31 | Melko | 48.25±0.93 | 103.11±1.57 | 10.72±0.61 | 8.92±0.69 | 90.65±2.81 | 35.59±2.13 | 35.59±2.13 | 357.87+41.41 | 1.73±0.12 |
| 32 | Gemechis | 46.50±0.93 | 104.59±1.56 | 10.30±0.62 | 8.90±0.70 | 98.25±2.83 | 34.56±2.12 | 34.56±2.12 | 354.97+41.12 | 2.36±0.12 |
| 33 | Lakech | 49.00±0.93 | 105.86±1.57 | 10.85±0.61 | 7.70±0.69 | 83.30±2.81 | 31.44±2.13 | 31.44±2.13 | 367.57+41.41 | 1.39±0.12 |
| 34 | Genete | 49.00±0.92 | 104.16±1.58 | 11.00±0.61 | 10.05±0.69 | 90.75±2.79 | 34.11±2.13 | 34.11±2.14 | 245.56+41.59 | 2.01±0.12 |
| 35 | Gerado | 47.50±0.92 | 104.05±1.58 | 9.20±0.61 | 6.05±0.69 | 85.75±2.79 | 32.96±2.14 | 32.96±2.14 | 385.47+41.59 | 1.92±0.12 |
| 36 | Dukem | 43.50±0.93 | 100.07±1.56 | 10.90±0.61 | 9.60±0.70 | 85.55±2.82 | 30.59±2.13 | 30.59±2.13 | 356.21+41.25 | 1.66±0.12 |
| 37 | Mena | 44.50±0.93 | 103.45±1.56 | 10.05±0.61 | 8.25±0.70 | 81.85±2.82 | 30.36±2.13 | 30.36±2.13 | 240.55+41.25 | 2.47±0.12 |
| 38 | Gola | 49.50±0.93 | 105.86±1.57 | 10.55±0.61 | 6.95±0.69 | 84.50±2.81 | 30.54±2.13 | 30.54±2.13 | 311.07+41.41 | 2.03±0.12 |
| 39 | Amarach | 45.50±0.92 | 104.55±1.58 | 10.20±0.61 | 9.00±0.69 | 93.55±2.79 | 32.01±2.14 | 32.02±2.14 | 306.17+41.59 | 2.47±0.12 |
| 40 | Dima | 46.00±0.93 | 103.35±1.56 | 8.65±0.61 | 7.80±0.70 | 91.50±2.82 | 35.83±2.13 | 35.83±2.13 | 246.97+41.25 | 1.85±0.12 |
|  | Mean | 46.69 | 102.89 | 9.69 | 8.06 | 90.89 | 33.40 | 21.17 | 292.37 | 1.89 |
|  | Max | 50.00 | 108.51 | 13.50 | 11.95 | 105.40 | 42.73 | 26.43 | 468.20 | 3.59 |
|  | Min | 40.00 | 98.45 | 6.75 | 4.40 | 75.70 | 25.45 | 16.13 | 165.85 | 0.88 |
|  | CV (%) | 2.73 | 1.99 | 8.57 | 11.78 | 4.21 | 8.44 | 9.73 | 18.42 | 8.48 |
|  | Tukey’s CD Max | 5.73 | 9.63 | 3.77 | 4.31 | 17.29 | 13.08 | 9.90 | 252.61 | 0.72 |
|  | Tukey’s CD Min | 5.62 | 9.23 | 3.70 | 4.23 | 16.78 | 12.63 | 8.99 | 234.75 | 0.71 |
| Where: Max: maximum, Min: minimum, CV: coefficient of variance, and CD: critical difference | | | | | | | |  |  |  |
| **Table S11 continued** | | |  |  |  |  |  |  |  |  |
| 41 | Ziquala | 47.00±0.92 | 101.73±1.58 | 9.70±0.61 | 8.95±0.69 | 88.50±2.79 | 33.51±2.14 | 33.51±2.14 | 298.85+41.61 | 2.57±0.12 |
| 42 | Gibe | 48.50±0.93 | 105.42±1.57 | 10.00±0.61 | 7.95±0.70 | 89.10±282 | 35.71±2.13 | 35.71±2.13 | 352.12+41.28 | 1.05±0.12 |
| 43 | Koye | 44.50±0.93 | 100.49±1.56 | 11.05±0.62 | 9.40±0.70 | 88.20±2.83 | 34.45±2.12 | 34.45±2.12 | 353.52+41.10 | 2.45±0.12 |
| 44 | Ambo Toke | 48.50±0.93 | 102.84±1.57 | 7.40±0.61 | 5.85±0.69 | 105.40±2.81 | 42.73±2.13 | 42.73±2.13 | 259.63+41.41 | 2.38±0.12 |
| 45 | Mechare | 42.00±0.93 | 102.08±1.56 | 10.80±0.62 | 6.92±0.70 | 94.35±2.83 | 36.30±2.12 | 36.30±2.12 | 245.52+41.08 | 2.85±0.12 |
| 46 | Wellenkomi | 47.50±0.92 | 103.66±1.58 | 8.20±0.61 | 6.32±0.69 | 93.67±2.79 | 33.23±2.14 | 33.23±2.14 | 219.66+41.59 | 1.72±0.12 |
| 47 | Yilmana | 48.25±0.93 | 101.83±1.56 | 10.72±0.61 | 8.92±0.70 | 90.65±2.82 | 34.83±2.13 | 34.83±2.13 | 351.60+41.25 | 1.73±0.12 |
| 48 | Ajora | 45.99±0.93 | 102.75±1.56 | 9.25±0.61 | 7.05±0.70 | 94.09±2.82 | 35.32±2.13 | 35.32±2.13 | 241.03+41.23 | 2.09±0.12 |
| 49 | Tsedey | 48.75±0.93 | 103.09±1.56 | 9.52±0.61 | 7.87±0.70 | 95.425±2.82 | 35.82±2.13 | 35.82±2.13 | 332.86+41.23 | 1.76±0.12 |
| 50 | Bora | 48.00±0.93 | 103.15±1.56 | 10.90±0.62 | 9.75±0.70 | 88.40±2.83 | 32.22±2.12 | 32.22±2.12 | 232.68+41.09 | 2.89±0.12 |
| 51 | Boset | 44.00±0.93 | 103.39±1.57 | 9.65±0.61 | 8.80±0.70 | 84.55±2.82 | 33.23±2.13 | 33.23±2.13 | 204.69+41.26 | 2.55±0.12 |
| 52 | Boni | 43.50±0.93 | 101.34±1.57 | 9.45±0.61 | 8.30±0.69 | 87.25±2.81 | 35.33±2.3 | 35.33±2.13 | 279.93+41.41 | 3.18±0.12 |
| 53 | Simada | 50.00±0.93 | 108.51±1.56 | 11.30±0.62 | 8.20±0.70 | 85.00±2.83 | 31.89±2.12 | 31.89±2.12 | 326.74+41.08 | 0.88±0.12 |
| 54 | Key Tena | 41.50±0.93 | 99.04±1.56 | 10.35±0.61 | 8.85±0.70 | 85.95±2.81 | 32.89±2.13 | 32.89±2.13 | 292.51+41.25 | 2.03±0.12 |
| 55 | Zobel | 47.50±0.93 | 104.28±1.57 | 8.05±0.61 | 7.00±0.70 | 84.00±2.82 | 32.20±2.13 | 32.20±2.13 | 270.52+41.26 | 1.88±0.12 |
| 56 | Guduru | 49.00±0.93 | 106.82±1.57 | 9.40±0.61 | 6.40±0.70 | 93.65±2.81 | 32.24±2.13 | 32.24±2.13 | 334.51+41.26 | 1.14±0.12 |
| 57 | Takusa | 46.50±0.93 | 101.82±1.56 | 10.05±0.61 | 9.30±0.70 | 83.90±2.82 | 28.98±2.13 | 28.98±2.13 | 307.28+41.25 | 0.91±0.12 |
| 58 | Enatite | 49.50±0.93 | 104.04±1.56 | 10.65±0.61 | 8.00±0.70 | 87.70±2.82 | 31.84±2.13 | 31.84±2.13 | 302.51+41.25 | 1.85±0.12 |
| 59 | Rosea | 48.00±0.92 | 103.55±1.58 | 8.20±0.61 | 7.75±0.69 | 93.20±2.79 | 34.56±2.14 | 34.56±2.14 | 339.47+41.59 | 1.33±0.12 |
| 60 | Shewa Gemera | 43.50±0.92 | 102.16±1.58 | 10.10±0.61 | 9.05±0.69 | 87.00±2.79 | 28.15±2.14 | 28.15±2.14 | 191.26+41.59 | 1.71±0.12 |
|  | Mean | 46.69 | 102.89 | 9.69 | 8.06 | 90.89 | 33.40 | 21.17 | 292.37 | 1.89 |
|  | Max | 50.00 | 108.51 | 13.50 | 11.95 | 105.40 | 42.73 | 26.43 | 468.20 | 3.59 |
|  | Min | 40.00 | 98.45 | 6.75 | 4.40 | 75.70 | 25.45 | 16.13 | 165.85 | 0.88 |
|  | CV (%) | 2.73 | 1.99 | 8.57 | 11.78 | 4.21 | 8.44 | 9.73 | 18.42 | 8.48 |
|  | Tukey’s CD Max | 5.73 | 9.63 | 3.77 | 4.31 | 17.29 | 13.08 | 9.90 | 252.61 | 0.72 |
|  | Tukey’s CD Min | 5.62 | 9.23 | 3.70 | 4.23 | 16.78 | 12.63 | 8.99 | 234.75 | 0.71 |
| Where: Max: maximum, Min: minimum, CV: coefficient of variance, and CD: critical difference | | | | | |  |  |  |  |  |

**Table S12** Estimated marginal means (EMMs ± SE) of genotypes for phenological and agronomic traits of 60 tef genotypes in water-deficit (WD) conditions in Hawassa

| SN | Genotype | | | DH | | DM | | TT | | ET | | | PH | | PL | | PBP | | SP | | GY |
| --- | --- | --- | --- | --- | --- | --- | --- | --- | --- | --- | --- | --- | --- | --- | --- | --- | --- | --- | --- | --- | --- |
| 1 | DZ-01-1817 | | | 46.00+1.20 | | 95.65+1.04 | | 8.63+0.79 | | 7.09+0.88 | | | 89.69+1.65 | | 35.80+1.90 | | 21.53+0.99 | | 307.60+19.93 | | 0.91+0.12 |
| 2 | DZ-01-1132 | | | 47.00+1.22 | | 95.12+1.04 | | 8.51+0.79 | | 7.45+0.88 | | | 86.44+1.65 | | 35.15+1.90 | | 34.12+0.99 | | 404.10+19.93 | | 1.60+0.12 |
| 3 | DZ-01-2054 | | | 47.50+1.21 | | 96.12+1.04 | | 8.65+0.79 | | 6.55+0.88 | | | 85.23+1.65 | | 37.50+1.91 | | 21.49+0.99 | | 300.80+20.01 | | 0.63+0.12 |
| 4 | DZ-01-1825 | | | 48.00+1.19 | | 96.10+1.04 | | 6.67+0.79 | | 5.19+0.88 | | | 85.73+1.65 | | 30.65+1.89 | | 20.88+0.99 | | 325.60+19.95 | | 0.48+0.12 |
| 5 | DZ-01-1573A | | | 50.50+1.19 | | 97.01+1.04 | | 6.77+0.79 | | 5.49+0.88 | | | 88.13+1.65 | | 39.25+1.89 | | 28.94+0.99 | | 392.00+19.85 | | 1.01+0.12 |
| 6 | DZ-01-147 | | | 41.50+1.20 | | 92.88+1.04 | | 7.69+0.79 | | 7.16+0.88 | | | 72.92+1.65 | | 29.55+1.90 | | 22.96+0.99 | | 369.10+19.93 | | 0.65+0.12 |
| 7 | DZ-01-446 | | | 49.50+1.20 | | 94.46+1.04 | | 8.78+0.79 | | 7.39+0.88 | | | 84.12+1.65 | | 33.30+1.90 | | 20.11+0.99 | | 278.20+19.93 | | 0.80+0.12 |
| 8 | DZ-01-179 | | | 47.00+1.19 | | 93.92+1.04 | | 9.26+0.80 | | 8.45+0.88 | | | 72.06+1.65 | | 28.00+1.88 | | 22.65+0.99 | | 200.40+19.76 | | 0.97+0.12 |
| 9 | DZ-01-1556 | | | 41.50+1.19 | | 91.94+1.04 | | 7.88+0.80 | | 6.49+0.88 | | | 78.95+1.65 | | 30.50+1.88 | | 19.89+0.99 | | 233.20+19.76 | | 0.55+0.12 |
| 10 | DZ-01-196 | | | 43.50+1.21 | | 90.93+1.04 | | 9.39+0.79 | | 8.55+0.88 | | | 71.00+1.65 | | 27.00+1.91 | | 24.03+0.99 | | 256.20+20.01 | | 1.14+0.12 |
| 11 | DZ-01-58 | | | 49.50+1.20 | | 95.64+1.04 | | 8.13+0.79 | | 6.93+0.88 | | | 79.91+1.65 | | 33.65+1.90 | | 24.23+0.99 | | 406.30+19.93 | | 0.97+0.12 |
| 12 | DZ-01-1868A | | | 50.50+1.19 | | 94.94+1.04 | | 8.03+0.80 | | 6.39+0.88 | | | 79.53+1.65 | | 27.50+1.88 | | 21.39+0.99 | | 245.20+19.76 | | 0.51+0.12 |
| 13 | Purpurea | | | 48.50+1.20 | | 96.62+1.04 | | 7.06+0.79 | | 6.05+0.88 | | | 80.19+1.65 | | 28.80+1.90 | | 24.36+0.99 | | 305.70+19.93 | | 0.59+0.12 |
| 14 | DZ-01-951 | | | 49.00+1.20 | | 96.88+1.04 | | 7.99+0.79 | | 6.76+0.88 | | | 90.32+1.65 | | 32.15+1.91 | | 29.16+0.99 | | 385.00+19.93 | | 1.54+0.12 |
| 15 | DZ-01-1539A | | | 45.50+1.20 | | 94.25+1.04 | | 9.15+0.79 | | 8.19+0.88 | | | 71.92+1.65 | | 29.00+1.90 | | 20.61+0.99 | | 244.70+19.93 | | 1.63+0.12 |
| 16 | DZ-01-179A | | | 48.50+1.20 | | 95.53+1.04 | | 7.87+0.79 | | 7.56+0.88 | | | 86.35+1.65 | | 39.45+1.90 | | 23.05+0.99 | | 414.20+19.93 | | 1.37+0.12 |
| 17 | DZ-01-1681A | | | 51.00+1.20 | | 97.35+1.04 | | 7.48+0.79 | | 5.73+0.88 | | | 82.32+1.65 | | 34.45+1.90 | | 29.41+0.99 | | 378.70+19.93 | | 0.88+0.12 |
| 18 | DZ-01-406 | | | 49.50+1.19 | | 97.17+1.04 | | 7.41+0.79 | | 6.25+0.88 | | | 86.89+1.65 | | 38.25+1.89 | | 23.99+0.99 | | 298.70+19.85 | | 0.97+0.12 |
| 19 | DZ-01-1167 | | | 47.00+1.19 | | 94.58+1.04 | | 6.28+0.79 | | 5.87+0.88 | | | 84.46+1.65 | | 35.90+1.89 | | 23.85+0.99 | | 296.10+19.85 | | 1.05+0.12 |
| 20 | Dabbi | | | 47.00+1.21 | | 95.41+1.04 | | 9.11+0.79 | | 7.38+0.88 | | | 82.95+1.65 | | 33.2+1.90 | | 23.23+0.99 | | 317.50+19.93 | | 0.72+0.12 |
|  | Mean | | | 47.23 | | 95.22 | | 7.88 | | 6.72 | | | 81.92 | | 33.15 | | 22.91 | | 300.01 | | 1.00 |
|  | Max | | | 51.50 | | 97.52 | | 10.74 | | 9.17 | | | 96.03 | | 39.45 | | 34.12 | | 414.20 | | 2.30 |
|  | Min | | | 41.50 | | 90.93 | | 5.74 | | 4.80 | | | 68.84 | | 26.90 | | 18.59 | | 200.40 | | 0.46 |
|  | CV (%) | | | 3.47 | | 1.45 | | 13.45 | | 17.86 | | | 2.70 | | 7.85 | | 5.88 | | 9.09 | | 16.01 |
|  | Tukey’s CD Max | | | 7.40 | | 6.39 | | 4.89 | | 5.45 | | | 10.10 | | 11.72 | | 6.12 | | 122.82 | | 0.74 |
|  | Tukey’s CD Min | | | 7.16 | | 6.05 | | 4.63 | | 5.32 | | | 6.63 | | 11.32 | | 5.86 | | 118.72 | | 0.71 |
| Where: Max: maximum, Min: minimum, CV: coefficient of variance, and CD: critical difference | | | | | | | | | | | | | | |  | |  | |  | |  |
| **Table S12 continued** | | | | | |  | |  | |  | | |  | |  | |  | |  | |  |
| 21 | Rubicunda | | | 51.50+1.19 | | 93.65+1.04 | | 8.79+0.79 | | 8.26+0.88 | | | 84.34+1.65 | | 35.50+1.89 | | 21.69+0.99 | | 241.40+19.85 | | 1.03+0.12 |
| 22 | DZ-01-787A | | | 50.00+1.21 | | 96.21+1.04 | | 6.59+0.79 | | 4.95+0.88 | | | 92.18+1.65 | | 33.70+1.91 | | 24.23+0.99 | | 304.30+20.01 | | 0.67+0.12 |
| 23 | DZ-01-199 | | | 45.50+1.19 | | 95.10+1.04 | | 7.77+0.79 | | 7.29+0.88 | | | 80.83+1.65 | | 27.40+1.89 | | 21.43+0.99 | | 303.70+19.85 | | 1.26+0.12 |
| 24 | DZ-01-146A | | | 41.50+1.19 | | 94.42+1.04 | | 7.96+0.80 | | 6.85+0.88 | | | 76.06+1.65 | | 30.75+1.88 | | 20.49+0.99 | | 376.60+19.76 | | 1.22+0.12 |
| 25 | DZ-01-102 | | | 48.00+1.20 | | 94.25+1.04 | | 8.35+0.79 | | 7.32+0.88 | | | 85.66+1.65 | | 33.15+1.90 | | 24.31+0.99 | | 256.40+19.93 | | 1.18+0.12 |
| 26 | RIL 121 | | | 49.50+1.19 | | 93.65+1.04 | | 7.95+0.79 | | 6.76+0.88 | | | 83.19+1.65 | | 35.80+1.89 | | 23.49+0.99 | | 222.90+19.85 | | 0.88+0.12 |
| 27 | RIL 94 | | | 44.50+1.19 | | 94.10+1.04 | | 6.27+0.79 | | 5.69+0.88 | | | 83.08+1.65 | | 37.90+1.89 | | 20.93+0.99 | | 326.50+19.85 | | 1.26+0.12 |
| 28 | RIL160 | | | 50.00+1.21 | | 95.65+1.04 | | 7.28+0.79 | | 6.24+0.88 | | | 85.59+1.65 | | 33.25+1.90 | | 22.18+0.99 | | 283.10+19.93 | | 1.12+0.12 |
| 29 | RIL 60 | | | 45.50+1.20 | | 96.00+1.04 | | 6.71+0.79 | | 5.93+0.88 | | | 81.26+1.65 | | 36.15+1.90 | | 20.41+0.99 | | 310.40+19.93 | | 0.82+0.12 |
| 30 | RIL 135 | | | 47.00+1.19 | | 96.65+1.04 | | 5.74+0.79 | | 5.11+0.88 | | | 80.09+1.65 | | 31.50+1.89 | | 23.64+0.99 | | 351.10+19.93 | | 0.67+0.12 |
| 31 | Melko | | | 46.00+1.19 | | 97.01+1.04 | | 10.02+0.79 | | 7.14+0.88 | | | 87.73+1.65 | | 33.90+1.89 | | 21.59+0.99 | | 290.00+19.85 | | 0.76+0.12 |
| 32 | Gemechis | | | 44.50+1.20 | | 94.69+1.04 | | 6.79+0.79 | | 6.27+0.88 | | | 90.79+1.65 | | 35.00+1.90 | | 23.69+0.99 | | 309.00+19.93 | | 2.30+0.12 |
| 33 | Lakech | | | 49.50+1.19 | | 95.44+1.04 | | 7.53+0.80 | | 6.15+0.88 | | | 79.23+1.65 | | 33.00+1.88 | | 21.34+0.99 | | 281.60+19.76 | | 0.86+0.12 |
| 34 | Genete | | | 47.50+1.21 | | 94.51+1.04 | | 9.34+0.79 | | 8.09+0.88 | | | 86.24+1.65 | | 32.90+1.91 | | 22.56+0.99 | | 297.30+20.01 | | 1.79+0.12 |
| 35 | Gerado | | | 48.00+1.19 | | 95.01+1.04 | | 7.92+0.79 | | 7.34+0.88 | | | 78.23+1.65 | | 38.15+1.89 | | 18.59+0.99 | | 201.20+19.85 | | 1.75+0.12 |
| 36 | Dukem | | | 42.00+1.19 | | 94.67+1.04 | | 7.95+0.79 | | 6.75+0.88 | | | 75.14+1.65 | | 33.70+1.89 | | 23.94+0.99 | | 336.40+19.93 | | 1.54+0.12 |
| 37 | Mena | | | 45.00+1.20 | | 96.49+1.04 | | 8.78+0.79 | | 7.42+0.88 | | | 68.84+1.65 | | 29.30+1.90 | | 22.81+0.99 | | 260.00+19.93 | | 0.72+0.12 |
| 38 | Gola | | | 49.00+1.20 | | 96.03+1.04 | | 7.07+0.79 | | 6.01+0.88 | | | 72.85+1.65 | | 32.40+1.90 | | 23.39+0.99 | | 311.00+19.93 | | 1.49+0.12 |
| 39 | Amarach | | | 46.50+1.19 | | 92.90+1.04 | | 9.41+0.79 | | 7.86+0.88 | | | 85.58+1.65 | | 37.50+1.89 | | 21.28+0.99 | | 288.90+19.85 | | 0.55+0.12 |
| 40 | Dima | | | 46.00+1.21 | | 94.69+1.04 | | 10.74+0.79 | | 9.17+0.88 | | | 87.99+1.65 | | 35.80+1.90 | | 20.89+0.99 | | 267.00+19.93 | | 0.91+0.12 |
|  | Mean | | | 47.23 | | 95.22 | | 7.88 | | 6.72 | | | 81.92 | | 33.15 | | 22.91 | | 300.01 | | 1.00 |
|  | Max | | | 51.50 | | 97.52 | | 10.74 | | 9.17 | | | 96.03 | | 39.45 | | 34.12 | | 414.20 | | 2.30 |
|  | Min | | | 41.50 | | 90.93 | | 5.74 | | 4.80 | | | 68.84 | | 26.90 | | 18.59 | | 200.40 | | 0.46 |
|  | CV (%) | | | 3.47 | | 1.45 | | 13.45 | | 17.86 | | | 2.70 | | 7.85 | | 5.88 | | 9.09 | | 16.01 |
|  | Tukey’s CD Max | | | 7.40 | | 6.39 | | 4.89 | | 5.45 | | | 10.10 | | 11.72 | | 6.12 | | 122.82 | | 0.74 |
|  | Tukey’s CD Min | | | 7.16 | | 6.05 | | 4.63 | | 5.32 | | | 6.63 | | 11.32 | | 5.86 | | 118.72 | | 0.71 |
| Where: Max: maximum, Min: minimum, CV: coefficient of variance, and CD: critical difference | | | | | | | | | | | | | | | | |  | |  | |  |
| **Table S12 continued** | | | | | |  | |  | |  | | |  | |  | |  | |  | |  |
| 41 | Ziquala | | | 45.50+1.19 | | 97.17+1.04 | | 7.95+0.79 | | 6.11+0.88 | | | 81.44+1.65 | | 34.85+1.89 | | 21.99+0.99 | | 285.00+19.85 | | 1.03+0.12 |
| 42 | Gibe | | | 48.50+1.20 | | 95.99+1.04 | | 6.44+0.79 | | 5.32+0.88 | | | 85.04+1.65 | | 37.55+1.90 | | 22.61+0.99 | | 283.50+19.93 | | 0.61+0.12 |
| 43 | Koye | | | 45.00+1.19 | | 94.08+1.04 | | 6.58+0.79 | | 6.27+0.88 | | | 80.95+1.65 | | 30.15+1.89 | | 22.95+0.99 | | 299.30+19.85 | | 0.73+0.12 |
| 44 | Ambo Toke | | | 49.00+1.19 | | 95.94+1.04 | | 6.28+0.80 | | 4.80+0.88 | | | 96.03+1.65 | | 33.30+1.88 | | 23.14+0.99 | | 324.60+19.76 | | 0.72+0.12 |
| 45 | Mechare | | | 43.50+1.20 | | 95.91+1.04 | | 9.01+0.79 | | 7.68+0.88 | | | 87.90+1.65 | | 33.34+1.90 | | 20.27+0.99 | | 268.50+19.93 | | 0.84+0.12 |
| 46 | Wellenkomi | | | 48.00+1.21 | | 93.23+1.04 | | 8.17+0.79 | | 5.45+0.88 | | | 90.73+1.65 | | 35.35+1.91 | | 21.48+0.99 | | 291.40+20.01 | | 0.88+0.12 |
| 47 | Yilmana | | | 51.00+1.21 | | 95.76+1.04 | | 7.93+0.79 | | 6.89+0.88 | | | 89.78+1.65 | | 32.60+1.90 | | 23.37+0.99 | | 327.70+19.93 | | 0.82+0.12 |
| 48 | Ajora | | | 45.50+1.19 | | 94.90+1.04 | | 8.01+0.79 | | 6.86+0.88 | | | 84.04+1.65 | | 33.75+1.89 | | 23.88+0.99 | | 261.99+19.85 | | 0.55+0.12 |
| 49 | Tsedey | | | 50.00+1.20 | | 96.00+1.04 | | 8.06+0.79 | | 6.88+0.88 | | | 82.66+1.65 | | 37.50+1.90 | | 23.06+0.99 | | 302.30+19.93 | | 0.84+0.12 |
| 50 | Bora | | | 51.00+1.21 | | 96.41+1.04 | | 8.35+0.79 | | 7.20+0.88 | | | 81.37+1.65 | | 32.9+1.91 | | 23.31+0.99 | | 245.40+20.01 | | 0.59+0.12 |
| 51 | Boset | | | 45.00+1.21 | | 94.85+1.04 | | 8.53+0.79 | | 7.17+0.88 | | | 75.12+1.65 | | 32.55+1.90 | | 21.16+0.99 | | 345.00+19.93 | | 2.26+0.12 |
| 52 | Boni | | | 46.00+1.20 | | 93.76+1.04 | | 6.88+0.79 | | 6.39+0.88 | | | 76.98+1.65 | | 32.35+1.90 | | 23.63+0.99 | | 295.50+19.93 | | 2.07+0.12 |
| 53 | Simada | | | 51.00+1.19 | | 97.42+1.04 | | 6.76+0.80 | | 5.15+0.88 | | | 75.56+1.65 | | 31.20+1.88 | | 21.29+0.99 | | 332.00+19.76 | | 0.46+0.12 |
| 54 | Key Tena | | | 42.00+1.19 | | 94.40+1.04 | | 7.66+0.79 | | 6.41+0.88 | | | 75.58+1.65 | | 29.10+1.89 | | 23.18+0.99 | | 236.12+19.85 | | 1.25+0.12 |
| 55 | Zobel | | | 47.00+1.19 | | 95.08+1.04 | | 7.08+0.79 | | 6.07+0.88 | | | 79.15+1.65 | | 36.10+1.89 | | 22.60+0.99 | | 277.20+19.85 | | 0.76+0.12 |
| 56 | Guduru | | | 50.00+1.20 | | 95.64+1.04 | | 7.23+0.79 | | 6.38+0.88 | | | 80.81+1.65 | | 29.60+1.90 | | 23.43+0.99 | | 357.80+19.93 | | 0.80+0.12 |
| 57 | Takusa | | | 48.50+1.19 | | 94.92+1.04 | | 8.56+0.80 | | 7.40+0.88 | | | 70.76+1.65 | | 26.90+1.88 | | 21.99+0.99 | | 212.70+19.76 | | 0.53+0.12 |
| 58 | Enatite | | | 49.00+1.20 | | 96.96+1.04 | | 8.80+0.79 | | 7.49+0.88 | | | 84.66+1.65 | | 33.00+1.90 | | 22.61+0.99 | | 288.30+19.93 | | 0.91+0.12 |
| 59 | Rosea | | | 48.00+1.21 | | 97.52+1.04 | | 7.09+0.79 | | 6.54+0.88 | | | 79.01+1.65 | | 30.35+1.91 | | 21.52+0.99 | | 331.90+20.01 | | 0.93+0.12 |
| 60 | Shewa Gemera | | | 45.00+1.21 | | 93.77+1.04 | | 7.86+0.79 | | 7.18+0.88 | | | 73.42+1.65 | | 30.80+1.91 | | 24.11+0.99 | | 256.00+19.01 | | 0.63+0.12 |
|  | Mean | | | 47.23 | | 95.22 | | 7.88 | | 6.72 | | | 81.92 | | 33.15 | | 22.91 | | 300.01 | | 1.00 |
|  | Max | | | 51.50 | | 97.52 | | 10.74 | | 9.17 | | | 96.03 | | 39.45 | | 34.12 | | 414.20 | | 2.30 |
|  | Min | | | 41.50 | | 90.93 | | 5.74 | | 4.80 | | | 68.84 | | 26.90 | | 18.59 | | 200.40 | | 0.46 |
|  | CV (%) | | | 3.47 | | 1.45 | | 13.45 | | 17.86 | | | 2.70 | | 7.85 | | 5.88 | | 9.09 | | 16.01 |
|  | Tukey’s CD Max | | | 7.40 | | 6.39 | | 4.89 | | 5.45 | | | 10.10 | | 11.72 | | 6.12 | | 122.82 | | 0.74 |
|  | Tukey’s CD Min | | | 7.16 | | 6.05 | | 4.63 | | 5.32 | | | 6.63 | | 11.32 | | 5.86 | | 118.72 | | 0.71 |
| Where: Max: maximum, Min: minimum, CV: coefficient of variance, and CD: critical difference | | | | | | | | | | | | |  | |  | |  | |  | |  |

**Table S13** Estimated marginal means (EMMs ± SE) of genotypes for phenological and agronomic traits of 60 tef genotypes in well-watered (WW) conditions in Koka

| SN | Genotype | | DH | | DM | | TT | | ET | | | PH | | PL | | PBP | | SP | | GY |
| --- | --- | --- | --- | --- | --- | --- | --- | --- | --- | --- | --- | --- | --- | --- | --- | --- | --- | --- | --- | --- |
| 1 | DZ-01-1817 | | 57.86+1.01 | | 123.87+3.41 | | 10.95+0.47 | | 9.73+0.41 | | | 85.22+2.70 | | 27.99+1.18 | | 21.56+0.86 | | 267.20+10.31 | | 1.54+0.08 |
| 2 | DZ-01-1132 | | 60.57+1.01 | | 122.76+3.44 | | 12.44+0.47 | | 11.62+0.41 | | | 93.54+2.73 | | 35.76+1.19 | | 24.06+0.86 | | 251.62+10.31 | | 1.85+0.08 |
| 3 | DZ-01-2054 | | 59.71+1.01 | | 123.20+3.42 | | 12.35+0.47 | | 10.75+0.41 | | | 95.00+2.72 | | 32.46+1.19 | | 15.9+0.86 | | 95.57+10.31 | | 1.53+0.08 |
| 4 | DZ-01-1825 | | 58.78+1.02 | | 123.20+3.41 | | 9.64+0.47 | | 8.50+0.41 | | | 62.5+2.70 | | 17.35+1.18 | | 12.00+0.86 | | 121.73+10.31 | | 1.10+0.08 |
| 5 | DZ-01-1573A | | 60.79+1.02 | | 124.71+3.41 | | 13.82+0.47 | | 10.91+0.41 | | | 90.61+2.70 | | 34.50+1.18 | | 27.8+0.86 | | 393.42+10.31 | | 1.58+0.08 |
| 6 | DZ-01-147 | | 53.00+1.01 | | 121.00+3.42 | | 10.70+0.47 | | 9.60+0.41 | | | 70.27+2.72 | | 20.03+1.19 | | 21.5+0.86 | | 219.85+10.31 | | 1.87+0.08 |
| 7 | DZ-01-446 | | 59.39+1.01 | | 124.30+3.44 | | 12.10+0.47 | | 10.70+0.41 | | | 85.62+2.73 | | 27.65+1.19 | | 18.2+0.86 | | 252.01+10.31 | | 3.06+0.08 |
| 8 | DZ-01-179 | | 54.19+1.02 | | 123.75+3.41 | | 13.30+0.47 | | 12.60+0.41 | | | 72.5+2.70 | | 23.28+1.18 | | 20.4+0.86 | | 189.14+10.31 | | 2.55+0.08 |
| 9 | DZ-01-1556 | | 57.80+1.01 | | 123.75+3.42 | | 15.20+0.47 | | 14.90+0.41 | | | 93.12+2.72 | | 30.91+1.19 | | 22.3+0.86 | | 245.90+10.31 | | 1.95+0.08 |
| 10 | DZ-01-196 | | 55.67+1.01 | | 121.00+3.44 | | 13.20+0.47 | | 13.00+0.41 | | | 64.37+2.72 | | 22.69+1.19 | | 15.2+0.86 | | 62.92+10.31 | | 2.04+0.08 |
| 11 | DZ-01-58 | | 59.38+1.02 | | 128.15+3.41 | | 13.25+0.47 | | 10.10+0.41 | | | 66.87+2.70 | | 21.34+1.18 | | 24.5+0.86 | | 286.47+10.31 | | 1.27+0.08 |
| 12 | DZ-01-1868A | | 60.75+1.01 | | 122.10+3.42 | | 11.70+0.47 | | 9.50+0.41 | | | 60.62+2.72 | | 22.19+1.19 | | 13.9+0.86 | | 91.39+10.31 | | 1.44+0.08 |
| 13 | Purpurea | | 60.78+1.01 | | 122.10+3.41 | | 9.40+0.47 | | 7.80+0.41 | | | 61.62+2.70 | | 17.14+1.18 | | 15.40+0.86 | | 117.73+10.31 | | 0.93+0.08 |
| 14 | DZ-01-951 | | 57.34+1.01 | | 120.26+3.42 | | 12.17+0.47 | | 11.41+0.41 | | | 84.29+2.72 | | 32.38+1.19 | | 21.87+0.86 | | 221.55+10.31 | | 1.73+0.08 |
| 15 | DZ-01-1539A | | 57.52+1.01 | | 124.30+3.42 | | 12.90+0.47 | | 11.10+0.41 | | | 59.50+2.72 | | 18.94+1.19 | | 11.7+0.86 | | 94.36+10.31 | | 1.05+0.08 |
| 16 | DZ-01-179A | | 59.46+1.01 | | 122.10+3.42 | | 13.30+0.47 | | 12.30+0.41 | | | 88.50+2.72 | | 35.25+1.19 | | 21.8+0.86 | | 340.46+10.31 | | 1.87+0.08 |
| 17 | DZ-01-1681A | | 57.05+1.01 | | 122.16+3.42 | | 13.46+0.47 | | 10.74+0.41 | | | 82.23+2.72 | | 31.35+1.19 | | 25.21+0.86 | | 353.54+10.31 | | 1.49+0.08 |
| 18 | DZ-01-406 | | 59.53+1.01 | | 125.54+3.42 | | 13.26+0.47 | | 11.16+0.41 | | | 93.46+2.72 | | 32.51+1.19 | | 24.11+0.86 | | 348.62+10.31 | | 1.41+0.08 |
| 19 | DZ-01-1167 | | 56.21+1.00 | | 121.00+3.44 | | 13.90+0.47 | | 12.70+0.41 | | | 80.00+2.73 | | 27.10+1.19 | | 20.5+0.86 | | 212.16+10.31 | | 1.61+0.08 |
| 20 | Dabbi | | 60.75+1.01 | | 123.75+3.44 | | 19.30+0.47 | | 17.10+0.41 | | | 83.12+2.73 | | 28.76+1.19 | | 25.1+0.86 | | 216.51+10.31 | | 2.04+0.08 |
|  | Mean | | 57.57 | | 123.13 | | 12.40 | | 10.79 | | | 78.51 | | 27.17 | | 19.90 | | 237.85 | | 1.62 |
|  | Max | | 60.86 | | 130.90 | | 19.30 | | 17.10 | | | 117.50 | | 41.67 | | 28.50 | | 504.92 | | 3.06 |
|  | Min | | 51.43 | | 120.26 | | 9.40 | | 7.60 | | | 55.62 | | 17.14 | | 9.79 | | 57.55 | | 0.93 |
|  | CV (%) | | 2.27 | | 3.80 | | 5.24 | | 5.24 | | | 4.72 | | 5.97 | | 5.93 | | 5.81 | | 6.89 |
|  | Tukey’s CD Max | | 6.17 | | 21.16 | | 2.92 | | 2.56 | | | 16.75 | | 7.34 | | 5.33 | | 63.17 | | 0.50 |
|  | Tukey’s CD Min | | 5.89 | | 20.65 | | 2.87 | | 2.46 | | | 16.38 | | 7.06 | | 5.21 | | 60.24 | | 0.48 |
| Where: Max: maximum, Min: minimum, CV: coefficient of variance, and CD: critical difference | | | | | | | | | | | | | |  | |  | |  | |  |
| **Table S13 continued** | | | | |  | |  | |  | | |  | |  | |  | |  | |  |
| 21 | Rubicunda | | 59.70+1.01 | | 124.85+3.44 | | 12.30+0.47 | | 10.00+0.41 | | | 91.25+2.73 | | 34.13+1.19 | | 18.90+0.86 | | 222.98+10.31 | | 1.61+0.08 |
| 22 | DZ-01-787A | | 57.37+1.01 | | 121.00+3.42 | | 9.80+0.47 | | 7.60+0.41 | | | 95.25+2.72 | | 33.04+1.19 | | 24.9+0.86 | | 334.04+10.31 | | 1.27+0.08 |
| 23 | DZ-01-199 | | 57.82+1.01 | | 121.00+3.42 | | 11.80+0.47 | | 10.60+0.41 | | | 80.62+2.72 | | 28.69+1.19 | | 19.9+0.86 | | 339.46+10.31 | | 1.53+0.08 |
| 24 | DZ-01-146A | | 51.43+1.01 | | 121.00+3.42 | | 11.40+0.47 | | 10.60+0.41 | | | 68.50+2.72 | | 19.97+1.19 | | 12.5+0.86 | | 57.55+10.31 | | 1.36+0.08 |
| 25 | DZ-01-102 | | 60.34+1.01 | | 124.30+3.42 | | 12.20+0.47 | | 8.90+0.41 | | | 61.25+2.72 | | 17.88+1.19 | | 17.00+0.86 | | 190.83+10.31 | | 1.02+0.08 |
| 26 | RIL 121 | | 57.72+1.01 | | 125.40+3.42 | | 10.30+0.47 | | 10.10+0.41 | | | 74.37+2.72 | | 24.91+1.19 | | 13.10+0.86 | | 74.44+10.31 | | 1.61+0.08 |
| 27 | RIL 94 | | 57.40+1.01 | | 123.75+3.42 | | 12.90+0.47 | | 10.70+0.41 | | | 83.12+2.72 | | 29.79+1.19 | | 18.60+0.86 | | 266.01+10.31 | | 1.27+0.08 |
| 28 | RIL160 | | 58.16+1.02 | | 124.30+3.41 | | 10.50+0.47 | | 8.10+0.41 | | | 86.87+2.70 | | 30.33+1.18 | | 26.2+0.86 | | 350.67+10.31 | | 1.10+0.08 |
| 29 | RIL 60 | | 57.95+1.02 | | 122.10+3.41 | | 10.70+0.47 | | 9.00+0.41 | | | 84.75+2.70 | | 31.70+1.18 | | 26.00+0.86 | | 504.92+10.31 | | 2.21+0.08 |
| 30 | RIL 135 | | 60.09+1.01 | | 122.10+3.42 | | 14.50+0.47 | | 11.00+0.41 | | | 97.20+2.72 | | 35.49+1.19 | | 26.2+0.86 | | 470.64+10.31 | | 1.70+0.08 |
| 31 | Melko | | 59.49+1.01 | | 121.89+3.42 | | 12.14+0.47 | | 9.50+0.41 | | | 65.73+2.72 | | 23.35+1.19 | | 18.08+0.86 | | 217.72+10.31 | | 1.25+0.08 |
| 32 | Gemechis | | 58.78+1.01 | | 122.10+3.41 | | 11.60+0.47 | | 9.70+0.41 | | | 65.00+2.70 | | 23.32+1.18 | | 20.80+0.86 | | 279.23+10.31 | | 1.36+0.08 |
| 33 | Lakech | | 56.46+1.01 | | 122.65+3.42 | | 10.20+0.47 | | 9.30+0.41 | | | 76.87+2.72 | | 24.95+1.19 | | 15.90+0.86 | | 170.15+10.31 | | 1.53+0.08 |
| 34 | Genete | | 56.83+1.01 | | 122.10+3.42 | | 13.70+0.47 | | 12.70+0.41 | | | 94.37+2.72 | | 37.31+1.19 | | 22.90+0.86 | | 298.95+10.31 | | 1.78+0.08 |
| 35 | Gerado | | 58.24+1.01 | | 124.85+3.42 | | 14.40+0.47 | | 12.00+0.41 | | | 79.37+2.72 | | 24.95+1.19 | | 19.80+0.86 | | 262.36+10.31 | | 2.04+0.08 |
| 36 | Dukem | | 56.84+1.01 | | 124.30+3.42 | | 11.40+0.47 | | 10.00+0.41 | | | 83.12+2.72 | | 28.17+1.19 | | 18.3+0.86 | | 201.13+10.31 | | 1.61+0.08 |
| 37 | Mena | | 53.80+1.01 | | 121.00+3.44 | | 11.49+0.47 | | 9.90+0.41 | | | 69.5+2.73 | | 19.51+1.19 | | 12.90+0.86 | | 79.45+10.31 | | 1.10+0.08 |
| 38 | Gola | | 59.70+1.01 | | 124.85+3.44 | | 12.30+0.47 | | 10.00+0.41 | | | 91.25+2.73 | | 34.13+1.19 | | 18.90+0.86 | | 222.98+10.31 | | 1.61+0.08 |
| 39 | Amarach | | 57.37+1.01 | | 121.00+3.42 | | 9.80+0.47 | | 7.60+0.41 | | | 95.25+2.72 | | 33.04+1.19 | | 24.9+0.86 | | 334.04+10.31 | | 1.27+0.08 |
| 40 | Dima | | 57.82+1.01 | | 121.00+3.42 | | 11.80+0.47 | | 10.60+0.41 | | | 80.62+2.72 | | 28.69+1.19 | | 19.9+0.86 | | 339.46+10.31 | | 1.53+0.08 |
|  | Mean | | 57.57 | | 123.13 | | 12.40 | | 10.79 | | | 78.51 | | 27.17 | | 19.90 | | 237.85 | | 1.62 |
|  | Max | | 60.86 | | 130.90 | | 19.30 | | 17.10 | | | 117.50 | | 41.67 | | 28.50 | | 504.92 | | 3.06 |
|  | Min | | 51.43 | | 120.26 | | 9.40 | | 7.60 | | | 55.62 | | 17.14 | | 9.79 | | 57.55 | | 0.93 |
|  | CV (%) | | 2.27 | | 3.80 | | 5.24 | | 5.24 | | | 4.72 | | 5.97 | | 5.93 | | 5.81 | | 6.89 |
|  | Tukey’s CD Max | | 6.17 | | 21.16 | | 2.92 | | 2.56 | | | 16.75 | | 7.34 | | 5.33 | | 63.17 | | 0.50 |
|  | Tukey’s CD Min | | 5.89 | | 20.65 | | 2.87 | | 2.46 | | | 16.38 | | 7.06 | | 5.21 | | 60.24 | | 0.48 |
| Where: Max: maximum, Min: minimum, CV: coefficient of variance, and CD: critical difference | | | | | | | | | | | | | | | |  | |  | |  |
| **Table S13 continued** | | | | |  | |  | |  | | |  | |  | |  | |  | |  |
| 41 | Ziquala | | 59.38+1.01 | | 123.75+3.42 | | 13.50+0.47 | | 13.00+0.41 | | | 90.62+2.72 | | 29.80+1.19 | | 22.70+0.86 | | 383.39+10.31 | | 1.27+0.08 |
| 42 | Gibe | | 57.72+1.01 | | 121.00+3.44 | | 13.10+0.47 | | 12.00+0.41 | | | 77.50+2.73 | | 30.29+1.19 | | 22.8+0.86 | | 303.33+10.31 | | 1.70+0.08 |
| 43 | Koye | | 56.23+1.01 | | 125.40+3.42 | | 13.25+0.47 | | 13.06+0.41 | | | 80.62+2.72 | | 25.45+1.19 | | 19.6+0.86 | | 163.83+10.31 | | 1.36+0.08 |
| 44 | Ambo Toke | | 54.16+1.01 | | 125.40+3.42 | | 15.30+0.47 | | 12.10+0.41 | | | 90.62+2.72 | | 33.08+1.19 | | 21.80+0.86 | | 231.35+10.31 | | 1.70+0.08 |
| 45 | Mechare | | 57.59+1.01 | | 122.10+3.42 | | 12.60+0.47 | | 11.90+0.41 | | | 93.75+2.72 | | 34.11+1.19 | | 22.30+0.86 | | 278.24+10.31 | | 1.61+0.08 |
| 46 | Wellenkomi | | 55.06+1.01 | | 121.00+3.44 | | 9.74+0.47 | | 9.04+0.41 | | | 60.62+2.73 | | 19.47+1.19 | | 16.30+0.86 | | 161.30+10.31 | | 1.19+0.08 |
| 47 | Yilmana | | 57.13+1.01 | | 122.10+3.42 | | 13.80+0.47 | | 11.60+0.41 | | | 117.50+2.72 | | 41.67+1.19 | | 21.1+0.86 | | 171.97+10.31 | | 2.55+0.08 |
| 48 | Ajora | | 54.59+1.01 | | 121.00+3.42 | | 13.30+0.47 | | 12.10+0.41 | | | 61.25+2.72 | | 24.86+1.19 | | 19.20+0.86 | | 164.64+10.31 | | 1.19+0.08 |
| 49 | Tsedey | | 56.86+1.01 | | 121.35+3.42 | | 11.29+0.47 | | 9.64+0.41 | | | 72.99+2.72 | | 25.55+1.19 | | 19.65+0.86 | | 238.67+10.31 | | 1.45+0.08 |
| 50 | Bora | | 60.18+1.01 | | 124.43+3.42 | | 12.40+0.47 | | 9.57+0.41 | | | 76.65+2.72 | | 25.45+1.19 | | 9.79+0.86 | | 240.86+10.31 | | 1.32+0.08 |
| 51 | Boset | | 56.29+1.01 | | 123.20+3.41 | | 10.59+0.47 | | 9.10+0.41 | | | 59.37+2.70 | | 23.25+1.18 | | 16.2+0.86 | | 168.32+10.31 | | 1.19+0.08 |
| 52 | Boni | | 58.98+1.01 | | 122.97+3.41 | | 12.94+0.47 | | 10.98+0.41 | | | 79.99+2.70 | | 29.56+1.18 | | 21.92+0.86 | | 313.44+10.31 | | 1.33+0.08 |
| 53 | Simada | | 56.57+1.01 | | 124.30+3.42 | | 10.70+0.47 | | 9.50+0.41 | | | 77.50+2.72 | | 27.07+1.19 | | 18.4+0.86 | | 127.39+10.31 | | 1.70+0.08 |
| 54 | Key Tena | | 56.48+1.01 | | 121.00+3.42 | | 11.35+0.47 | | 9.70+0.41 | | | 61.25+2.72 | | 21.13+1.19 | | 14.7+0.86 | | 105.49+10.31 | | 1.19+0.08 |
| 55 | Zobel | | 53.53+1.02 | | 122.10+3.41 | | 11.50+0.47 | | 11.30+0.41 | | | 68.12+2.70 | | 22.74+1.18 | | 18.00+0.86 | | 195.55+10.31 | | 1.78+0.08 |
| 56 | Guduru | | 56.00+1.01 | | 122.10+3.42 | | 11.40+0.47 | | 10.00+0.41 | | | 108.12+2.72 | | 34.41+1.19 | | 27.30+0.86 | | 492.41+10.31 | | 2.46+0.08 |
| 57 | Takusa | | 55.80+1.01 | | 123.20+3.42 | | 15.40+0.47 | | 15.30+0.41 | | | 60.62+2.72 | | 20.08+1.19 | | 18.20+0.86 | | 185.50+10.31 | | 1.27+0.08 |
| 58 | Enatite | | 57.14+1.01 | | 121.00+3.44 | | 11.00+0.47 | | 8.40+0.41 | | | 80.62+2.73 | | 26.54+1.19 | | 21.10+0.86 | | 260.35+10.31 | | 1.61+0.08 |
| 59 | Rosea | | 59.14+1.01 | | 124.85+3.42 | | 14.00+0.47 | | 9.30+0.41 | | | 76.87+2.72 | | 26.57+1.19 | | 20.70+0.86 | | 217.65+10.31 | | 2.79+0.08 |
| 60 | Shewa Gemera | | 60.86+1.01 | | 125.95+3.44 | | 14.90+0.47 | | 13.40+0.41 | | | 64.37+2.73 | | 24.94+1.19 | | 18.10+0.86 | | 212.72+10.31 | | 1.27+0.08 |
|  | Mean | | 57.57 | | 123.13 | | 12.40 | | 10.79 | | | 78.51 | | 27.17 | | 19.90 | | 237.85 | | 1.62 |
|  | Max | | 60.86 | | 130.90 | | 19.30 | | 17.10 | | | 117.50 | | 41.67 | | 28.50 | | 504.92 | | 3.06 |
|  | Min | | 51.43 | | 120.26 | | 9.40 | | 7.60 | | | 55.62 | | 17.14 | | 9.79 | | 57.55 | | 0.93 |
|  | CV (%) | | 2.27 | | 3.80 | | 5.24 | | 5.24 | | | 4.72 | | 5.97 | | 5.93 | | 5.81 | | 6.89 |
|  | Tukey’s CD Max | | 6.17 | | 21.16 | | 2.92 | | 2.56 | | | 16.75 | | 7.34 | | 5.33 | | 63.17 | | 0.50 |
|  | Tukey’s CD Min | | 5.89 | | 20.65 | | 2.87 | | 2.46 | | | 16.38 | | 7.06 | | 5.21 | | 60.24 | | 0.48 |
| Where: Max: maximum, Min: minimum, CV: coefficient of variance, and CD: critical difference | | | | | | | | | | | |  | |  | |  | |  | |  |

**Table S14** Estimated marginal means (EMMs ± SE) of genotypes for phenological and agronomic traits of 60 tef genotypes in water-deficit (WD) conditions in Koka

| SN | Genotype | | DH | | DM | | TT | | ET | | | PH | | PL | | PBP | | SP | | GY |
| --- | --- | --- | --- | --- | --- | --- | --- | --- | --- | --- | --- | --- | --- | --- | --- | --- | --- | --- | --- | --- |
| 1 | DZ-01-1817 | | 53.11+1.95 | | 111.12+1.37 | | 11.09+1.18 | | 10.02+1.22 | | | 55.42+2.95 | | 22.50+1.46 | | 13.80+1.10 | | 120.00+13.03 | | 1.01+0.05 |
| 2 | DZ-01-1132 | | 54.03+1.95 | | 108.92+1.36 | | 10.45+1.19 | | 7.53+1.23 | | | 57.08+2.97 | | 24.58+1.47 | | 15.70+1.10 | | 99.20+13.14 | | 0.93+0.05 |
| 3 | DZ-01-2054 | | 57.60+1.95 | | 113.48+1.36 | | 9.56+1.19 | | 6.89+1.22 | | | 60.42+2.96 | | 22.08+1.47 | | 18.30+1.10 | | 262.50+13.08 | | 0.72+0.05 |
| 4 | DZ-01-1825 | | 56.42+1.95 | | 108.54+1.36 | | 9.76+1.19 | | 9.41+1.23 | | | 77.66+2.97 | | 38.08+1.47 | | 22.50+1.10 | | 333.00+13.14 | | 1.16+0.05 |
| 5 | DZ-01-1573A | | 56.84+1.95 | | 111.96+1.37 | | 10.28+1.18 | | 9.71+1.22 | | | 37.50+2.95 | | 16.66+1.46 | | 17.30+1.10 | | 150.30+13.03 | | 0.51+0.05 |
| 6 | DZ-01-147 | | 51.17+1.95 | | 107.19+1.36 | | 10.15+1.19 | | 8.69+1.22 | | | 54.16+2.96 | | 24.58+1.47 | | 18.00+1.10 | | 253.80+13.08 | | 0.99+0.05 |
| 7 | DZ-01-446 | | 57.62+1.95 | | 112.08+1.37 | | 10.40+1.18 | | 7.97+1.22 | | | 59.50+2.95 | | 26.25+1.46 | | 16.30+1.10 | | 265.30+13.03 | | 0.82+0.05 |
| 8 | DZ-01-179 | | 57.06+1.95 | | 114.08+1.37 | | 10.25+1.18 | | 7.22+1.22 | | | 70.42+2.95 | | 31.66+1.46 | | 21.20+1.10 | | 250.39+13.03 | | 1.03+0.05 |
| 9 | DZ-01-1556 | | 49.94+1.95 | | 110.49+1.37 | | 7.95+1.18 | | 6.92+1.21 | | | 49.12+2.94 | | 20.83+1.46 | | 14.90+1.10 | | 95.30+12.98 | | 1.37+0.05 |
| 10 | DZ-01-196 | | 56.34+1.95 | | 110.96+1.37 | | 8.49+1.18 | | 7.20+1.22 | | | 55.83+2.95 | | 25.42+1.46 | | 19.20+1.10 | | 212.20+13.03 | | 0.35+0.05 |
| 11 | DZ-01-58 | | 54.26+1.95 | | 109.92+1.35 | | 9.68+1.19 | | 8.61+1.22 | | | 66.25+2.97 | | 28.75+1.47 | | 11.50+1.10 | | 126.20+13.14 | | 1.05+0.05 |
| 12 | DZ-01-1868A | | 56.15+1.95 | | 112.99+1.36 | | 10.15+1.19 | | 8.00+1.22 | | | 61.25+2.96 | | 27.08+1.47 | | 18.70+1.10 | | 198.70+13.08 | | 1.01+0.05 |
| 13 | Purpurea | | 58.62+1.95 | | 110.58+1.37 | | 9.87+1.18 | | 7.60+1.22 | | | 71.25+2.95 | | 31.25+1.46 | | 20.40+1.10 | | 290.50+13.03 | | 2.22+0.05 |
| 14 | DZ-01-951 | | 58.38+1.95 | | 111.44+1.36 | | 9.22+1.19 | | 8.25+1.22 | | | 60.00+2.96 | | 26.25+1.47 | | 22.80+1.10 | | 258.50+13.08 | | 0.93+0.05 |
| 15 | DZ-01-1539A | | 52.36+1.95 | | 109.64+1.37 | | 9.76+1.18 | | 7.69+1.22 | | | 48.75+2.95 | | 20.42+1.46 | | 11.97+1.10 | | 76.47+13.03 | | 1.09+0.05 |
| 16 | DZ-01-179A | | 60.61+1.95 | | 110.62+1.37 | | 9.31+1.18 | | 8.03+1.22 | | | 65.42+2.95 | | 29.92+1.46 | | 19.70+1.10 | | 282.40+13.03 | | 0.69+0.05 |
| 17 | DZ-01-1681A | | 55.44+1.95 | | 110.99+1.37 | | 9.56+1.18 | | 7.89+1.21 | | | 62.92+2.94 | | 27.08+1.46 | | 15.80+1.10 | | 169.30+12.98 | | 0.63+0.05 |
| 18 | DZ-01-406 | | 51.72+1.95 | | 107.80+1.36 | | 8.35+1.19 | | 7.48+1.22 | | | 56.89+2.96 | | 22.50+1.47 | | 14.60+1.10 | | 93.90+13.08 | | 1.26+0.05 |
| 19 | DZ-01-1167 | | 54.99+1.95 | | 110.11+1.36 | | 8.99+1.19 | | 8.05+1.22 | | | 62.50+2.96 | | 22.92+1.47 | | 16.10+1.10 | | 104.20+13.08 | | 0.38+0.05 |
| 20 | Dabbi | | 54.12+1.95 | | 111.08+1.37 | | 9.82+1.18 | | 7.88+1.22 | | | 60.83+2.95 | | 27.08+1.46 | | 15.40+1.10 | | 244.10+13.03 | | 0.51+0.05 |
|  | Mean | | 55.57 | | 110.66 | | 9.58 | | 7.83 | | | 56.47 | | 24.46 | | 17.89 | | 201.80 | | 0.78 |
|  | Max | | 60.61 | | 114.08 | | 11.77 | | 10.02 | | | 77.66 | | 38.08 | | 24.70 | | 333.00 | | 2.22 |
|  | Min | | 49.94 | | 106.19 | | 7.45 | | 5.75 | | | 36.66 | | 10.83 | | 10.40 | | 64.30 | | 0.27 |
|  | CV (%) | | 4.66 | | 1.61 | | 16.80 | | 21.44 | | | 7.18 | | 8.24 | | 8.44 | | 8.87 | | 8.21 |
|  | Tukey’s CD Max | | 11.95 | | 8.31 | | 7.31 | | 7.58 | | | 18.33 | | 9.13 | | 6.83 | | 80.98 | | 0.286 |
|  | Tukey’s CD Min | | 11.60 | | 8.02 | | 7.14 | | 7.28 | | | 17.65 | | 8.89 | | 6.66 | | 78.97 | | 0.282 |
| Where: DH: days to heading, DM: days to maturity, TT: number of total tillers, ET: number of effective tillers, PH: plant height, PL: panicle length, PBP: number of primary branches per main panicle, SP: number of spikelets per main panicle, GY: grain yield, Max: maximum, Min: minimum, CV: coefficient of variance, and CD: critical difference. | | | | | | | | | | | | | | | | | | | | |
| **Table S14 continued** | | | | |  | |  | |  | | |  | |  | |  | |  | |  |
| 21 | Rubicunda | | 52.54+1.95 | | 109.62+1.36 | | 9.59+1.19 | | 7.05+1.22 | | | 52.50+2.96 | | 21.66+1.47 | | 18.70+1.10 | | 165.10+13.08 | | 0.46+0.05 |
| 22 | DZ-01-787A | | 57.07+1.95 | | 112.91+1.36 | | 9.45+1.19 | | 7.16+1.22 | | | 57.92+2.97 | | 27.08+1.47 | | 21.60+1.10 | | 255.90+13.14 | | 0.80+0.05 |
| 23 | DZ-01-199 | | 55.41+1.95 | | 109.65+1.36 | | 9.35+1.19 | | 7.32+1.22 | | | 55.00+2.97 | | 24.58+1.47 | | 14.40+1.10 | | 180.90+13.14 | | 0.67+0.05 |
| 24 | DZ-01-146A | | 54.72+1.95 | | 112.30+1.36 | | 10.41+1.19 | | 7.45+1.22 | | | 65.00+2.96 | | 24.58+1.47 | | 20.10+1.10 | | 201.90+13.08 | | 1.35+0.05 |
| 25 | DZ-01-102 | | 58.86+1.95 | | 112.64+1.37 | | 11.59+1.18 | | 9.25+1.22 | | | 67.92+2.95 | | 32.50+1.46 | | 19.90+1.10 | | 263.55+13.03 | | 0.74+0.05 |
| 26 | RIL 121 | | 53.96+1.95 | | 107.78+1.37 | | 9.79+1.18 | | 8.68+1.22 | | | 51.66+2.95 | | 23.08+1.46 | | 18.50+1.10 | | 259.60+13.03 | | 0.78+0.05 |
| 27 | RIL 94 | | 56.46+1.95 | | 110.78+1.37 | | 9.01+1.18 | | 7.92+1.22 | | | 39.58+2.95 | | 17.08+1.46 | | 18.90+1.10 | | 220.70+13.03 | | 0.51+0.05 |
| 28 | RIL160 | | 51.71+1.95 | | 109.40+1.36 | | 9.49+1.19 | | 8.86+1.23 | | | 37.24+2.97 | | 10.83+1.47 | | 10.40+1.10 | | 64.30+13.14 | | 0.46+0.05 |
| 29 | RIL 60 | | 54.54+1.95 | | 109.62+1.36 | | 7.45+1.19 | | 6.71+1.22 | | | 56.66+2.96 | | 23.75+1.47 | | 20.20+1.10 | | 239.40+13.08 | | 0.84+0.05 |
| 30 | RIL 135 | | 53.17+1.95 | | 106.19+1.36 | | 7.89+1.19 | | 6.36+1.22 | | | 51.66+2.96 | | 23.33+1.47 | | 13.20+1.10 | | 117.30+13.08 | | 1.16+0.05 |
| 31 | Melko | | 54.84+1.95 | | 110.37+1.37 | | 9.36+1.18 | | 7.08+1.22 | | | 63.75+2.95 | | 30.42+1.46 | | 24.30+1.10 | | 261.10+13.03 | | 0.51+0.05 |
| 32 | Gemechis | | 55.11+1.95 | | 110.12+1.37 | | 9.85+1.18 | | 8.31+1.22 | | | 62.08+2.95 | | 29.16+1.46 | | 21.20+1.10 | | 274.70+13.03 | | 0.82+0.05 |
| 33 | Lakech | | 55.06+1.95 | | 109.56+1.36 | | 10.14+1.19 | | 8.99+1.22 | | | 45.83+2.96 | | 21.25+1.47 | | 16.10+1.10 | | 156.90+13.08 | | 0.34+0.05 |
| 34 | Genete | | 55.78+1.95 | | 109.57+1.36 | | 8.94+1.19 | | 7.88+1.23 | | | 76.66+2.97 | | 37.08+1.47 | | 15.90+1.10 | | 273.20+13.14 | | 1.49+0.05 |
| 35 | Gerado | | 53.76+1.95 | | 110.36+1.37 | | 7.61+1.18 | | 6.82+1.22 | | | 49.58+2.95 | | 21.25+1.46 | | 17.20+1.10 | | 289.50+13.03 | | 0.32+0.05 |
| 36 | Dukem | | 55.51+1.95 | | 109.26+1.36 | | 7.95+1.19 | | 6.89+1.22 | | | 75.42+2.96 | | 33.33+1.47 | | 23.20+1.10 | | 223.30+13.08 | | 0.74+0.05 |
| 37 | Mena | | 59.44+1.95 | | 109.99+1.37 | | 10.87+1.18 | | 7.33+1.21 | | | 55.42+2.94 | | 22.50+1.46 | | 17.60+1.10 | | 218.10+12.98 | | 0.55+0.05 |
| 38 | Gola | | 52.54+1.95 | | 109.62+1.36 | | 9.59+1.19 | | 7.05+1.22 | | | 52.50+2.96 | | 21.66+1.47 | | 18.70+1.10 | | 165.10+13.08 | | 0.46+0.05 |
| 39 | Amarach | | 57.07+1.95 | | 112.91+1.36 | | 9.45+1.19 | | 7.16+1.22 | | | 57.92+2.97 | | 27.08+1.47 | | 21.60+1.10 | | 255.90+13.14 | | 0.80+0.05 |
| 40 | Dima | | 55.41+1.95 | | 109.65+1.36 | | 9.35+1.19 | | 7.32+1.22 | | | 55.00+2.97 | | 24.58+1.47 | | 14.40+1.10 | | 180.90+13.14 | | 0.67+0.05 |
|  | Mean | | 55.57 | | 110.66 | | 9.58 | | 7.83 | | | 56.47 | | 24.46 | | 17.89 | | 201.80 | | 0.78 |
|  | Max | | 60.61 | | 114.08 | | 11.77 | | 10.02 | | | 77.66 | | 38.08 | | 24.70 | | 333.00 | | 2.22 |
|  | Min | | 49.94 | | 106.19 | | 7.45 | | 5.75 | | | 36.66 | | 10.83 | | 10.40 | | 64.30 | | 0.27 |
|  | CV (%) | | 4.66 | | 1.61 | | 16.80 | | 21.44 | | | 7.18 | | 8.24 | | 8.44 | | 8.87 | | 8.21 |
|  | Tukey’s CD Max | | 11.95 | | 8.31 | | 7.31 | | 7.58 | | | 18.33 | | 9.13 | | 6.83 | | 80.98 | | 0.286 |
|  | Tukey’s CD Min | | 11.60 | | 8.02 | | 7.14 | | 7.28 | | | 17.65 | | 8.89 | | 6.66 | | 78.97 | | 0.282 |
| Where: Max: maximum, Min: minimum, CV: coefficient of variance, and CD: critical difference | | | | | | | | | | | | | | | |  | |  | |  |
| **Table S14 continued** | | | | |  | |  | |  | | |  | |  | |  | |  | |  |
| 41 | Ziquala | | 57.51+1.95 | | 113.26+1.36 | | 10.88+1.19 | | 7.73+1.22 | | | 60.42+2.96 | | 22.08+1.47 | | 18.30+1.10 | | 262.50+13.08 | | 0.72+0.05 |
| 42 | Gibe | | 55.86+1.95 | | 109.33+1.36 | | 9.70+1.19 | | 8.77+1.22 | | | 37.08+2.96 | | 14.00+1.47 | | 12.80+1.10 | | 89.60+13.08 | | 0.27+0.05 |
| 43 | Koye | | 54.36+1.95 | | 112.14+1.37 | | 8.63+1.18 | | 7.32+1.22 | | | 62.08+2.95 | | 29.58+1.46 | | 12.80+1.10 | | 107.90+13.03 | | 1.09+0.05 |
| 44 | Ambo Toke | | 53.84+1.95 | | 111.37+1.37 | | 9.77+1.18 | | 7.63+1.22 | | | 55.83+2.95 | | 26.66+1.46 | | 22.20+1.10 | | 249.30+13.03 | | 0.42+0.05 |
| 45 | Mechare | | 55.94+1.95 | | 110.99+1.37 | | 8.98+1.18 | | 5.75+1.21 | | | 51.25+2.94 | | 20.83+1.46 | | 17.40+1.10 | | 248.00+12.98 | | 0.57+0.05 |
| 46 | Wellenkomi | | 59.60+1.95 | | 113.48+1.36 | | 10.12+1.19 | | 7.58+1.22 | | | 46.66+2.96 | | 21.25+1.47 | | 20.00+1.10 | | 155.70+13.08 | | 0.40+0.05 |
| 47 | Yilmana | | 57.39+1.95 | | 110.38+1.36 | | 9.89+1.19 | | 9.08+1.22 | | | 52.08+2.96 | | 23.75+1.47 | | 21.50+1.10 | | 309.60+13.08 | | 0.59+0.05 |
| 48 | Ajora | | 53.99+1.95 | | 111.11+1.36 | | 10.44+1.19 | | 8.45+1.22 | | | 53.33+2.96 | | 23.50+1.47 | | 20.50+1.10 | | 221.90+13.08 | | 0.88+0.05 |
| 49 | Tsedey | | 58.84+1.95 | | 111.87+1.37 | | 11.45+1.18 | | 8.67+1.22 | | | 57.08+2.95 | | 23.33+1.46 | | 21.80+1.10 | | 210.00+13.03 | | 0.61+0.05 |
| 50 | Bora | | 55.34+1.95 | | 110.46+1.37 | | 9.26+1.18 | | 7.85+1.22 | | | 53.75+2.95 | | 20.00+1.46 | | 16.80+1.10 | | 121.90+13.03 | | 0.59+0.05 |
| 51 | Boset | | 55.42+1.95 | | 110.84+1.36 | | 8.30+1.19 | | 6.76+1.22 | | | 56.25+2.97 | | 22.92+1.47 | | 15.99+1.10 | | 126.1+13.14 | | 0.48+0.05 |
| 52 | Boni | | 59.76+1.95 | | 111.86+1.37 | | 8.15+1.18 | | 6.25+1.22 | | | 36.66+2.95 | | 17.50+1.46 | | 11.60+1.10 | | 152.50+13.03 | | 0.29+0.05 |
| 53 | Simada | | 54.38+1.95 | | 107.94+1.36 | | 9.74+1.19 | | 8.69+1.22 | | | 64.58+2.96 | | 30.42+1.47 | | 18.20+1.10 | | 247.70+13.08 | | 1.35+0.05 |
| 54 | Key Tena | | 56.06+1.95 | | 110.58+1.37 | | 10.07+1.18 | | 9.46+1.22 | | | 45.00+2.95 | | 18.33+1.46 | | 20.70+1.10 | | 186.10+13.03 | | 0.57+0.05 |
| 55 | Zobel | | 52.34+1.95 | | 109.43+1.36 | | 7.61+1.19 | | 7.49+1.22 | | | 61.66+2.97 | | 26.66+1.47 | | 19.50+1.10 | | 153.00+13.14 | | 1.96+0.05 |
| 56 | Guduru | | 56.06+1.95 | | 110.58+1.37 | | 8.1+1.18 | | 7.28+1.22 | | | 46.66+2.95 | | 20.42+1.46 | | 20.80+1.10 | | 147.90+13.03 | | 0.93+0.05 |
| 57 | Takusa | | 56.24+1.95 | | 110.21+1.35 | | 9.65+1.19 | | 7.24+1.23 | | | 57.92+2.97 | | 24.16+1.47 | | 14.10+1.10 | | 197.30+13.14 | | 0.78+0.05 |
| 58 | Enatite | | 56.89+1.95 | | 111.88+1.36 | | 9.95+1.19 | | 7.34+1.22 | | | 61.25+2.96 | | 29.16+1.47 | | 23.40+1.10 | | 296.10+13.08 | | 0.51+0.05 |
| 59 | Rosea | | 56.46+1.95 | | 112.78+1.37 | | 9.74+1.18 | | 7.27+1.22 | | | 47.50+2.95 | | 20.00+1.46 | | 17.30+1.10 | | 307.10+13.03 | | 0.34+0.05 |
| 60 | Shewa Gemera | | 54.56+1.95 | | 110.56+1.36 | | 11.52+1.19 | | 8.03+1.22 | | | 62.08+2.96 | | 27.08+1.47 | | 18.00+1.10 | | 245.30+13.08 | | 0.67+0.05 |
| Mean |  | | 55.57 | | 110.66 | | 9.58 | | 7.83 | | | 56.47 | | 24.46 | | 17.89 | | 201.80 | | 0.78 |
| Max |  | | 60.61 | | 114.08 | | 11.77 | | 10.02 | | | 77.66 | | 38.08 | | 24.70 | | 333.00 | | 2.22 |
| Min |  | | 49.94 | | 106.19 | | 7.45 | | 5.75 | | | 36.66 | | 10.83 | | 10.40 | | 64.30 | | 0.27 |
| CV (%) |  | | 4.66 | | 1.61 | | 16.80 | | 21.44 | | | 7.18 | | 8.24 | | 8.44 | | 8.87 | | 8.21 |
| Tukey’s CD Max | | | 11.95 | | 8.31 | | 7.31 | | 7.58 | | | 18.33 | | 9.13 | | 6.83 | | 80.98 | | 0.286 |
| Tukey’s CD Min | | | 11.60 | | 8.02 | | 7.14 | | 7.28 | | | 17.65 | | 8.89 | | 6.66 | | 78.97 | | 0.282 |
| Where: Max: maximum, Min: minimum, CV: coefficient of variance, and CD: critical difference | | | | | | | | | | | |  | |  | |  | |  | |  |

**Table S15** The overall variance components, heritability, genetic advance of 60 tef genotypes for nine phenological and agronomic traits under well-watered (WW) and water-deficit (WD) conditions at Hawassa and Koka.

| Traits | σ2g | σ2p | GCV | PCV | H^2^ | GA | GAM% |
| --- | --- | --- | --- | --- | --- | --- | --- |
| DH | 3.39 | 101.69 | 3.56 | 19.48 | 3.34 | 6.99 | 12.76 |
| DM | 0.40 | 0.97 | 0.59 | 0.91 | 41.79 | 0.83 | 0.77 |
| TT | 0.50 | 0.84 | 7.12 | 9.27 | 59.02 | 1.02 | 10.32 |
| ET | 0.56 | 0.91 | 8.98 | 11.42 | 61.81 | 1.16 | 13.88 |
| PH | 40.83 | 54.32 | 8.31 | 9.58 | 75.17 | 84.11 | 109.32 |
| PL | 9.33 | 12.33 | 10.34 | 11.89 | 75.65 | 19.21 | 65.04 |
| PBP | 4.18 | 5.78 | 9.97 | 11.72 | 72.39 | 8.62 | 42.01 |
| SP | 2538.93 | 3407.24 | 19.53 | 22.62 | 74.52 | 5230.19 | 2027.20 |
| GY | 0.07 | 0.11 | 19.31 | 25.27 | 58.43 | 0.13 | 10.14 |

Where: DH: days to heading, DM: days to maturity, TT: number of total tillers, ET: number of effective tillers, PH: plant height, PL: panicle length, PBP: number of primary branches per main panicle, SP: number of spikelets per main panicle, GY: grain yield, σ2g: genotypic variance, σ2p: phenotypic variance, GCV: genotypic coefficient of variance, PCV: phenotypic coefficient of variance, H^2^: broad sense heritability, GA: genetic advance, and GAM%: genetic advance as percentage of mean.

**Table S16** Grain yield under well-watered (WW) and water-deficit (WD) conditions, individual and total rank, over all rank based on drought tolerance indices of 60 tef genotypes evaluated in Hawassa

| SN | Genotype | WW(ton ha^-1^) | WD(ton ha^-1^) | DSI | DRI | GM | MP | YRP | YSI | Rank Sum | Rank |
| --- | --- | --- | --- | --- | --- | --- | --- | --- | --- | --- | --- |
| 1 | DZ-01-1817 | 1.54 | 0.97 | 20 | 21 | 35 | 44 | 20 | 20 | 160 | 21 |
| 2 | DZ-01-1132 | 1.67 | 1.54 | 2 | 5 | 14 | 19 | 2 | 2 | 44 | 5 |
| 3 | DZ-01-2054 | 1.73 | 0.82 | 39 | 36 | 39 | 41 | 39 | 39 | 233 | 40 |
| 4 | DZ-01-1825 | 1.88 | 1.37 | 14 | 12 | 13 | 18 | 14 | 14 | 85 | 11 |
| 5 | DZ-01-1573A | 1.92 | 1.63 | 7 | 6 | 8 | 10 | 7 | 7 | 45 | 6 |
| 6 | DZ-01-147 | 2.37 | 1.06 | 42 | 28 | 16 | 16 | 42 | 42 | 186 | 28 |
| 7 | DZ-01-446 | 3.59 | 1.27 | 48 | 31 | 4 | 2 | 48 | 48 | 181 | 27 |
| 8 | DZ-01-179 | 1.43 | 1.01 | 15 | 18 | 37 | 46 | 15 | 15 | 146 | 18 |
| 9 | DZ-01-1556 | 1.92 | 0.65 | 49 | 51 | 44 | 39 | 49 | 49 | 281 | 55 |
| 10 | DZ-01-196 | 2.34 | 0.49 | 59 | 60 | 51 | 26 | 59 | 59 | 314 | 60 |
| 11 | DZ-01-58 | 1.35 | 0.63 | 40 | 43 | 55 | 53 | 40 | 40 | 271 | 52 |
| 12 | DZ-01-1868 | 1.72 | 0.91 | 27 | 27 | 32 | 34 | 27 | 27 | 174 | 24 |
| 13 | Purpurea | 1.14 | 0.80 | 16 | 22 | 53 | 55 | 16 | 16 | 178 | 25 |
| 14 | DZ-01-951 | 1.77 | 0.80 | 41 | 37 | 40 | 39 | 41 | 41 | 239 | 42 |
| 15 | DZ-01-1539A | 1.56 | 1.23 | 12 | 13 | 20 | 27 | 12 | 12 | 96 | 12 |
| 16 | DZ-01-179A | 1.43 | 0.89 | 21 | 23 | 43 | 49 | 21 | 21 | 178 | 25 |
| 17 | DZ-01-1681A | 1.08 | 0.55 | 34 | 44 | 57 | 57 | 34 | 34 | 260 | 48 |
| 18 | DZ-01-406 | 1.65 | 1.14 | 18 | 15 | 21 | 27 | 18 | 18 | 117 | 14 |
| 19 | DZ-01-1167 | 1.35 | 1.18 | 6 | 11 | 30 | 42 | 6 | 6 | 101 | 13 |
| 20 | Dabbi | 2.34 | 0.72 | 50 | 53 | 29 | 24 | 50 | 50 | 256 | 45 |
| Where: DSI: drought resistance index, DRI: drought resistance index, GM: geometric mean, MP: mean productivity index, YRP: yield reduction percent and YSI: yield stability index. | | | | | | | | | | | |
| **Table S16 continued** | | |  |  |  |  |  |  |  |  |  |
| SN | Genotype | WW(ton ha^-1^) | WD(ton ha^-1^) | DSI | DRI | GM | MP | YRP | YSI | Rank Sum | Rank |
| 21 | Rubicunda | 1.33 | 0.93 | 17 | 20 | 45 | 50 | 17 | 17 | 166 | 22 |
| 22 | DZ-01-787A | 1.76 | 0.97 | 26 | 25 | 25 | 31 | 26 | 26 | 159 | 20 |
| 23 | DZ-01-199 | 0.99 | 0.51 | 33 | 46 | 58 | 58 | 33 | 33 | 261 | 50 |
| 24 | DZ-01-146A | 1.92 | 1.61 | 8 | 8 | 9 | 11 | 8 | 8 | 52 | 7 |
| 25 | DZ-01-102 | 1.29 | 0.68 | 28 | 39 | 54 | 54 | 28 | 28 | 231 | 38 |
| 26 | RIL 121 | 2.03 | 1.25 | 23 | 17 | 15 | 17 | 23 | 23 | 118 | 15 |
| 27 | RIL 94 | 2.85 | 0.85 | 54 | 48 | 17 | 7 | 54 | 54 | 234 | 41 |
| 28 | RIL160 | 2.47 | 0.72 | 56 | 55 | 23 | 20 | 56 | 56 | 266 | 51 |
| 29 | RIL 60 | 1.39 | 0.87 | 22 | 24 | 46 | 50 | 22 | 22 | 186 | 28 |
| 30 | RIL 135 | 2.45 | 0.74 | 52 | 52 | 22 | 20 | 52 | 52 | 250 | 44 |
| 31 | Melko | 1.06 | 0.61 | 25 | 38 | 56 | 56 | 25 | 25 | 225 | 36 |
| 32 | Gemechis | 1.71 | 0.68 | 46 | 45 | 49 | 47 | 46 | 46 | 279 | 53 |
| 33 | Lakech | 2.01 | 1.80 | 4 | 3 | 5 | 5 | 4 | 4 | 25 | 3 |
| 34 | Genete | 1.92 | 1.54 | 9 | 9 | 11 | 15 | 9 | 9 | 62 | 8 |
| 35 | Gerado | 2.47 | 1.27 | 32 | 19 | 7 | 6 | 32 | 32 | 128 | 17 |
| 36 | Dukem | 1.42 | 1.12 | 11 | 14 | 31 | 42 | 11 | 11 | 120 | 16 |
| 37 | Mena | 2.03 | 1.50 | 13 | 10 | 10 | 11 | 13 | 13 | 70 | 10 |
| 38 | Gola | 1.73 | 0.76 | 43 | 40 | 42 | 45 | 43 | 43 | 256 | 45 |
| 39 | Amarach | 2.47 | 0.55 | 58 | 58 | 41 | 25 | 58 | 58 | 298 | 57 |
| 40 | Dima | 1.86 | 0.91 | 36 | 32 | 27 | 29 | 36 | 36 | 196 | 33 |
| 41 | Ziquala | 2.58 | 1.04 | 45 | 34 | 12 | 9 | 45 | 45 | 190 | 30 |
| Where: DSI: drought resistance index, DRI: drought resistance index, GM: geometric mean, MP: mean productivity index, YRP: yield reduction percent and YSI: yield stability index. | | | | | | | | | | | |
| **Table S16 continued** | | | |  |  |  |  |  |  |  |  |
| SN | Genotype | WW(ton ha^-1^) | WD(ton ha^-1^) | DSI | DRI | GM | MP | YRP | YSI | Rank Sum | Rank |
| 42 | Gibe | 2.70 | 0.82 | 51 | 47 | 18 | 11 | 51 | 51 | 229 | 37 |
| 43 | Koye | 2.37 | 2.30 | 1 | 1 | 3 | 4 | 1 | 1 | 11 | 1 |
| 44 | Ambo Toke | 2.39 | 0.72 | 53 | 54 | 24 | 23 | 53 | 53 | 260 | 48 |
| 45 | Mechare | 1.92 | 1.75 | 3 | 4 | 6 | 8 | 3 | 3 | 27 | 4 |
| 46 | Wellenkomi | 1.76 | 0.85 | 38 | 35 | 36 | 36 | 38 | 38 | 221 | 35 |
| 47 | Yilmana | 1.72 | 0.89 | 31 | 30 | 33 | 36 | 31 | 31 | 192 | 32 |
| 48 | Ajora | 2.09 | 0.55 | 57 | 57 | 50 | 32 | 57 | 57 | 310 | 59 |
| 49 | Tsedey | 0.91 | 0.53 | 24 | 42 | 59 | 59 | 24 | 24 | 232 | 39 |
| 50 | Bora | 2.89 | 0.59 | 60 | 59 | 26 | 14 | 60 | 60 | 279 | 53 |
| 51 | Boset | 2.56 | 2.26 | 5 | 2 | 2 | 3 | 5 | 5 | 22 | 2 |
| 52 | Boni | 3.19 | 2.07 | 19 | 7 | 1 | 1 | 19 | 19 | 66 | 9 |
| 53 | Simada | 1.71 | 0.63 | 47 | 50 | 52 | 48 | 47 | 47 | 291 | 56 |
| 54 | Key Tena | 1.71 | 0.89 | 30 | 29 | 34 | 38 | 30 | 30 | 191 | 31 |
| 55 | Zobel | 1.88 | 0.76 | 44 | 41 | 38 | 32 | 44 | 44 | 243 | 43 |
| 56 | Guduru | 1.86 | 0.91 | 36 | 32 | 27 | 29 | 36 | 36 | 196 | 33 |
| 57 | Takusa | 0.89 | 0.46 | 29 | 49 | 60 | 60 | 29 | 29 | 256 | 45 |
| 58 | Enatite | 1.23 | 0.97 | 10 | 16 | 48 | 52 | 10 | 10 | 146 | 18 |
| 59 | Rosea | 2.03 | 0.59 | 55 | 56 | 47 | 35 | 55 | 55 | 303 | 58 |
| 60 | Shewa Gemera | 2.11 | 1.04 | 35 | 26 | 19 | 22 | 35 | 35 | 172 | 23 |
| Where: DSI: drought resistance index, DRI: drought resistance index, GM: geometric mean, MP: mean productivity index, YRP: yield reduction percent and YSI: yield stability index. | | | | | | | | | | | |

**Table S17**. Grain yield under moisture well-watered (WW) and water-deficit (WD) conditions, individual and total rank, overall rank based on drought tolerance indices of 60 tef genotypes evaluated in Koka

| SN | | Genotype | WW(ton ha^-1^) | WD(ton ha^-1^) | DSI | DRI | GM | MP | YRP | YSI | Rank Sum | Rank |
| --- | --- | --- | --- | --- | --- | --- | --- | --- | --- | --- | --- | --- |
| 1 | | DZ-01-1817 | 2.55 | 1.01 | 40 | 25 | 5 | 4 | 40 | 40 | 154 | 25 |
| 2 | | DZ-01-1132 | 1.62 | 0.93 | 19 | 16 | 19 | 21 | 19 | 19 | 113 | 16 |
| 3 | | DZ-01-2054 | 1.32 | 0.72 | 23 | 27 | 36 | 43 | 23 | 23 | 175 | 29 |
| 4 | | DZ-01-1825 | 1.87 | 1.16 | 15 | 12 | 10 | 13 | 16 | 15 | 81 | 12 |
| 5 | | DZ-01-1573A | 1.11 | 0.51 | 29 | 38 | 51 | 53 | 29 | 29 | 229 | 38 |
| 6 | | DZ-01-147 | 1.62 | 0.99 | 17 | 15 | 15 | 16 | 17 | 17 | 97 | 15 |
| 7 | | DZ-01-446 | 1.53 | 0.82 | 24 | 22 | 26 | 29 | 24 | 24 | 149 | 23 |
| 8 | | DZ-01-179 | 1.59 | 0.70 | 31 | 32 | 31 | 31 | 31 | 31 | 187 | 32 |
| 9 | | DZ-01-1556 | 1.87 | 1.37 | 8 | 6 | 7 | 6 | 8 | 8 | 43 | 4 |
| 10 | | DZ-01-196 | 1.11 | 0.36 | 43 | 53 | 57 | 58 | 43 | 43 | 297 | 53 |
| 11 | | DZ-01-58 | 1.53 | 1.06 | 11 | 11 | 14 | 18 | 11 | 11 | 76 | 11 |
| 12 | | DZ-01-1868 | 1.54 | 1.01 | 13 | 14 | 16 | 19 | 13 | 13 | 88 | 14 |
| 13 | | Purpurea | 2.80 | 2.22 | 7 | 2 | 1 | 1 | 7 | 7 | 25 | 3 |
| 14 | | DZ-01-951 | 3.06 | 0.93 | 47 | 33 | 3 | 2 | 47 | 47 | 179 | 30 |
| 15 | | DZ-01-1539A | 1.36 | 1.10 | 4 | 8 | 20 | 24 | 4 | 4 | 64 | 8 |
| 16 | | DZ-01-179A | 1.49 | 1.04 | 10 | 13 | 17 | 22 | 10 | 10 | 82 | 13 |
| 17 | | DZ-01-1681A | 1.96 | 0.63 | 44 | 40 | 29 | 17 | 44 | 44 | 218 | 37 |
| 18 | | DZ-01-406 | 2.04 | 1.27 | 15 | 10 | 5 | 5 | 15 | 15 | 65 | 10 |
| 19 | | DZ-01-1167 | 1.02 | 0.38 | 41 | 47 | 58 | 59 | 41 | 41 | 287 | 50 |
| 20 | | Dabbi | 2.04 | 0.51 | 52 | 49 | 33 | 20 | 52 | 52 | 258 | 47 |
| Where: DSI: drought resistance index, DRI: drought resistance index, GM: geometric mean, MP: mean productivity index, YRP: yield reduction percent and YSI: yield stability index. | | | | | | | | | | | | |
| **Table S17 continued** | | | | |  |  |  |  |  |  |  |  |
| SN | | Genotype | WW(ton ha^-1^) | WD(ton ha^-1^) | DSI | DRI | GM | MP | YRP | YSI | Rank Sum | Rank |
| 21 | | Rubicunda | 1.79 | 0.46 | 50 | 51 | 39 | 32 | 50 | 50 | 272 | 49 |
| 22 | | DZ-01-787A | 1.41 | 0.80 | 21 | 21 | 30 | 33 | 21 | 21 | 147 | 21 |
| 23 | | DZ-01-199 | 1.45 | 0.68 | 28 | 31 | 35 | 39 | 28 | 28 | 189 | 33 |
| 24 | | DZ-01-146A | 1.85 | 1.35 | 9 | 7 | 8 | 8 | 9 | 9 | 50 | 6 |
| 25 | | DZ-01-102 | 1.70 | 0.74 | 33 | 30 | 28 | 26 | 32 | 33 | 182 | 31 |
| 26 | | RIL 121 | 1.28 | 0.78 | 18 | 19 | 34 | 41 | 18 | 18 | 148 | 22 |
| 27 | | RIL 94 | 1.19 | 0.51 | 35 | 39 | 48 | 51 | 35 | 35 | 243 | 42 |
| 28 | | RIL160 | 1.11 | 0.46 | 36 | 42 | 53 | 57 | 36 | 36 | 260 | 48 |
| 29 | | RIL 60 | 1.53 | 0.85 | 22 | 20 | 24 | 28 | 22 | 22 | 138 | 18 |
| 30 | | RIL 135 | 1.19 | 1.16 | 2 | 4 | 22 | 30 | 2 | 2 | 62 | 7 |
| 31 | | Melko | 1.62 | 0.51 | 45 | 44 | 41 | 37 | 45 | 45 | 257 | 44 |
| 32 | | Gemechis | 1.28 | 0.82 | 14 | 17 | 32 | 40 | 14 | 14 | 131 | 17 |
| 33 | | Lakech | 1.79 | 0.34 | 58 | 58 | 48 | 35 | 58 | 58 | 315 | 55 |
| 34 | | Genete | 1.73 | 1.50 | 3 | 3 | 4 | 7 | 3 | 3 | 23 | 2 |
| 35 | | Gerado | 1.28 | 0.32 | 52 | 55 | 55 | 54 | 52 | 53 | 321 | 57 |
| 36 | | Dukem | 1.11 | 0.74 | 12 | 18 | 43 | 47 | 12 | 12 | 144 | 19 |
| 37 | | Mena | 1.28 | 0.55 | 34 | 37 | 45 | 48 | 34 | 34 | 232 | 39 |
| 38 | | Gola | 1.26 | 0.72 | 20 | 24 | 37 | 44 | 20 | 20 | 165 | 28 |
| 39 | | Amarach | 1.70 | 0.27 | 60 | 60 | 54 | 45 | 60 | 60 | 339 | 59 |
| 40 | | Dima | 1.36 | 1.10 | 4 | 8 | 20 | 24 | 4 | 4 | 64 | 8 |
| 41 | | Ziquala | 1.70 | 0.42 | 52 | 54 | 44 | 36 | 52 | 53 | 291 | 51 |
| Where: DSI: drought resistance index, DRI: drought resistance index, GM: geometric mean, MP: mean productivity index, YRP: yield reduction percent and YSI: yield stability index. | | | | | | | | | | | | |
| **Table S17 continued** | | | |  |  |  |  |  |  |  |  |  |
| SN | | Genotype | WW(ton ha^-1^) | WD(ton ha^-1^) | DSI | DRI | GM | MP | YRP | YSI | Rank Sum | Rank |
| 42 | | Gibe | 2.21 | 0.57 | 51 | 46 | 26 | 15 | 51 | 51 | 240 | 41 |
| 43 | | Koye | 1.36 | 0.40 | 48 | 52 | 52 | 49 | 48 | 48 | 297 | 53 |
| 44 | | Ambo Toke | 2.55 | 0.59 | 56 | 48 | 18 | 9 | 56 | 56 | 243 | 42 |
| 45 | | Mechare | 2.04 | 0.89 | 32 | 28 | 12 | 14 | 32 | 32 | 150 | 24 |
| 46 | | Wellenkomi | 1.34 | 0.61 | 30 | 34 | 40 | 46 | 30 | 30 | 210 | 34 |
| 47 | | Yilmana | 1.46 | 0.59 | 39 | 36 | 38 | 42 | 39 | 39 | 233 | 40 |
| 48 | | Ajora | 1.19 | 0.49 | 38 | 41 | 50 | 52 | 38 | 38 | 257 | 44 |
| 49 | | Tsedey | 1.28 | 0.30 | 56 | 57 | 59 | 56 | 56 | 56 | 340 | 60 |
| 50 | | Bora | 1.70 | 1.35 | 6 | 5 | 9 | 12 | 6 | 6 | 44 | 5 |
| 51 | | Boset | 1.19 | 0.57 | 27 | 35 | 46 | 50 | 27 | 27 | 212 | 35 |
| 52 | | Boni | 1.79 | 1.96 | 1 | 1 | 2 | 3 | 1 | 1 | 9 | 1 |
| 53 | | Simada | 2.21 | 0.93 | 36 | 26 | 11 | 11 | 36 | 36 | 156 | 26 |
| 54 | | Key Tena | 1.62 | 0.78 | 26 | 29 | 25 | 27 | 26 | 26 | 159 | 27 |
| 55 | | Zobel | 1.62 | 0.51 | 45 | 44 | 41 | 37 | 45 | 45 | 257 | 44 |
| 56 | | Guduru | 1.87 | 0.34 | 59 | 59 | 47 | 34 | 59 | 59 | 317 | 56 |
| 57 | | Takusa | 2.47 | 0.68 | 49 | 43 | 13 | 10 | 49 | 49 | 213 | 36 |
| 58 | | Enatite | 1.28 | 0.32 | 52 | 55 | 55 | 54 | 52 | 53 | 321 | 57 |
| 59 | | Rosea | 0.94 | 0.34 | 42 | 50 | 60 | 60 | 42 | 42 | 296 | 52 |
| 60 | | Shewa Gemera | 1.62 | 0.85 | 25 | 23 | 23 | 23 | 25 | 25 | 144 | 19 |
|  | Where: DSI: drought resistance index, DRI: drought resistance index, GM: geometric mean, MP: mean productivity index, YRP: yield reduction percent and YSI: yield stability index. | | | | | | | | | | | |

**Table S18**. Ranking of the 60 tef Genotypes based on mean grain yield (GY), stability indices, and simultaneous Selection Indices.

| SN | Genotype | GY | | rGY | ASV | rASV | | | GSI | rGSI | WAASB | | rWAASB | | | | WAASBY | rWAASBY |
| --- | --- | --- | --- | --- | --- | --- | --- | --- | --- | --- | --- | --- | --- | --- | --- | --- | --- | --- |
| 1 | DZ-01-1817 | 1.52 | | 15 | 0.86 | 53 | | | 68 | 40 | 0.26 | | 50 | | | | 52.06 | 22 |
| 2 | DZ-01-1132 | 1.44 | | 19 | 0.32 | 22 | | | 41 | 8 | 0.12 | | 15 | | | | 58.35 | 11 |
| 3 | DZ-01-2054A | 1.15 | | 43 | 0.05 | 4 | | | 47 | 18 | 0.04 | | 5 | | | | 50.66 | 29 |
| 4 | DZ-01-1825 | 1.57 | | 12 | 0.24 | 13 | | | 25 | 4 | 0.12 | | 17 | | | | 64.12 | 5 |
| 5 | DZ-01-1573A | 1.29 | | 32 | 0.65 | 48 | | | 80 | 49 | 0.22 | | 42 | | | | 44.99 | 42 |
| 6 | DZ-01-147 | 1.51 | | 16 | 0.29 | 16 | | | 32 | 5 | 0.13 | | 22 | | | | 60.42 | 7 |
| 7 | DZ-01-446A | 1.80 | | 2 | 1.30 | 59 | | | 61 | 30 | 0.47 | | 59 | | | | 51.19 | 28 |
| 8 | DZ-01-179 | 1.18 | | 40 | 0.30 | 21 | | | 61 | 31 | 0.12 | | 19 | | | | 46.61 | 40 |
| 9 | DZ-01-1556 | 1.46 | | 18 | 0.44 | 32 | | | 50 | 23 | 0.18 | | 35 | | | | 54.67 | 17 |
| 10 | Magna | 1.07 | | 53 | 0.69 | 49 | | | 102 | 57 | 0.27 | | 51 | | | | 32.84 | 56 |
| 11 | DZ-01-58 | 1.14 | | 44 | 0.49 | 34 | | | 78 | 46 | 0.14 | | 25 | | | | 44.26 | 43 |
| 12 | DZ-01-1868A | 1.30 | | 31 | 0.17 | 12 | | | 43 | 10 | 0.08 | | 11 | | | | 54.60 | 18 |
| 13 | Purpurea | 1.74 | | 3 | 1.70 | 60 | | | 63 | 32 | 0.55 | | 60 | | | | 42.83 | 45 |
| 14 | DZ-01-951 | 1.64 | | 8 | 1.05 | 56 | | | 64 | 34 | 0.38 | | 55 | | | | 49.68 | 31 |
| 15 | DZ-01-1539A | 1.31 | | 29 | 0.29 | 18 | | | 47 | 16 | 0.13 | | 24 | | | | 51.83 | 24 |
| 16 | DZ-01-179A | 1.21 | | 37 | 0.38 | 27 | | | 64 | 37 | 0.12 | | 18 | | | | 48.03 | 36 |
| 17 | DZ-01-1681A | 1.05 | | 54 | 0.80 | 51 | | | 105 | 60 | 0.25 | | 45 | | | | 33.20 | 55 |
| 18 | DZ-01-406 | 1.53 | | 14 | 0.54 | 39 | | | 53 | 27 | 0.19 | | 38 | | | | 57.13 | 13 |
| 19 | DZ-01-1167 | 0.98 | | 55 | 0.37 | 25 | | | 80 | 50 | 0.15 | | 28 | | | | 36.73 | 52 |
| 20 | Dabbi | 1.40 | | 21.5 | 0.37 | 26 | | | 47.5 | 19 | 0.14 | | 26 | | | | 55.50 | 15 |
| Where: GY: mean grain yield across four moisture environments, rGY: rank of genotypes based on GY, ASV: AMMI stability value, rASV: rank of genotypes based on ASV index, GSI: genotype selection index, rGSI: rank of genotype based on GSI, WAASB: weighted average of absolute scores from the BLUP-based stability analysis, rWAASB: rank of genotypes based on WAASB index, WAASBY: weighted average of absolute scores based on yield, rWAASBY: rank based on WAASBY. | | | | | | | | | | | | | | | | | | |
| **Table S18 Continued** | | |  | | |  |  |  | | | |  | |  |  |  | | |
| SN | Genotype | GY | | rGY | ASV | rASV | | | GSI | rGSI | WAASB | | rWAASB | | | | WAASBY | rWAASBY |
| 21 | Rubicunda | 1.13 | | 46 | 0.39 | 28 | | | 74 | 44 | 0.15 | | 29 | | | | 42.78 | 46 |
| 22 | DZ-01-787A | 1.24 | | 36 | 0.07 | 6 | | | 42 | 9 | 0.04 | | 3 | | | | 54.53 | 19 |
| 23 | DZ-01-199 | 0.91 | | 59 | 0.59 | 45 | | | 104 | 58 | 0.26 | | 47 | | | | 26.24 | 59 |
| 24 | DZ-01-146A | 1.68 | | 4 | 0.29 | 19 | | | 23 | 3 | 0.13 | | 23 | | | | 67.95 | 4 |
| 25 | DZ-01-102 | 1.10 | | 50 | 0.52 | 37 | | | 87 | 52 | 0.17 | | 31 | | | | 40.40 | 50 |
| 26 | RIL 121 | 1.33 | | 28 | 0.37 | 24 | | | 52 | 25 | 0.12 | | 20 | | | | 53.17 | 20 |
| 27 | RIL 94 | 1.35 | | 25 | 1.00 | 54 | | | 79 | 47 | 0.33 | | 53 | | | | 40.73 | 48 |
| 28 | RIL 160 | 1.19 | | 39 | 0.76 | 50 | | | 89 | 53 | 0.25 | | 46 | | | | 38.66 | 51 |
| 29 | RIL 60 | 1.16 | | 42 | 0.35 | 23 | | | 65 | 39 | 0.13 | | 21 | | | | 45.49 | 41 |
| 30 | RIL 135 | 1.39 | | 23 | 0.47 | 33 | | | 56 | 29 | 0.18 | | 33 | | | | 51.75 | 25 |
| 31 | Melko | 0.95 | | 57.5 | 0.56 | 41 | | | 98.5 | 56 | 0.23 | | 44 | | | | 29.53 | 57 |
| 32 | Gemechis | 1.12 | | 48 | 0.02 | 1 | | | 49 | 22 | 0.05 | | 8 | | | | 49.15 | 33 |
| 33 | Lakech | 1.48 | | 17 | 0.40 | 29 | | | 46 | 14 | 0.18 | | 34 | | | | 55.83 | 14 |
| 34 | Genete | 1.67 | | 5 | 0.29 | 17 | | | 22 | 2 | 0.12 | | 16 | | | | 68.41 | 3 |
| 35 | Gerado | 1.33 | | 27 | 0.81 | 52 | | | 79 | 48 | 0.23 | | 43 | | | | 46.70 | 39 |
| 36 | Dukem | 1.10 | | 51 | 0.30 | 20 | | | 71 | 42 | 0.11 | | 14 | | | | 43.75 | 44 |
| 37 | Mena | 1.34 | | 26 | 0.54 | 38 | | | 64 | 36 | 0.19 | | 37 | | | | 49.09 | 34 |
| 38 | Gola | 1.12 | | 49 | 0.07 | 5 | | | 54 | 28 | 0.04 | | 6 | | | | 49.25 | 32 |
| 39 | KeyTena | 1.25 | | 33.5 | 0.14 | 10 | | | 43.5 | 13 | 0.26 | | 48 | | | | 40.81 | 47 |
| 40 | Dima | 1.31 | | 30 | 0.04 | 3 | | | 33 | 7 | 0.02 | | 1 | | | | 59.06 | 9 |
| Where: GY: mean grain yield across four moisture environments, rGY: rank of genotypes based on GY, ASV: AMMI stability value, rASV: rank of genotypes based on ASV index, GSI: genotype selection index, rGSI: rank of genotype based on GSI, WAASB: weighted average of absolute scores from the BLUP-based stability analysis, rWAASB: rank of genotypes based on WAASB index, WAASBY: weighted average of absolute scores based on yield, rWAASBY: rank based on WAASBY. | | | | | | | | | | | | | | | | | | |
| **Table S18 Continued** | |  | |  |  |  | | |  |  |  | |  | | | |  |  |
| SN | Genotype | GY | | rGY | ASV | rASV | | | GSI | rGSI | WAASB | | rWAASB | | | | WAASBY | rWAASBY |
| 41 | Ziquala | 1.44 | | 20 | 0.59 | 44 | | | 64 | 35 | 0.20 | | 39 | | | | 52.92 | 21 |
| 42 | Gibe | 1.58 | | 11 | 0.51 | 36 | | | 47 | 15 | 0.20 | | 40 | | | | 58.86 | 10 |
| 43 | Koye | 1.61 | | 10 | 1.00 | 55 | | | 65 | 38 | 0.39 | | 56 | | | | 48.01 | 37 |
| 44 | Ambo Toke | 1.56 | | 13 | 0.51 | 35 | | | 48 | 21 | 0.14 | | 27 | | | | 61.82 | 6 |
| 45 | Mechare | 1.65 | | 6 | 0.26 | 15 | | | 21 | 1 | 0.10 | | 13 | | | | 68.60 | 2 |
| 46 | Wellenkomi | 1.14 | | 45 | 0.10 | 7 | | | 52 | 26 | 0.04 | | 7 | | | | 50.10 | 30 |
| 47 | Yilmana | 1.17 | | 41 | 0.03 | 2 | | | 43 | 12 | 0.04 | | 2 | | | | 51.50 | 27 |
| 48 | Ajora | 1.08 | | 52 | 0.42 | 30 | | | 82 | 51 | 0.15 | | 30 | | | | 40.60 | 49 |
| 49 | Tsedey | 0.75 | | 60 | 0.44 | 31 | | | 91 | 54 | 0.29 | | 52 | | | | 17.17 | 60 |
| 50 | Bora | 1.64 | | 9 | 0.58 | 42 | | | 51 | 24 | 0.26 | | 49 | | | | 57.48 | 12 |
| 51 | Boset | 1.64 | | 7 | 1.14 | 57 | | | 64 | 33 | 0.42 | | 58 | | | | 47.57 | 38 |
| 52 | Boni | 2.25 | | 1 | 0.65 | 47 | | | 48 | 20 | 0.40 | | 57 | | | | 75.04 | 1 |
| 53 | Simada | 1.37 | | 24 | 0.63 | 46 | | | 70 | 41 | 0.21 | | 41 | | | | 48.99 | 35 |
| 54 | Amarach | 1.25 | | 33.5 | 0.59 | 43 | | | 76.5 | 45 | 0.04 | | 4 | | | | 54.96 | 16 |
| 55 | Zobel | 1.19 | | 38 | 0.12 | 9 | | | 47 | 17 | 0.06 | | 9 | | | | 51.54 | 26 |
| 56 | Guduru | 1.24 | | 35 | 0.12 | 8 | | | 43 | 11 | 0.08 | | 12 | | | | 52.04 | 23 |
| 57 | Takusa | 1.12 | | 47 | 1.26 | 58 | | | 105 | 59 | 0.38 | | 54 | | | | 27.69 | 58 |
| 58 | Enatite | 0.95 | | 57.5 | 0.25 | 14 | | | 71.5 | 43 | 0.18 | | 32 | | | | 33.25 | 54 |
| 59 | Rosea | 0.97 | | 56 | 0.55 | 40 | | | 96 | 55 | 0.19 | | 36 | | | | 33.64 | 53 |
| 60 | Shewa Gemera | 1.40 | | 21.5 | 0.15 | 11 | | | 32.5 | 6 | 0.07 | | 10 | | | | 59.88 | 8 |

Where: GY: mean grain yield across four moisture environments, rGY: rank of genotypes based on GY, ASV: AMMI stability value, rASV: rank of genotypes based on ASV index, GSI: genotype selection index, rGSI: rank of genotype based on GSI, WAASB: weighted average of absolute scores from the BLUP-based stability analysis, rWAASB: rank of genotypes based on WAASB index, WAASBY: weighted average of absolute scores based on yield, rWAASBY: rank based on WAASBY.

**Table S19**. Selection differential (SD) for mean Performance and WAASBY index Across eight traits in 60 tef genotypes evaluated under four moisture environments.

|  |  |  |  | Mean Performance |  |  | WAASBY |  |
| --- | --- | --- | --- | --- | --- | --- | --- | --- |
| Trait | Factor | Communality | Overall (Xo) | Selected Genotypes (Xs) | SD(%) | Overall (Xo) | Selected Genotypes (Xs) | SD(%) |
| PH | FA1 | 0.71 | 76.9 | 80.8 | 5 | 56.9 | 65.7 | 15.4 |
| PL | FA1 | 0.93 | 29.5 | 32 | 8.3 | 53.7 | 63.5 | 18.3 |
| PBP | FA1 | 0.93 | 20.5 | 21.3 | 3.8 | 50.2 | 58.2 | 15.9 |
| SP | FA1 | 0.77 | 258 | 267 | 3.4 | 52.5 | 58.9 | 12.1 |
| TT | FA2 | 0.75 | 9.8 | 10.4 | 5 | 51.6 | 59 | 14.2 |
| ET | FA2 | 0.72 | 8.3 | 9.1 | 9.1 | 49.5 | 61.2 | 23.7 |
| DM | FA3 | 0.81 | 108 | 107 | -0.6 | 54 | 45.1 | -16.5 |
| GY | FA3 | 0.74 | 1.32 | 1.6 | 20.9 | 48.9 | 62.8 | 28.5 |

Where: FA: factor analysis, Xo: population mean, Xs: means of selected genotypes, WAASBY: weighted average of absolute scores from the BLUP-based stability analysis, PH: plant height, PL: panicle length, PBP: number of primary branches per main panicle, SP: number of spikelets per main panicle, TT: number of total tillers, ET: number of effective tillers, DM: days to maturity, GY: grain yield.

**Table S20** Rank of tef genotypes based on different stability parameters and mean grain yield (GY) across four environments (Hawassa WW and WD and Koka WW and WD), total rank and over all rank

| SN | Genotype | GY(ton ha^-1^) | CV (%) | bi | S2di | R2 | σ2 | Wi | Pi | Stability Rank Sum | Overall Stability Rank | Rank Mean GY | Rank Sum (GY and Stability) | Rank (GY and Stability) |
| --- | --- | --- | --- | --- | --- | --- | --- | --- | --- | --- | --- | --- | --- | --- |
| 1 | DZ-01-1817 | 1.52 | 33 | 36 | 53 | 53 | 51 | 51 | 15 | 292 | 48 | 15 | 63 | 33 |
| 2 | DZ-01-1132 | 1.44 | 5 | 7 | 26 | 42 | 26 | 26 | 20 | 152 | 19 | 19 | 38 | 11 |
| 3 | DZ-01-2054 | 1.15 | 20 | 30 | 10 | 10 | 4 | 4 | 42 | 120 | 10 | 43 | 53 | 21 |
| 4 | DZ-01-1825 | 1.57 | 4 | 13 | 8 | 11 | 11 | 11 | 7 | 65 | 1 | 12 | 13 | 3 |
| 5 | DZ-01-1573A | 1.29 | 32 | 22 | 47 | 55 | 45 | 45 | 36 | 282 | 45 | 32 | 77 | 45 |
| 6 | DZ-01-147 | 1.51 | 23 | 44 | 24 | 20 | 12 | 12 | 9 | 144 | 17 | 16 | 33 | 6 |
| 7 | DZ-01-446 | 1.80 | 53 | 60 | 55 | 35 | 59 | 59 | 2 | 323 | 57 | 2 | 59 | 30 |
| 8 | DZ-01-179 | 1.18 | 14 | 16 | 20 | 25 | 13 | 13 | 41 | 142 | 16 | 40 | 56 | 26 |
| 9 | DZ-01-1556 | 1.46 | 19 | 27 | 43 | 48 | 37 | 37 | 14 | 225 | 31 | 18 | 49 | 17 |
| 10 | DZ-01-196 | 1.07 | 60 | 53 | 41 | 23 | 41 | 41 | 51 | 310 | 53 | 53 | 106 | 58 |
| 11 | DZ-01-58 | 1.14 | 15 | 8 | 32 | 50 | 33 | 33 | 47 | 218 | 28 | 44 | 72 | 42 |
| 12 | DZ-01-1868 | 1.30 | 10 | 18 | 14 | 18 | 9 | 9 | 30 | 108 | 6 | 31 | 37 | 10 |
| 13 | Purpurea | 1.74 | 38 | 1 | 60 | 60 | 60 | 60 | 22 | 301 | 51 | 3 | 54 | 23 |
| 14 | DZ-01-951 | 1.64 | 47 | 49 | 56 | 52 | 55 | 55 | 12 | 326 | 58 | 8 | 66 | 37 |
| 15 | DZ-01-1539A | 1.31 | 2 | 3 | 4 | 14 | 28 | 28 | 31 | 110 | 7 | 29 | 36 | 9 |
| 16 | DZ-01-179A | 1.21 | 6 | 6 | 18 | 29 | 21 | 21 | 38 | 139 | 14 | 37 | 51 | 19 |
| 17 | DZ-01-1681A | 1.05 | 46 | 24 | 48 | 54 | 43 | 43 | 53 | 311 | 54 | 54 | 108 | 60 |
| 18 | DZ-01-406 | 1.52 | 8 | 11 | 31 | 45 | 29 | 29 | 11 | 164 | 21 | 14 | 35 | 8 |
| 19 | DZ-01-1167 | 0.98 | 25 | 10 | 35 | 49 | 34 | 34 | 56 | 243 | 36 | 55 | 91 | 53 |
| 20 | Dabbi | 1.40 | 49 | 56 | 13 | 4 | 38 | 38 | 21 | 219 | 30 | 21 | 51 | 19 |
| Where: GY: mean grain yield across four environments, CV: coefficient of variation bi: regression coefficient, S2di: deviation from regression, R2: coefficient of determination, σ2: shukla’s stability variance, Wi: Wricke’s ecovalence, and Pi:superiority measures. | | | | | | | | | | | | | | |
| **Table S20 continued** | | | |  |  |  |  |  |  |  |  |  |  |  |
| SN | Genotype | GY(ton ha^-1^) | CV (%) | bi | S2di | R2 | σ | Wi | Pi | Stability Rank Sum | Overall Stability Rank | Rank Mean GY | Rank Sum (GY and Stability) | Rank (GY and Stability) |
| 21 | Rubicunda | 1.13 | 34 | 32 | 36 | 37 | 24 | 24 | 48 | 235 | 33 | 46 | 79 | 48 |
| 22 | DZ-01-787A | 1.24 | 16 | 24 | 5 | 6 | 6 | 6 | 33 | 96 | 4 | 36 | 40 | 13 |
| 23 | DZ-01-199 | 0.91 | 29 | 9 | 34 | 51 | 35 | 35 | 59 | 252 | 39 | 59 | 98 | 56 |
| 24 | DZ-01-146A | 1.68 | 3 | 5 | 6 | 16 | 18 | 18 | 3 | 69 | 2 | 4 | 6 | 1 |
| 25 | DZ-01-102 | 1.10 | 26 | 21 | 33 | 40 | 22 | 22 | 50 | 214 | 27 | 50 | 77 | 45 |
| 26 | RIL 121 | 1.33 | 18 | 28 | 30 | 31 | 16 | 16 | 25 | 164 | 21 | 27 | 48 | 16 |
| 27 | RIL 94 | 1.35 | 57 | 55 | 50 | 30 | 54 | 54 | 28 | 328 | 59 | 25 | 84 | 50 |
| 28 | RIL160 | 1.19 | 55 | 52 | 44 | 27 | 44 | 44 | 39 | 305 | 52 | 39 | 91 | 53 |
| 29 | RIL 60 | 1.16 | 11 | 12 | 17 | 24 | 14 | 14 | 44 | 136 | 13 | 42 | 55 | 24 |
| 30 | RIL 135 | 1.39 | 39 | 40 | 49 | 46 | 42 | 42 | 23 | 281 | 43 | 23 | 66 | 37 |
| 31 | Melko | 0.95 | 37 | 19 | 40 | 44 | 31 | 31 | 58 | 260 | 40 | 57 | 97 | 55 |
| 32 | Gemechis | 1.12 | 22 | 26 | 21 | 22 | 10 | 10 | 45 | 156 | 20 | 48 | 68 | 41 |
| 33 | Lakech | 1.48 | 35 | 42 | 51 | 47 | 47 | 47 | 19 | 288 | 47 | 17 | 64 | 34 |
| 34 | Genete | 1.67 | 1 | 2 | 3 | 13 | 30 | 30 | 4 | 83 | 3 | 5 | 8 | 2 |
| 35 | Gerado | 1.33 | 51 | 50 | 46 | 32 | 46 | 46 | 29 | 300 | 49 | 28 | 77 | 45 |
| 36 | Dukem | 1.09 | 7 | 4 | 19 | 34 | 25 | 25 | 52 | 166 | 23 | 51 | 74 | 43 |
| 37 | Mena | 1.34 | 30 | 34 | 42 | 43 | 36 | 36 | 26 | 247 | 38 | 26 | 64 | 34 |
| 38 | Gola | 1.12 | 24 | 31 | 15 | 15 | 7 | 7 | 46 | 145 | 18 | 49 | 67 | 40 |
| 39 | Amarach | 1.25 | 59 | 58 | 16 | 5 | 48 | 48 | 35 | 269 | 42 | 33 | 75 | 44 |
| 40 | Dima | 1.31 | 12 | 15 | 22 | 28 | 15 | 15 | 27 | 134 | 12 | 30 | 42 | 14 |
| 41 | Ziquala | 1.43 | 48 | 54 | 25 | 12 | 40 | 40 | 17 | 236 | 35 | 20 | 55 | 24 |
| Where: GY: mean grain yield across four environments, CV: coefficient of variation, bi: regression coefficient, S2di: deviation from regression, R2: coefficient of determination, σ2: shukla’s stability variance, Wi: Wricke’s ecovalence, and Pi:superiority measures. | | | | | | | | | | | | | | |
| **Table S20 continued** | | | | |  |  |  |  |  |  |  |  |  |  |
| SN | Genotype | GY(ton ha^-1^) | CV (%) | bi | S2di | R2 | σ | Wi | Pi | Stability Rank Sum | Overall Stability Rank | Rank Mean GY | Rank Sum (GY and Stability) | Rank (GY and Stability) |
| 42 | Gibe | 1.58 | 50 | 59 | 11 | 3 | 50 | 50 | 8 | 231 | 32 | 11 | 43 | 15 |
| 43 | Koye | 1.61 | 43 | 37 | 57 | 57 | 56 | 56 | 16 | 322 | 56 | 10 | 66 | 37 |
| 44 | Ambo Toke | 1.56 | 52 | 57 | 39 | 19 | 52 | 52 | 10 | 281 | 43 | 13 | 56 | 26 |
| 45 | Mechare | 1.65 | 13 | 23 | 38 | 41 | 27 | 27 | 5 | 174 | 24 | 6 | 30 | 5 |
| 46 | Wellenkomi | 1.14 | 28 | 38 | 7 | 7 | 2 | 2 | 43 | 127 | 11 | 45 | 56 | 26 |
| 47 | Yilmana | 1.16 | 27 | 39 | 1 | 2 | 1 | 1 | 40 | 111 | 9 | 41 | 50 | 18 |
| 48 | Ajora | 1.08 | 54 | 47 | 29 | 21 | 23 | 23 | 49 | 246 | 37 | 52 | 89 | 52 |
| 49 | Tsedey | 0.75 | 42 | 14 | 28 | 36 | 19 | 19 | 60 | 218 | 28 | 60 | 88 | 51 |
| 50 | Bora | 1.63 | 44 | 51 | 54 | 39 | 53 | 53 | 6 | 300 | 49 | 9 | 58 | 29 |
| 51 | Boset | 1.64 | 41 | 35 | 58 | 58 | 57 | 57 | 13 | 319 | 55 | 7 | 62 | 32 |
| 52 | Boni | 2.25 | 9 | 19 | 52 | 56 | 49 | 49 | 1 | 235 | 33 | 1 | 34 | 7 |
| 53 | Simada | 1.37 | 36 | 43 | 45 | 38 | 39 | 39 | 24 | 264 | 41 | 24 | 65 | 36 |
| 54 | Key Tena | 1.25 | 17 | 33 | 9 | 9 | 3 | 3 | 32 | 106 | 5 | 34 | 39 | 12 |
| 55 | Zobel | 1.19 | 40 | 45 | 2 | 1 | 8 | 8 | 37 | 141 | 15 | 38 | 53 | 21 |
| 56 | Guduru | 1.24 | 45 | 48 | 23 | 17 | 20 | 20 | 34 | 207 | 26 | 35 | 61 | 31 |
| 57 | Takusa | 1.12 | 58 | 29 | 59 | 59 | 58 | 58 | 54 | 375 | 60 | 47 | 107 | 59 |
| 58 | Enatite | 0.95 | 31 | 17 | 27 | 33 | 17 | 17 | 57 | 199 | 25 | 58 | 83 | 49 |
| 59 | Rosea | 0.97 | 56 | 46 | 37 | 26 | 32 | 32 | 55 | 284 | 46 | 56 | 102 | 57 |
| 60 | Shewa Gemera | 1.40 | 21 | 41 | 12 | 8 | 5 | 5 | 18 | 110 | 7 | 22 | 29 | 4 |

Where: GY: mean grain yield across four environments, CV: coefficient of variation, bi: regression coefficient, S2di: deviation from regression, R2: coefficient of determination, σ2: shukla’s stability variance, Wi: Wricke’s ecovalence, and Pi:superiority measures.

**Table S21**. Comparisons of genotype groups based on their grain yield (GY) in water-deficit (WD) conditions and drought tolerance.

| Group/Type | n | GY Hawassa WD | YSI Hawassa | GY Hawassa WD | YSI Hawassa |
| --- | --- | --- | --- | --- | --- |
| “Cultivar” (germplasm accessions) | 25 | 0.98 | 0.6 | 0.91 | 0.53 |
| Improved/released varieties | 5 | 1.03 | 0.53 | 0.67 | 0.46 |
| Improved lines (RILs) | 30 | 0.88 | 0.42 | 0.75 | 0.59 |

Where: n= number of genotypes

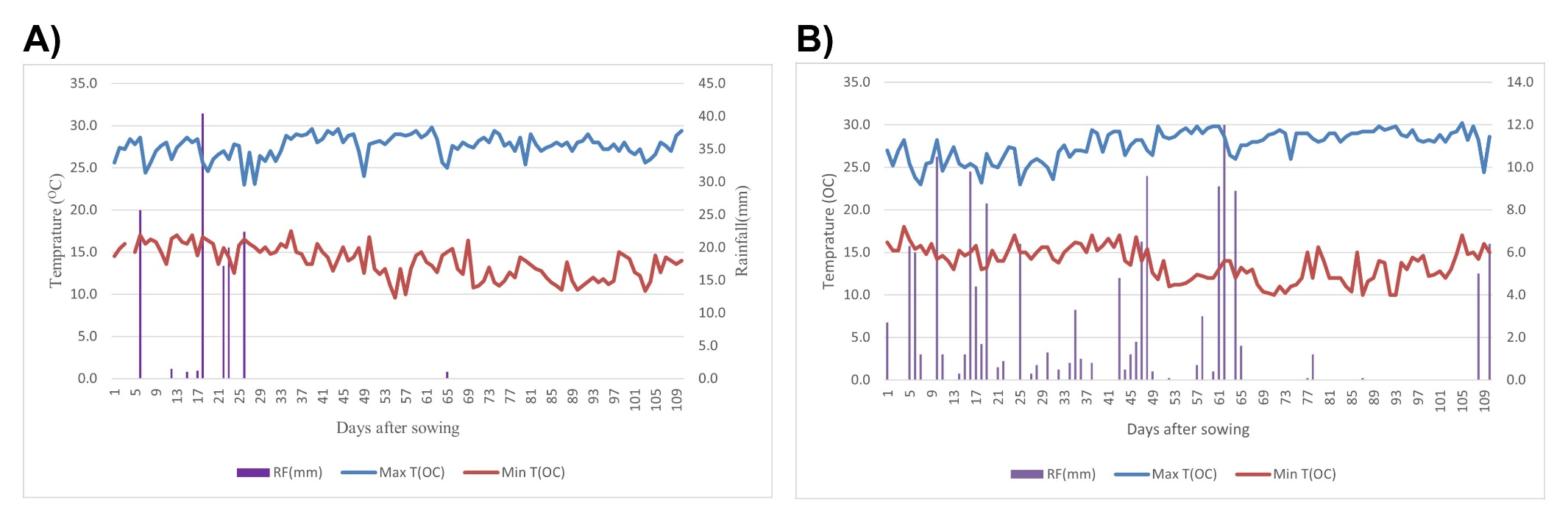

**Figure S1**. The climatic condition during September to December 2022 (Source: Ethiopian National Metrology Agency) (**A**) Zeway; (**B**) Hawassa.

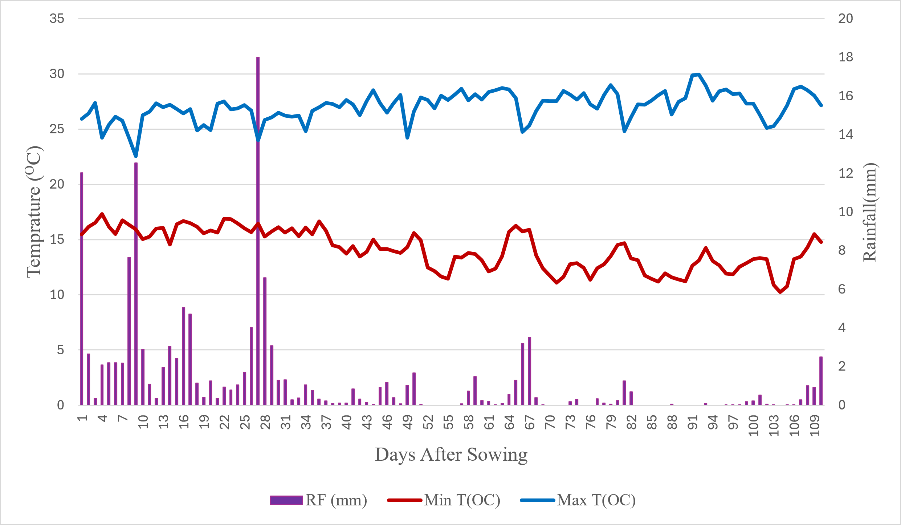

**Figure S2**. The climatic condition during September to December 2022 at Koka (Source: NASA POWER).

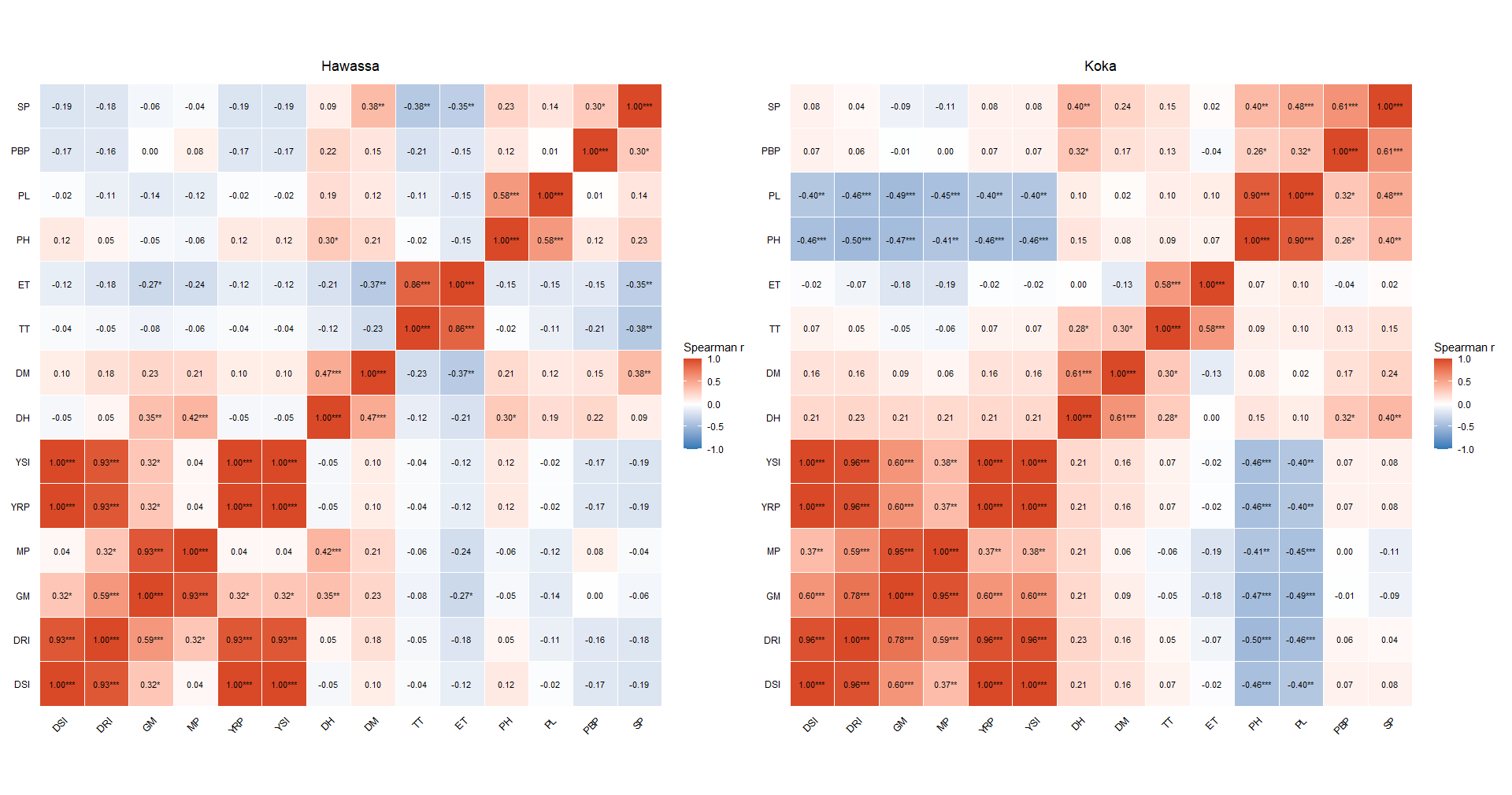

**Figure S3**. Spearman correlations among phenological and agronomics traits with drought tolerance indices at WD conditions (genotype means, n = 60).

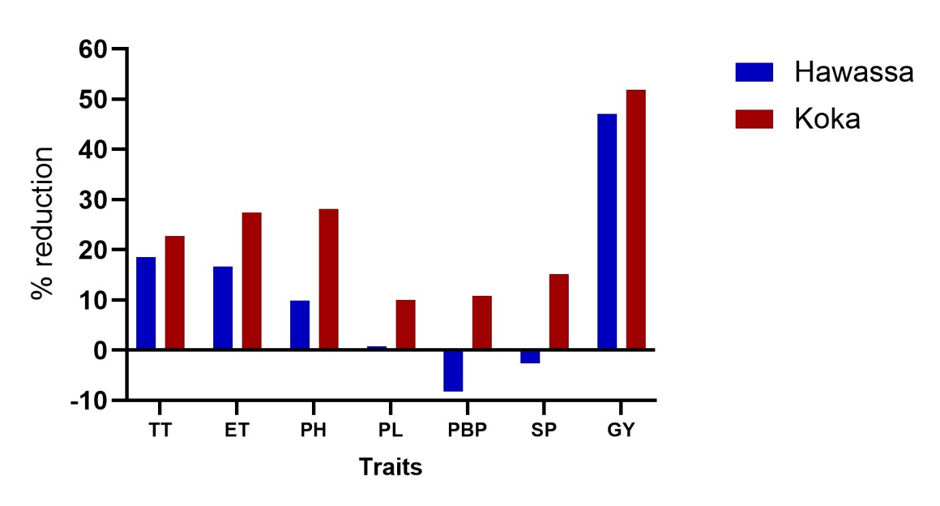

**Figure S4** Average percent reduction of agronomic traits for 60 tef genotypes under WD compared to WW conditions.

Where: TT: number of total tillers, ET: number of effective tillers, PH: plant height, PL: panicle length, PBP: number of primary branches per main panicle, SP: number of spikelets per main panicle, and GY: grain yield. Note: Negative values indicate the % increase under WD compared to WW.

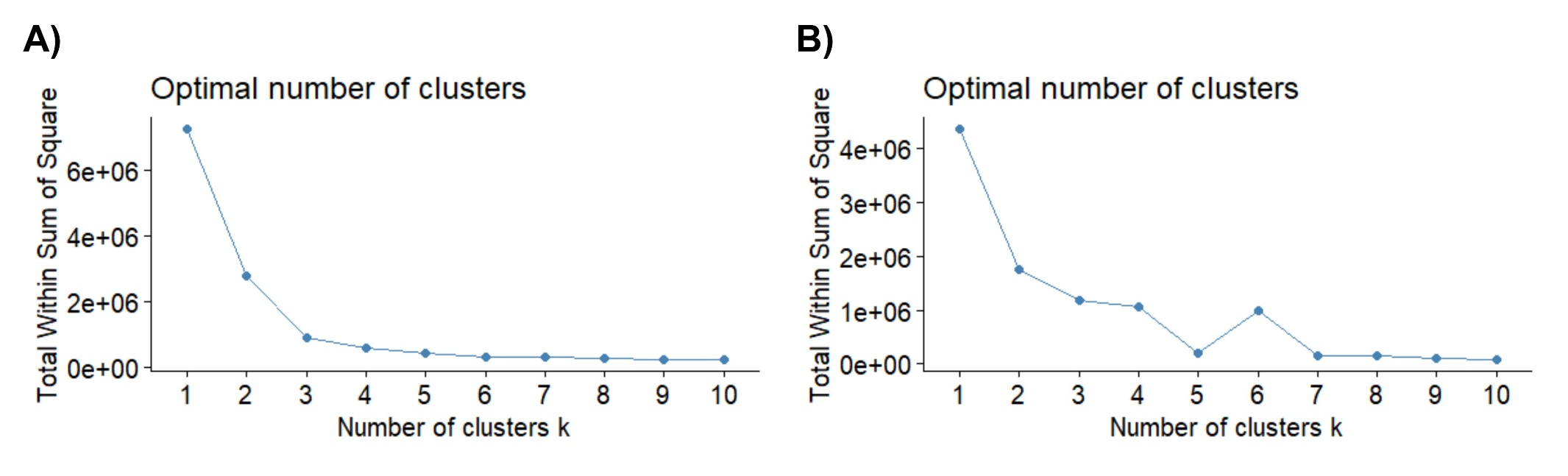

**Figure S5**. Determination of the number of cluster (**A**) Hawassa (**B**) Koka
